# Nowcasting, Hindcasting, and Forecasting Urban Vector Mosquitoes for Public Health Decision-Making

**DOI:** 10.64898/2026.12.19.775505

**Authors:** John R.B. Palmer, Roger Eritja, Isis Sanpera-Calbet, Tomás Montalvo, João Encarnação, Antonios Michaelakis, Israel Molina, Frederic Bartumeus

## Abstract

We show how novel technologies and citizen science can be combined with conventional mosquito surveillance to estimate the spatio-temporal distribution of urban vector mosquitoes in near-real time, at resolutions sufficiently fine-grained to facilitate decision-making at the scales necessary for effective vector control operations. Our system combines Internet-connected, AI-driven smart traps with citizen science and conventional adult mosquito traps. By integrating the data streams generated by these three tools into a series of connected Bayesian multilevel models, the system nowcasts, hindcasts, and forecasts vector mosquito risk at the spatial and temporal resolutions needed by urban public health agencies, using a standardized entomological measure that can be meaningfully compared within and across cities. Its nowcasts and hindcasts are ready for operational use; its seasonal forecasts will be deployed once further training data have improved their skill.

## Introduction

Preventing and managing vector-borne diseases requires insights into vector population dynamics and the largely hidden interactions between vector and human populations through which pathogens are transmitted. Yet, we know little about the fine-grained spatio-temporal distribution of vectors or of human-vector interactions. In place of this information, we often rely on estimates based on conventional surveillance methods (*1–3*). In the case of vector mosquitoes, these methods include various types of traps designed to capture adult mosquitoes or their eggs (*2, 4–6*). These conventional methods, however, are labor intensive and difficult to implement over large areas or on private property. Although adult traps are ideally deployed for 24-hour periods, they are often left in the field for up to 7 days; ovitraps may remain deployed for as long as 14 days in each sampling cycle. In both cases the captured specimens (adults or eggs) must be identified and counted in the laboratory, and eggs must often first be reared to larvae for proper identification (*7*). Moreover, these methods can be especially challenging in urban areas, where it is often difficult to find suitable and secure locations for traps, and where population density, human mobility, and heterogeneous landscapes make it important to produce timely and fine-grained estimates of vector populations (*8*).

We explore how insights into vector mosquito populations and their interactions with humans can be improved in urban areas by combining conventional surveillance tools with novel technologies and methods (*9–12*) to make inferences at the scales necessary for effective vector control operations. Specifically, we add citizen science and Internet-of-Things (IoT) smart-traps to the conventional adult mosquito trap surveillance methods employed in Barcelona, a large Mediterranean city of ∼1.7 million people with an established population of the vector *Aedes albopictus* (commonly known as the Asian tiger mosquito), first detected in the area in 2004 (*13*). We use these novel data streams to make daily estimates of the expected number of adult *Ae. albopictus* females that would be captured in a conventional adult mosquito trap placed at any location in the city for 24 hours, as estimated from the combination of citizen science data, smart-trap data, and adult trap data. We map our estimates at 20 m and 5 m resolution, providing a detailed picture of mosquito activity.

The citizen science data comes from the Mosquito Alert system (*11, 12, 14, 15*), which enables members of the public to easily report adult mosquitoes and related observations, adjusts estimates based on sampling effort, and relies on volunteer expert entomologists to validate submitted observations. The smart trap data comes from AI-enhanced adult mosquito traps that use machine learning to automatically classify mosquitoes by genus and sex as they pass an optico-acoustic sensor, and transmit this information in near real time to public health managers and researchers (*16–18*). Adult trap data comes from BG-Sentinel traps (Biogents AG, Regensburg, Germany), baited with BG-lure (BG-traps) (*8*). The smart-trap and BG-trap locations were outdoor sites in which traps could be connected to electricity and protected from vandalism, including civic centers, fire stations, and other municipal property.

By integrating these multi-sourced vector data with weather station records, land-cover information, sociodemographic indicators and administrative population registers, and analyzing them within a Bayesian multilevel framework (see Materials and Methods), we provide a robust and transferable approach for understanding urban mosquito dynamics. This framework can be readily adapted to other urban settings and applied by public health authorities to more effectively plan, target, and implement mosquito control interventions.

## Results

### Novel and conventional vector surveillance tools capture similar but unique information

As an initial matter, there are clear correlations between the three sources of vector information. Fig. 1 shows daily rolling averages over weeklong windows of the total number of *Ae. albopictus* detected in Barcelona from January 2018 through late November 2026 (the latest data available at the time of writing) by each source adjusted for sampling effort (see Materials and Methods). We find correlations among the raw data produced by the three different data sources: Mosquito Alert, smart traps, and conventional adult traps (Fig. 2).

**Figure 1:**
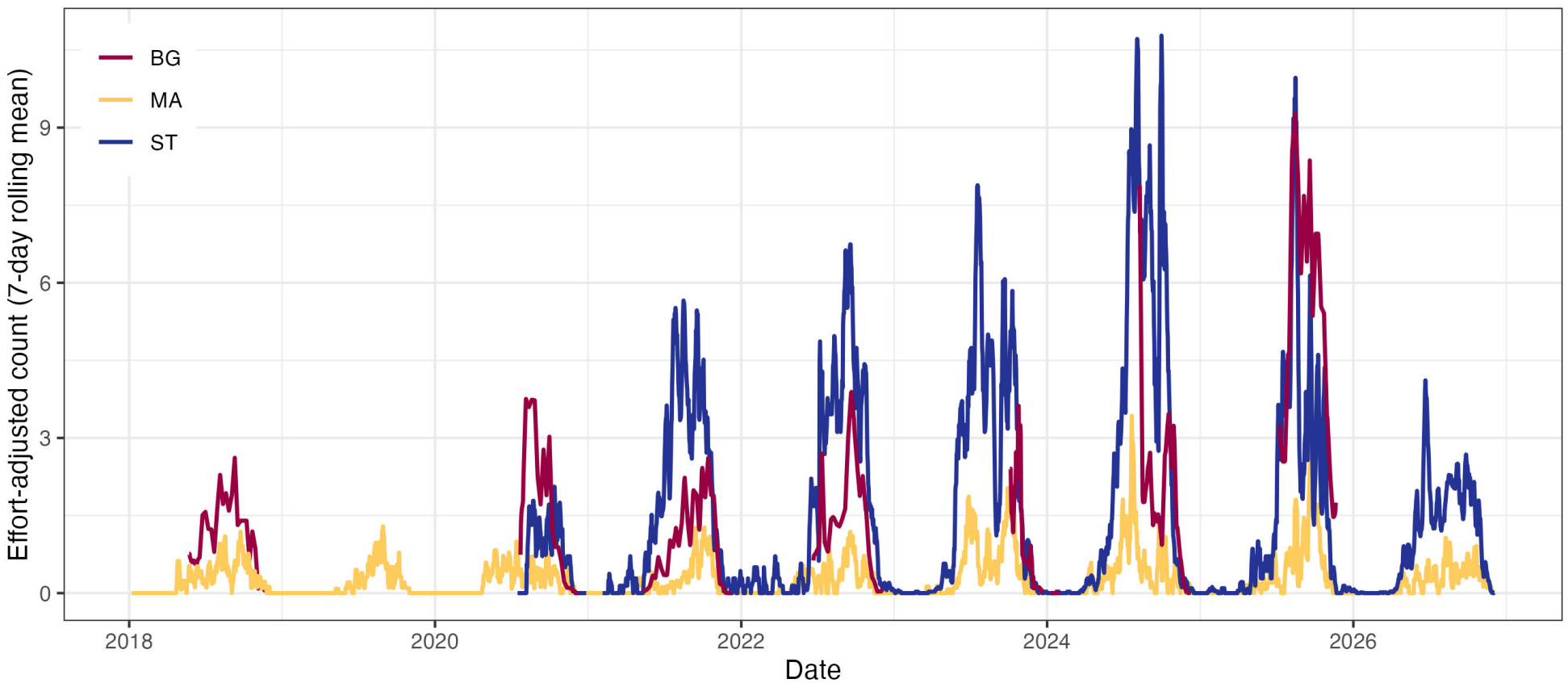
*Aedes albopictus* detections in Barcelona by surveillance source, 2018–2026. Number of *Ae. albopictus* detected by BG-Sentinel adult mosquito traps (BG traps), Internet-connected smart traps (ST), and Mosquito Alert (MA) citizen-science observations. The values for each source are rolling averages over weeklong windows of daily counts adjusted for sampling effort. The time series is complete for Mosquito Alert and partial for the smart traps and adult traps based on when these traps were deployed.

**Figure 2:**
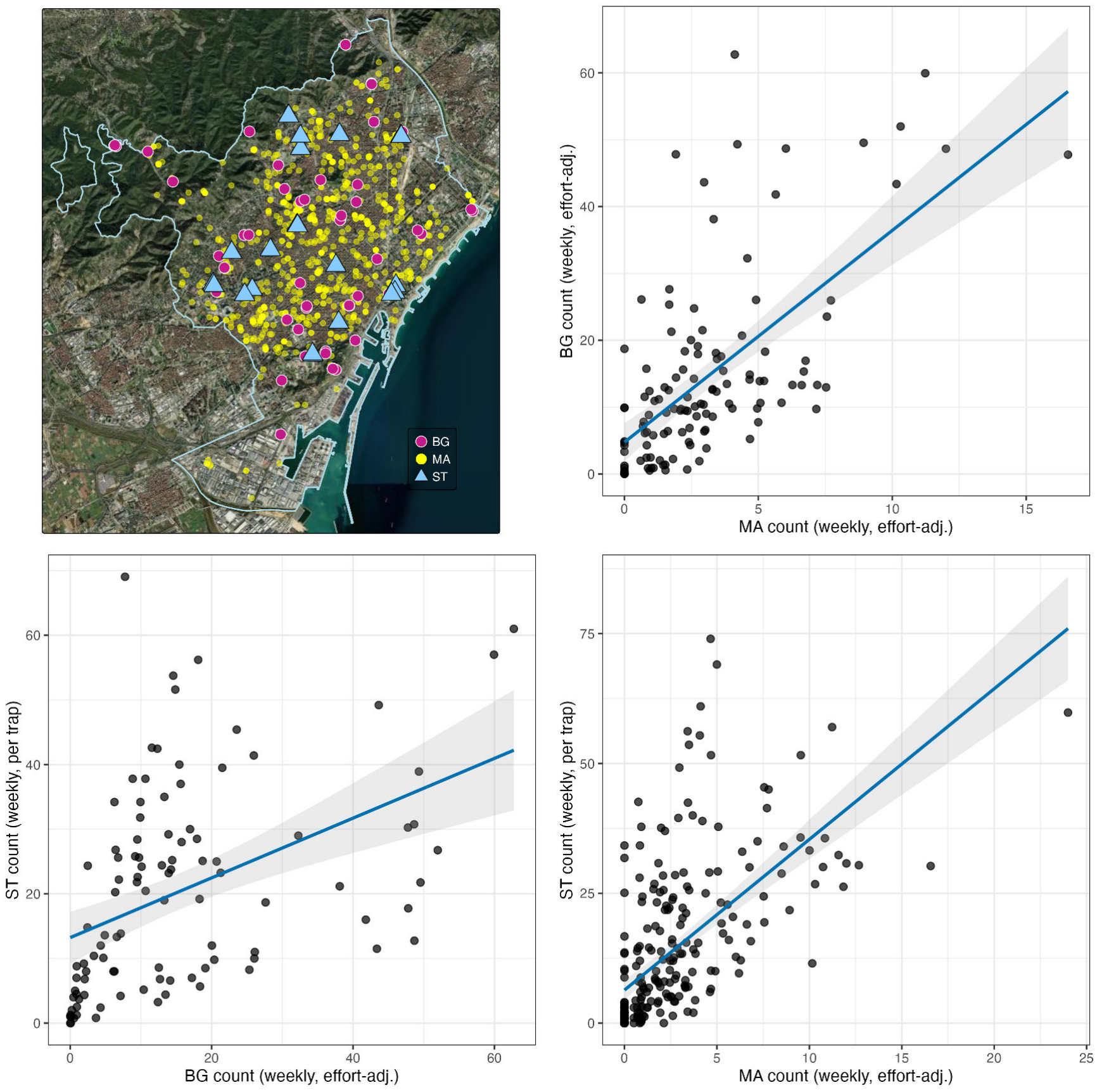
Locations of the three surveillance sources and correlations between their weekly counts. Map (top left) of Barcelona showing locations of Mosquito Alert (MA) observations (yellow), BG-Sentinel adult mosquito traps (BG traps; violet), and smart traps (ST; blue). Scatter plots with linear fits and 95% confidence bands between weekly counts of *Ae. albopictus* in Mosquito Alert observations *vs.* BG traps (top right; Pearson *r* = .64, Spearman *ρ* = .62), Mosquito Alert observations *vs.* smart traps (bottom right; *r* = .61, *ρ* = .75), and BG traps *vs.* smart traps (bottom left; *r* = .44, *ρ* = .56), using all data from 2018–2026 (with 2026 partial). Weekly counts are made by simple aggregations of Mosquito Alert and smart trap data (which consist of continuous streams of observations with exact time stamps). For BG traps, to deal with varying and non-overlapping periods for each trap, we first subdivide trapping periods into days and then re-form them into consistent weeks, as described in the Materials and Methods.

While modest, these correlations suggest that the three sources capture similar information. More important, however, are the differences between the sources. It is in these differences that each source complements the others by capturing information that they miss: The smart-traps provide rich temporal information, recording the exact moment that each mosquito enters the trap. This makes it possible to precisely model weather effects and establish an hourly and daily city-wide measure of mosquito activity. At the same time, these traps provide limited spatial information, as their placement is constrained to suitable sites (e.g. with access to electricity and protected from vandalism). In contrast, citizen science offers much richer spatial information, with participants potentially reporting their encounters with mosquitoes wherever they take place. However, citizen science data must be corrected for sampling biases, which include not only over-reporting at certain locations or times, but also under-reporting and data gaps at other locations and times. BG traps, by contrast, offer more control over the spatial and temporal consistency of data collection, but their deployment is subject to the same siting constraints as the smart traps. Most importantly, BG traps provide a standardized and widely accepted measure of mosquito activity, enabling meaningful comparison with other mosquito surveillance data from around the world (*19, 20*).

### Complementarity Among Surveillance Tools Can Be Leveraged

To leverage this complementarity, we fit three connected models. First, we fit a multilevel negative-binomial model of hourly smart-trap counts of *Aedes* females as a function of weather, time, and date. We use this model to predict the temporal pattern of hourly counts, and we pass these predictions into our second model, a multilevel logistic regression of Mosquito Alert *Ae. albopictus* observations. The second model predicts the presence of *Ae. albopictus* observations sent by participants, as compared to pseudoabsences, as a function of the smart-trap signal combined with land cover and spatial effects. We use predictions from this Mosquito Alert model to inform our last model, which is a multilevel zero-inflated negative-binomial regression of BG trap counts. Fig. S1 summarizes this model pipeline, including the variables used in each model and the connections between the models.

### Temporal Insights From Smart Traps

Weather is clearly an important variable shaping mosquito abundance and exposure risk (*21–24*). In the smart-trap model, we include weather variables based on biological considerations, previous studies, and model assessment (*25–29*). Specifically, we model hourly smart-trap captures as a function of temperature, wind speed, and relative humidity at different timescales (described below), along with seasonal trends, and controlling for trap and trap-year random effects. We find that hourly trap counts have a strong positive but nonlinear relationship with same-hour temperature, with expected counts rising sharply from moderate to warm conditions, peaking around 28 ^◦^C and then leveling off and decreasing somewhat at higher temperatures. Same-hour wind speed has a weak negative relationship with trap counts. These relationships can be seen in Fig. 3, which plots the fitted response for each variable, holding the others at their means.

**Figure 3:**
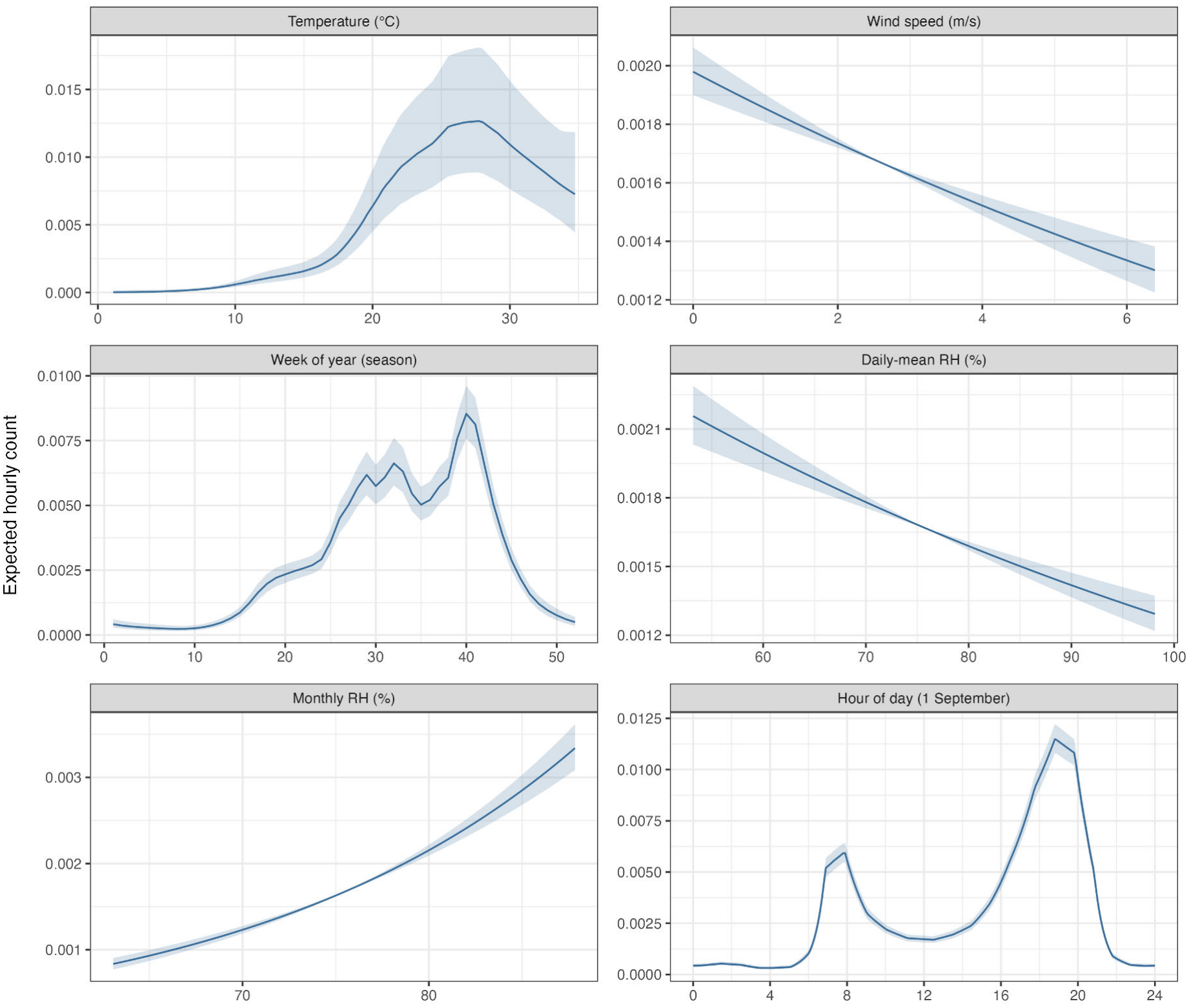
Conditional effects of each variable in the smart-trap model. Each panel shows how the expected number of female *Aedes* mosquitoes detected per hour by a typical smart trap changes with one variable, holding the others at their average values. The panels show hourly temperature, wind speed, week of year (the seasonal cycle), relative humidity averaged over the day and over the preceding month, and time of day, which the model expresses relative to sunrise and sunset and which is plotted here on the clock for 1 September. Vertical scales differ between panels so that each shape is visible; note the very different ranges, with temperature by far the strongest effect. Detections rise steeply between about 18 and 28 ^◦^C and decline at higher temperatures; the seasonal cycle peaks in early October with secondary peaks in mid-July and early August; and the daily cycle peaks shortly after sunrise and again in the early evening. Bands are 95% intervals from the posterior uncertainty of that term alone, leaving out the uncertainty of the intercept and of the other terms, so they show how well the shape of each curve is determined rather than the uncertainty of the count itself.

We find that humidity is also related to trap counts, but the relationship changes depending on the timescale. Higher daily-mean relative humidity is associated with fewer captures, consistent with wetter, more overcast conditions suppressing mosquito activity. In contrast, higher relative humidity averaged over the preceding month is associated with more captures, consistent with sustained moisture supporting the small bodies of water necessary for larval development and, thus, population growth. This two-timescale structure reconciles the seemingly mixed role of humidity reported in the literature (*21, 28*): the sustained, population-level effect is positive, as expected on biological grounds, while the immediate, behavioral effect is negative. (We also tested same-hour (hourly) humidity but found that it carried no additional signal once temperature and seasonal trends were included.) Over their observed ranges the two humidity effects differ in size: expected counts rise roughly fourfold across the observed range of preceding-month humidity, whereas they fall by nearly half across the range of daily-mean humidity—and both are far smaller than the temperature effect (Fig. 3).

The model also captures the seasonal build-up and decline of the *Ae. albopictus* population directly, through a cyclic week-of-year term (Fig. 3). This term also captures the impact of other unobserved characteristics that vary by week, including complex patterns of precipitation and human activities that create and maintain mosquito breeding sites. Light is also known to be an important driver of *Ae. albopictus* activity (*30, 31*), so we include zeitgeber time in the model, capturing the effect of time-of-day relative to sunrise and sunset. Fig. 3 shows the estimated diurnal pattern on local clock time for a selected day of the year. The pattern has two peaks, one shortly after sunrise and the other in the early evening, with lower activity through midday and late night. This is consistent with previous studies (*30*). It is also compatible with the recognized host-seeking and feeding behavior of the species; although trap captures measure mosquito activity rather than human biting directly, this biological coherence adds credibility to the model and its interpretation.

We do not include precipitation in this model. While precipitation has been identified as important in spatially restricted studies (*26*), we do not observe a clear relationship with *Ae. albopictus* activity in our smart-trap data. A likely explanation is that rainfall effects in cities are partly masked by persistent human-mediated water sources, such as street cleaning and garden irrigation, accumulating in urban drainage systems, discarded plastic containers, and other water-retaining microhabitats (*32, 33*). In addition, rainfall’s opposing effects operate on different time scales: rain suppresses flight activity while it falls but can create breeding sites that raise abundance 3-4 weeks later (*26*). At the citywide scale of the temporal signal tracked by our smart trap model, these current and delayed effects, playing out asynchronously across neighborhoods, can largely cancel one another out.

### Spatial Insights from Citizen Science

The characteristics and structure of the natural and built environment strongly influence where mosquito populations thrive and where humans are at greatest risk of exposure (*14, 34, 35*). These influences combine with more dynamic aspects of human behavior, including water use (*32*) and mosquito control activities (*36*), to shape spatial patterns of mosquito population density and biting activity that change over time. These patterns can be detected and studied with the Mosquito Alert citizen science data, which is both more extensive and more intensive in its geographic coverage than the smart trap data, while also including sufficient temporal information at the seasonal and interannual scales to detect spatio-temporal population dynamics. Mosquito Alert observations of *Ae. albopictus* presence extend across Barcelona, covering all of the city’s districts, 90% of its neighborhoods, 34% of its census sections, and 11 of its 22 land cover types; once pseudoabsences are added the data covers all of the city’s neighborhoods and land cover types and 94% of its census sections. These observations include precise timestamps and cover every year in the period modeled in this article (2018-2026), while also extending farther back in time (to 2014).

Citizen science data is prone to sampling bias: observations can only come from places and times where participants are active, and participation varies widely across the city and among individuals. We control for this in part by generating pseudoabsences in proportion to a citywide sampling-effort estimate, using techniques developed in Padilla-Pozo *et al.* (*14*) (see Materials and Methods). Some uncertainty nevertheless remains beyond what the model quantifies: for example, the sampling-effort estimate can itself be wrong, and a single motivated participant can generate more observations from one location than the sampling effort model accounts for. Given that the model is being used for public health decision-making, we apply a strict reliability standard to the model’s spatial predictions, defining zones of high mosquito risk only where a zone’s local effect is (i) credibly above zero, (ii) robust to re-drawing the pseudoabsences, both as is and under a looser sampling-effort assumption, (iii) based on observations from more than one Mosquito Alert participant and more than one season, and (iv) not prone to boundary effects resulting from the zone straddling the city’s perimeter (see Materials and Methods).

The Mosquito Alert model includes random intercepts for the land cover classification of each report’s location, and it also includes as a predictor the distance between that location and the nearest privately-owned space with green land cover. These latter areas, which we term “private green spaces”, have been previously identified by Barcelona’s public health agency (Agència de Salut Pública de Barcelona, ASPB) as an important driver of *Ae. albopictus* risk because of the suitability of green habitats as resting or breeding sites, and because the ASPB cannot access privately-owned spaces for mosquito control (*14*). This is based on the agency’s long-term field experience: private gardens, inner courtyards, and other privately managed green areas frequently act as both breeding and resting habitat while remaining beyond the reach of routine public control operations. Indeed, the ASPB runs a dedicated door-to-door program for private property (*A Casa Teva*) in an attempt to address this problem, but success depends on individual behavioral change among residents. Fine-scale estimates of where risk concentrates around these spaces can help target such labor-intensive interventions. We find that continuous urban fabric, discontinuous urban fabric of high and medium density, other roads and associated land, and sports and leisure facilities are credibly associated with elevated *Ae. albopictus* exposure risk, while forests are associated with lower risk (fig. S2). We also find that *Ae. albopictus* exposure risk drops the farther one gets from private green spaces (Fig. 4).

**Figure 4:**
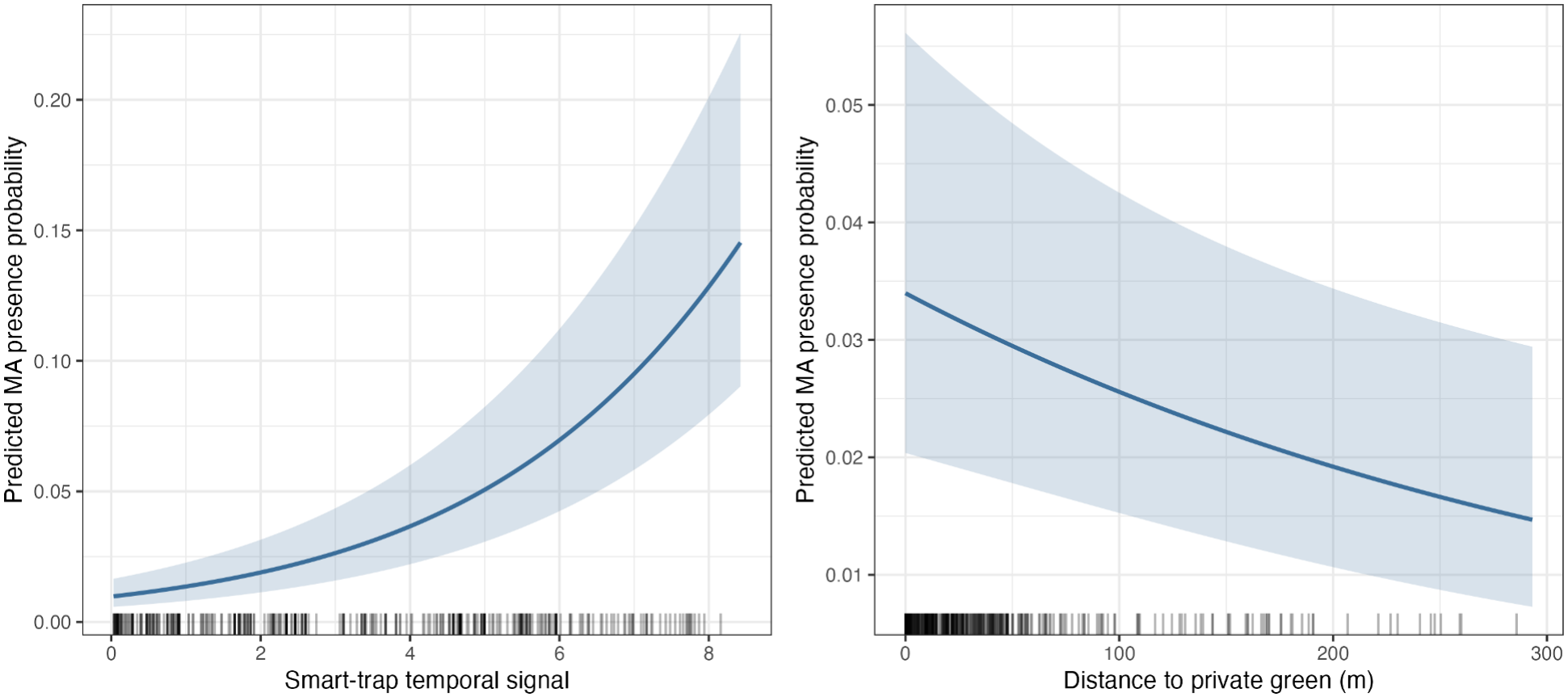
Conditional effects of selected variables in the Mosquito Alert (MA) model. Predicted probability and 90% credible interval of at least one valid *Ae. albopictus* report being sent through Mosquito Alert from a given location in Barcelona, as a function of the smart-trap temporal signal (left) and of the distance to the nearest private green space (right), each with the other covariate held at its median and all random effects (land-cover, grid-cell, year, and neighborhood×year terms) excluded, so the curves show the covariate effects at a city-representative baseline. Tick marks along the horizontal axes show a subsample of the observed covariate values.

The model includes hourly predictions from the smart trap model as a covariate—a continuous, citywide index of mosquito activity that we refer to as the smart-trap activity signal—in order to capture diurnal and seasonal trends. We find a clear positive relationship between the smart trap predictions and the probability of *Ae. albopictus* presence (Fig. 4): holding distance to green space at its median and ignoring random effects, the predicted probability of an observation being an *Ae. albopictus* report rises from about 1% when the smart-trap activity signal is near the bottom of its observed range (2nd percentile) to about 15% near the top (98th percentile).

In addition to these observable forms of variation in environmental context, there are other aspects of the natural, built, and social environment that likely play a role in shaping the spatial distribution of the *Ae. albopictus* population, including water use (*32*) and the impact of mosquito control interventions (*36, 37*). The Mosquito Alert model accounts for these factors using a discrete space-time approach, following Riebler *et al.*’s (*38*) reparameterization of the Besag-York-Mollié model (*39*). We include spatial effects on a 400 m-diameter hexagonal grid—a scale comparable to the mosquito’s typical dispersal range (see Materials and Methods). We combine these with a citywide year effect and a neighborhood-by-year interaction that lets each neighborhood—the scale at which human socio-economic characteristics, water use behaviors, and infrastructure tend to vary—deviate from the citywide level of its year (see Materials and Methods). This makes it possible to detect spatial patterns at sub-neighborhood scales small enough to meaningfully guide mosquito control operations (hexagonal grid), while also capturing year-to-year shifts across neighborhoods.

We find that the 400 m hexagonal grid scale dominates the spatial pattern. This can be seen if we use the model to make point predictions, year by year, on a lattice across Barcelona and then compare the variance of predictions within hexagons to that between hexagons. Using a 20 m lattice (i.e. we make a point prediction every 20 m), we find that each year between 82% and 84% of the variance occurs between the 400 m hexagonal grid cells and no more than 18% occurs within them. As a result, the areas of the city with the highest probability of *Ae. albopictus* presence are largely defined by these hexagonal grid cells.

These high-probability cells have positive spatial effects, indicating that the *Ae. albopictus* probability in them is higher than their land cover predicts. These cells form the basis of the risk zones that the system defines to guide mosquito management operations, as discussed below in the Spatio-Temporal Insights section. No cell’s spatial effect is credibly below zero, suggesting that lower-risk areas are well captured by the land-cover terms themselves (forests, for example).

The pronounced spatial pattern that we see at the 400 m hexagonal grid scale shows no detectable drift over the study period when we test this by refitting the model on subsets of the years (see Materials and Methods). In addition, we see only small neighborhood-scale redistribution of risk across years. The estimated neighborhood×year interaction effects are roughly eight times smaller in variance than the constant spatial effects, so years differ mainly in overall level—absorbed by the model’s citywide year term, which is left out of every prediction. Comparing each neighborhood with the citywide mean between the first and second halves of the period, 7 of the city’s 73 neighborhoods changed credibly, no more than 90% intervals would flag by chance, and the typical change was small. (We retain the space-time interaction term so that the model can detect such shifts if they occur in the future.)

This stability is consistent with the ASPB’s field experience, in which many of the same locations require attention year after year despite large fluctuations in seasonal abundance. The fact that our models corroborate this is particularly important from an operational perspective: a spatial pattern that persists across years supports long-term planning of surveillance networks and preventive interventions, not only within-season reaction.

### Validation and Comparability from Conventional Trapping Methods

The BG traps make it possible to express the Mosquito Alert estimates in a standard entomological unit: the number of females that a trap would be expected to capture at a given place and time. We model the number of female *Ae. albopictus* adults caught during each trap deployment—the interval between setting a trap and collecting its catch—as a function of the Mosquito Alert model’s predicted probability of *Ae. albopictus* presence at the trap’s location, averaged over the days of the deployment, and the deployment’s length (trapping effort). Because the Mosquito Alert predictions are themselves estimates, we propagate their uncertainty into this model by treating them as noisy measurements of the true probability. We include random intercepts for trap-years to account for the unobservable effects of each trap or of the location in which it was placed each year, and a zero-inflation term, tied to the citywide smart-trap activity signal, that captures the tendency of traps to capture no mosquitoes in the off-season. (Nearly all winter BG trap collections are zero, whatever the predicted risk at the trap’s location.) The model shows a clear positive relationship between trap counts and the predicted Mosquito Alert probabilities (Fig. 5): at a Mosquito Alert probability of 25% the expected trap count is about 12 (90% credible interval 9–15) over a deployment of average length (6.75 days), rising to about 30 (22–40) at a probability of 50%. Leave-one-out cross-validation shows that including the Mosquito Alert estimates improves the predictive accuracy of the BG trap model over an otherwise identical specification that uses trapping effort alone (table S1).

**Figure 5:**
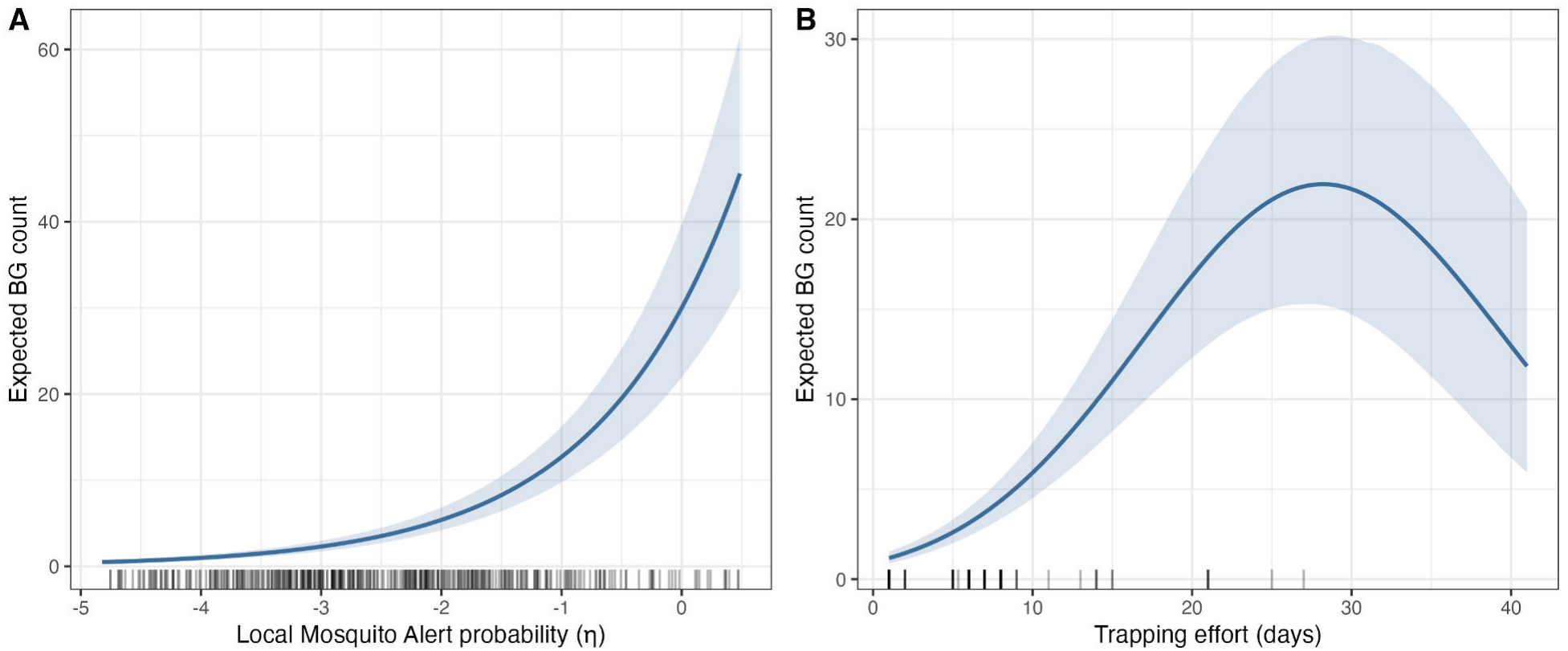
Conditional effects of each variable in the BG-Sentinel adult mosquito trap (BG trap) model. Predicted trap count of *Ae. albopictus* females and 90% credible interval as a function of (**A**) local Mosquito Alert probability (*η*, the Mosquito Alert model’s point-day prediction on the logit scale, carrying both spatial and temporal information) and (**B**) trapping effort, with the other covariate held at its reference value (the mean deployment length of 6.75 days in A; the mean local probability in B) and the zero-inflation term evaluated at the average citywide smart-trap signal, so that the curves are expected counts. Tick marks along each horizontal axis are a subsample of the observed covariate values, showing where the data lie.

This strong relationship between Mosquito Alert predictions and BG trap counts appears to be driven by temporal patterns more than spatial ones. Although this is hard to test definitively, when the Mosquito Alert predictor is separated into its temporal part (the citywide smart-trap signal) and its spatial part (land cover, distance to private green space, and the grid-cell and neighborhood effects), the BG trap counts follow the temporal part closely and show no detectable relationship with the spatial part (see supplementary text). This is unsurprising given how limited the BG traps are in their coverage of both geographic space and land cover types (see fig. S3, discussed below).

### Integrated Model Predictions Provide Detailed Maps of Vector Populations

By combining the smart trap, Mosquito Alert, and BG trap models in this way, it is possible to map spatio-temporal patterns of the *Ae. albopictus* population at high resolution. Fig. 6 shows daily mean predicted counts from the integrated BG trap model (based on the connected smart trap and Mosquito Alert models) for hypothetical traps given 24-hour trapping periods and spaced across Barcelona at 20 m intervals in 2025. Predicted counts are averaged over every day in that year in order to focus on the spatial distribution without the effects of temporal variation. As noted above, the spatial contrasts in this map are those of the Mosquito Alert model expressed in trap-count units; predicted counts also level off at about 23 females per trap-day, because predictions do not extrapolate the Mosquito Alert predictor beyond its range at the trap sites (see Materials and Methods).

**Figure 6:**
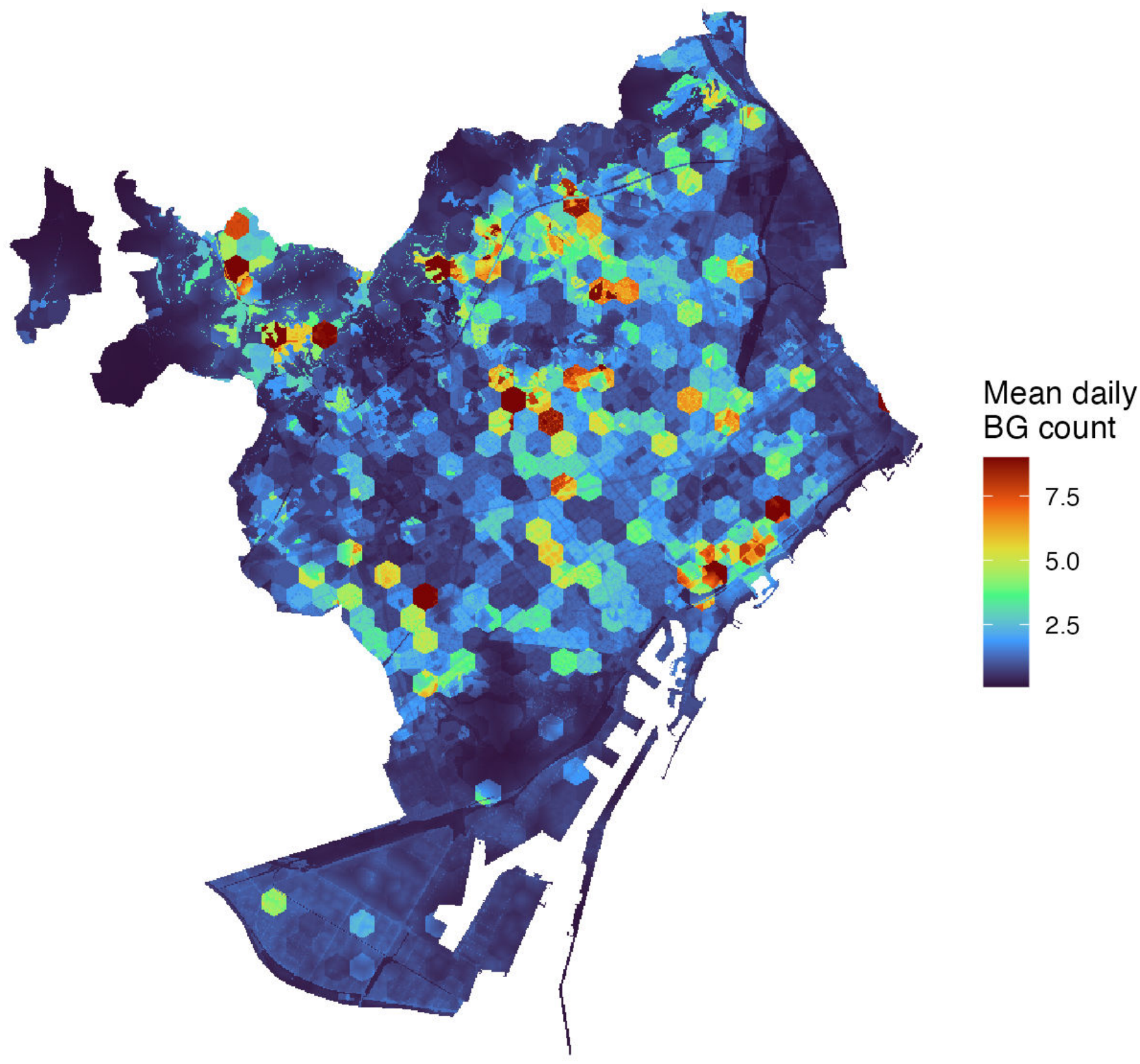
Map of expected 24-hour BG-Sentinel adult mosquito trap (BG-trap) counts of female *Ae. albopictus* at prediction points across Barcelona in 2025. Each value is the expected number of females that a BG trap would capture over 24 hours at that location, averaged across all days of the year. The color scale is capped at 9 females (just above the 99th percentile of lattice points in 2025) so that the highest-count areas do not compress the rest of the range; this affects only the display. The spatial contrasts are those of the Mosquito Alert model expressed in trap-count units. The map shows the full predicted surface; the reliability of its local (grid-cell) component is assessed cell by cell in fig. S13.

The integrated models can be used to make predictions for any day at even higher spatial resolution. Fig. S4 shows predicted BG-trap counts at 5 m resolution for a selected date at the height of the mosquito season across the neighborhood of Sants—one of the high risk areas identified in the Mosquito Alert model (see *Spatio-Temporal Insights Can Aid Public Health Decision-Making*, below) and adjacent to a major commuter railway station. The model resolves credible variation within this single neighborhood: expected counts range from about 0.6 to 23 (where predictions level off), and nearly half of the 5 m surface is credibly different from the neighborhood mean. This fine-scale structure adds important detail to the model’s coarser 400 m spatial field, illuminating the effect of land cover and distance to private green space, with the same interpretation as above: these are the Mosquito Alert model’s contrasts in trap-count units.

These resolutions cannot be achieved from models of BG trap data alone because the inherent limits of BG traps make it impossible to gather data across the same range of values of most of the variables. This can be seen in fig. S3, in which the difference between the land-cover classes covered by the BG traps and by Mosquito Alert is particularly stark. Integrating the Mosquito Alert model predictions into the BG trap model thus improves not only the BG trap model’s accuracy (table S1, discussed above) but also the resolution of the predicted counts.

### Spatio-Temporal Insights Can Aid Public Health Decision-Making

Spatio-temporal aspects of these models are important to consider, particularly in relation to the ways in which predictions can be used for vector management and public health decision-making. Both the Mosquito Alert data and the smart trap data are transmitted and processed in near real time, making it possible to harness them to rapidly detect and respond to new risks. The BG trap data, in contrast, is generated more slowly, as traps are checked and mosquitoes are identified by entomologists manually in the lab. Smart trap and BG trap data are available only during periods when resources are allocated to trapping, which does not happen every year. In contrast, once the Mosquito Alert project was launched in 2014, citizen science observations have arrived continuously, with Barcelona well sampled from the beginning and the geographic scope sampled by citizen scientists spreading over time throughout Spain and beyond. The combination of extensive and intensive geographic and temporal coverage that this has provided makes it possible to estimate seasonal patterns of *Ae. albopictus* risk across the city along with yearly changes. We consider in turn the system’s hindcasts, nowcasts, and forecasts, and then the spatial patterns it identifies.

The system’s hindcasts—its estimates for past dates, from the models fit to all of the data and driven by the weather that occurred—provide valuable reconstructions of *Ae. albopictus* population dynamics. Fig. S5 shows the time series of mean daily BG trap count estimates from 2018 through late November 2026 for the municipality of Barcelona as a whole. These are the counts of *Ae. albopictus* females that a BG trap would be expected to capture in 24 hours at a given location, averaged over a 20 m lattice of locations covering the municipality and smoothed with a 7-day rolling average; the line is the predicted mean and the band its 90% credible interval. The seasons are broadly similar in timing but differ in shape and in overall magnitude. Activity begins to rise in the spring and falls back by late autumn to an off-season floor at which a trap would be expected to catch less than one female per week. Many years also show a bimodal season, with a mid-season trough in August or September. In terms of the overall magnitude of expected BG trap catches, we estimate that 2018 was lower than average, while 2025 was higher than average (see supplementary text).

Aggregating the estimates below the city level makes it possible to explore how these temporal patterns differ across space. Fig. 7 compares the neighborhoods of Sarrià, la Prosperitat, and la Font d’en Fargues as an example. Judged by their June–October means, la Font d’en Fargues has the highest expected counts of the three in every year, although it is only slightly above Sarrià in 2018. La Prosperitat has the lowest through 2023, well below the other two from 2018 through 2021, and has been above Sarrià since 2024. There is more noise at this scale and the credible intervals overlap throughout, so we cannot draw strong conclusions, but the comparison illustrates the value of investigating neighborhood-level change.

**Figure 7:**
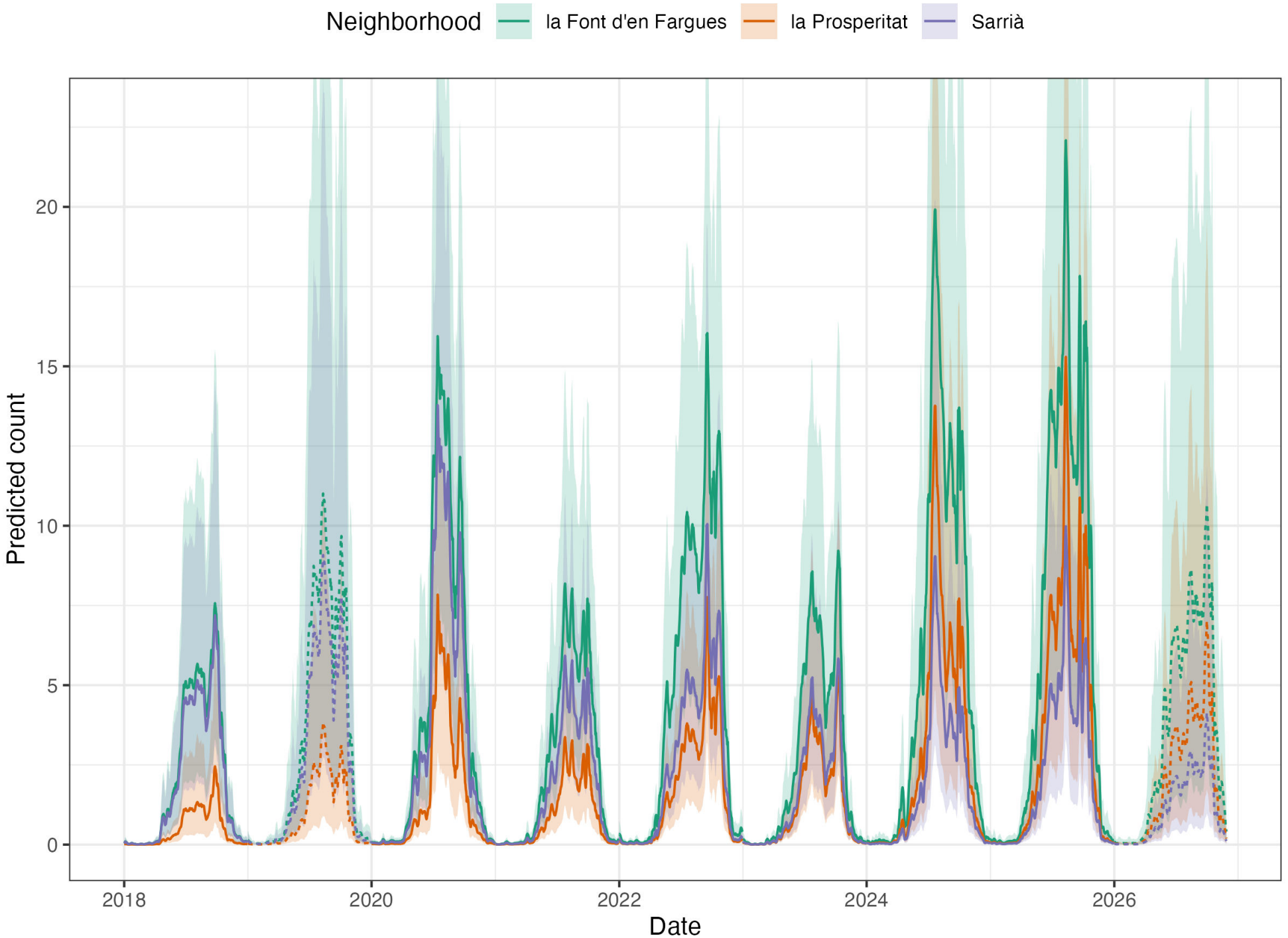
Expected 24-hour BG-Sentinel adult mosquito trap (BG-trap) counts of female *Ae. albopictus* across selected Barcelona neighborhoods during 2018–2026. Counts are estimated on a 20 m lattice and averaged across each neighborhood using a 7-day rolling window. The three neighborhoods shown are la Font d’en Fargues (green), la Prosperitat (orange), and Sarrià (purple). Lines show mean estimates, and semitransparent ribbons show 90% credible intervals; each year’s series includes that year’s level, as in fig. S5 (dashed in 2019 and 2026, which are drawn at the level of a typical year), and the vertical axis ends just above the highest mean, which cuts off the tops of the credible interval ribbons in six of the nine years (the highest upper limit is 41). Sarrià has the second-highest expected counts of the three neighborhoods through 2023 and the lowest from 2024 onward, while la Prosperitat moves from lowest to second; the credible intervals overlap throughout.

While these hindcasts make it possible to compare past seasons, the system is designed primarily for nowcasting. Smart-trap captures and Mosquito Alert reports stream into the system in near real time, flagging the start of each mosquito season as the *Ae. albopictus* population begins to rise (fig. S6). The system then tracks each season’s shape as it unfolds and expresses it in terms of expected BG trap counts. (Although the BG trap data are slower to arrive, the model, once trained, can predict BG trap counts for days without trap data.) The nowcasting is not designed for comparison across seasons; this can be done only in hindsight for completed seasons. Instead the nowcasts provide information about the current dynamics of each season as it unfolds, giving local public health agencies near-real-time information about vector mosquito risk at hourly and daily scales, and at resolutions ranging from meters to neighborhoods (Fig. 6 and fig. S4). In practical terms, these outputs can serve as decision-support tools for operational mosquito management, supporting the prioritization of larval-source inspections and surveillance activities, the placement of BG traps, the early detection of emerging hotspots, the evaluation of control interventions, and the targeting of public communication and awareness campaigns.

The system can also forecast future mosquito population dynamics, although not yet with sufficient skill for operational use. We tested this over the observed period (Fig. 8; fig. S7 for trap counts), generating forecasts at each of four issue dates—1 February, 1 April, 1 June, and 1 August—for each complete season from 2021 to 2025 and for the 2026 season in progress. For each forecast, we refit all three models using only the data available before the issue date and predicted the subsequent 180 days from the ECMWF SEAS5 seasonal weather forecast (see Materials and Methods). We compared the result with the best estimate of the same period: the hindcast without the year’s overall level (which is comparable only across completed years, as noted above). The forecasts follow each season’s rise through the spring but differ in how well they capture its magnitude (fig. S8 and table S2). Forecasts of the probability of presence, from the Mosquito Alert model, did best: averaged over the five complete seasons, they came within a factor of 1.14 to 1.20 of the best estimate, depending on the issue date, with no consistent direction of error. Scored against each season’s citizen-science observations, they also discriminated presences from pseudoabsences nearly as well five to six months ahead as in the first month (area under the ROC curve, AUC, 0.82 against 0.84; fig. S9). Forecasts of BG trap counts did less well: they exceeded the best estimate in all 20 combinations of season and issue date (by only 1 to 3% in three of them), by an average factor of 1.4 to 1.8, depending on the issue date. The weather forecasts explain some of the error. They contained far fewer very hot days than occurred (on average 3 of the June–September days forecast reached 30 ^◦^C, against 17 observed), and in 2026 they were also less dry, which in July and August made them more favorable to *Ae. albopictus* than the weather that occurred: the forecasts for the season in progress, which we call outlooks, issued in May and July 2026 show presence probabilities well above the hindcasted best estimates (Fig. 9). Averaged over a whole forecast, with the models fit on all the data, the forecast weather changes presence by a factor of only 1.04 and counts by 1.06 in the complete seasons, and by up to 1.16 and 1.23 in 2026. In the complete seasons most of the error comes instead from parameters estimated on pre-issue data alone; for counts, mainly those of the BG trap model, as substituting the one fit on all the data cuts the average error from a factor of 1.6 to 1.2. That suggests forecasts will improve as the models are trained on more data, and this appears to be borne out: averaged over the issue dates, count forecasts were off by a factor of 2.0 in 2021–2023, against 1.1 in 2024–2026.

**Figure 8:**
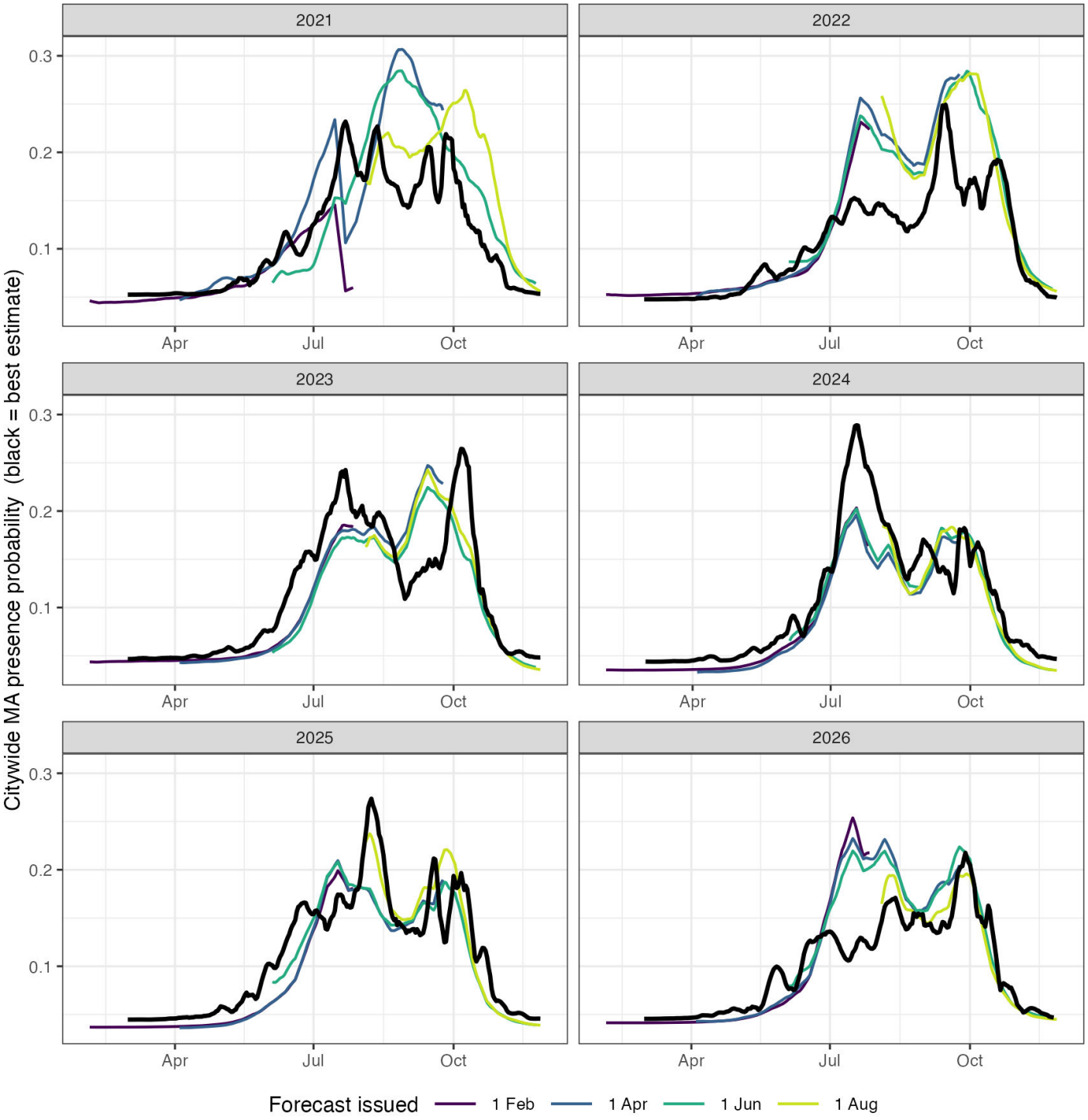
Forecasts of the probability of presence for each season at different issue dates compared to the best hindcasted estimate. Each panel shows one season’s best estimate (black lines), using all data including observed weather (ERA5-Land reanalysis), expressed as the probability of presence from the Mosquito Alert model, averaged over 150 representative locations. The 2026 season was still in progress at time of writing, so its best estimate ends on 28 November. Colored lines are forecasts at each issue date from models refit using only the data available before that date, with predictions for the subsequent 180 days from the issue date’s seasonal weather forecast (ECMWF SEAS5). All lines are 7-day rolling means, and panels share a *y* axis. The 2021 forecasts are based on an average seasonal effect up to 18 July because the smart-trap model is able to estimate a seasonal shape only after that date based on when the smart traps were first deployed. (The straight-line drop shown in the February and April forecasts after mid-July that year is an artifact of the switch from the average seasonal effect to the modeled seasonal shape.)

**Figure 9:**
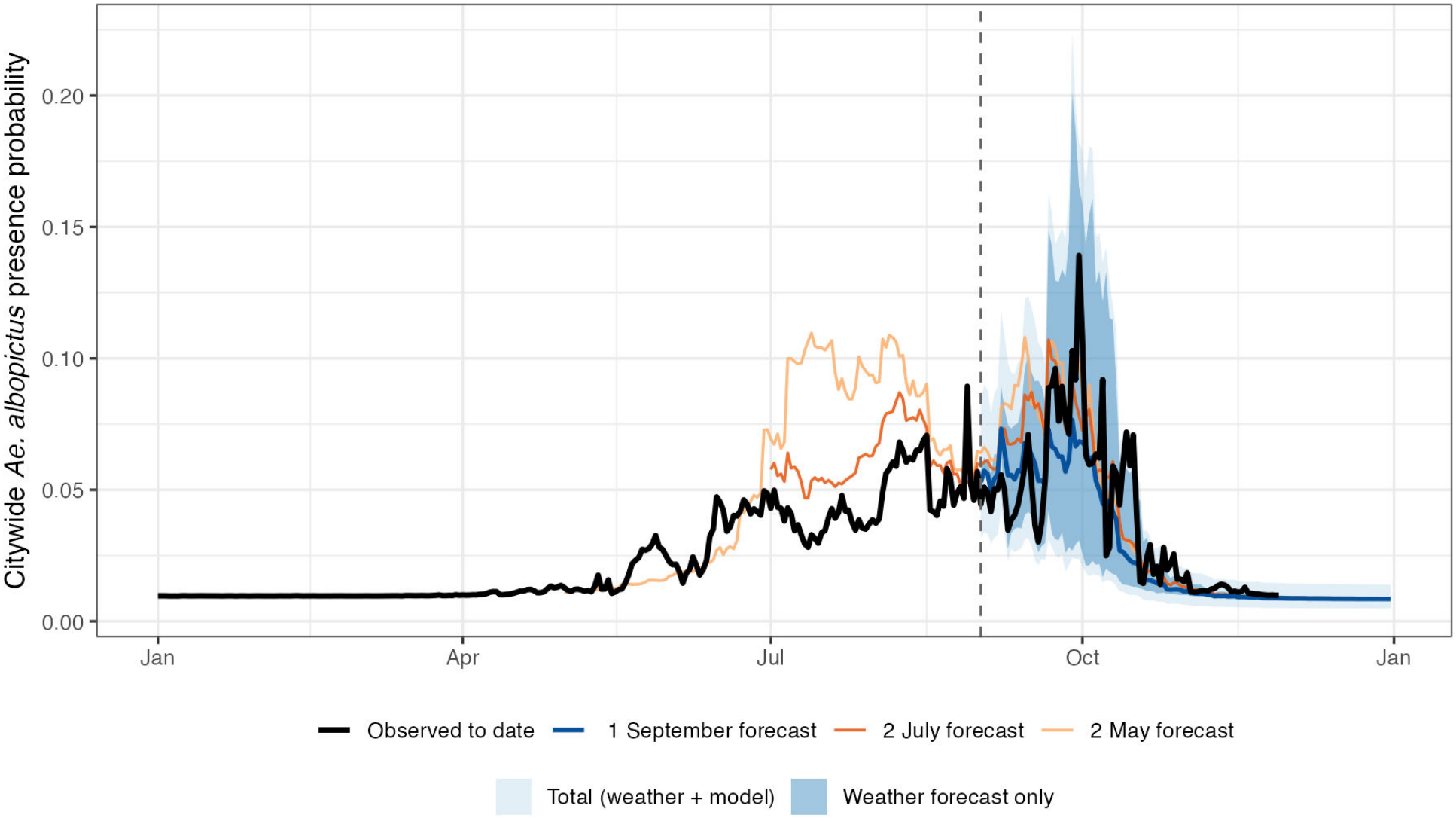
Outlooks for the 2026 season in progress. Black: the citywide probability of *Ae. albopictus* presence to date, from the models fit on all data, including observed weather (ERA5-Land reanalysis, through 28 November). Blue: the outlook issued at the start of September 2026 from the seasonal weather forecast (ECMWF SEAS5), with two nested 5th–95th-percentile bands: the inner (darker) band is the uncertainty of the weather forecast (the spread, across the 51 ensemble members, of each member’s posterior mean); the outer (lighter) band adds the Mosquito Alert model’s uncertainty. Orange: the medians of the outlooks issued at the start of May (lighter) and of July (darker). The dashed line marks the issue date of the September outlook. Each outlook is built from the smart-trap and Mosquito Alert models using only data available before the issue date. Every curve is drawn at the same city-representative baseline (the Mosquito Alert model’s fixed effects, with distance to private green space at its mean), so the curves differ only through the weather they assume and through what the models had learned by each issue date. The outlooks issued in May and July overshot the summer that followed, which was hotter and drier than the seasonal forecasts predicted.

Turning to the spatial patterns of *Ae. albopictus* abundance and activity, the integrated model identifies a stable set of high-risk zones: 400 m cells in which predicted trap counts are persistently among the highest in the city and higher than their land cover alone would predict. The Mosquito Alert model flags 92 such cells as locally elevated; 58 of them pass the reliability standard described above, and it is on these that we base the designations that follow (Fig. 10; the full set of 92 cells, with the 34 that fail the standard hatched, is shown in fig. S10). Eight of these zones, drawn from across the ranking and spanning the range of settings in which elevated risk occurs, are labeled A–H in Fig. 10 (table S3). Several adjoin places where large numbers of people spend time outdoors— where human exposure to mosquitoes, and hence the public-health relevance of elevated risk, is greatest. Zone A covers the blocks beside Sants railway station, Barcelona’s principal commuter hub; it is among the model’s highest-ranked zones and one of its best-corroborated, with 88 validated observations from six different participants spanning eight of the nine years. Zone C covers part of Barcelona’s Parc de la Ciutadella and zoo, both major recreation sites. Zone H lies beside the famous Camp Nou soccer stadium, and zones B and G flank Park Güell, a major tourist destination; zone B covers the dense residential blocks immediately south of the park rather than the park itself. Zone F sits in the low-density settlements of the Collserola hills, where housing intermingles with forest along a commuter rail corridor, and zone D encompasses the Parc de les Aigües and surrounding residential blocks in el Baix Guinardó. Zone E is adjacent to the Horta cemetery, a land use type that has long been associated with *Ae. albopictus* breeding (*40*). (We see no such association at the city’s other cemeteries, which may reflect differences in mosquito management and preventive actions.) When interpreting these zones, it is important to remember, however, that public health risk depends on the co-occurrence of mosquitoes and people, not on mosquito abundance alone—a distinction we return to below when comparing these zones with the public health agency’s operational risk zones.

**Figure 10:**
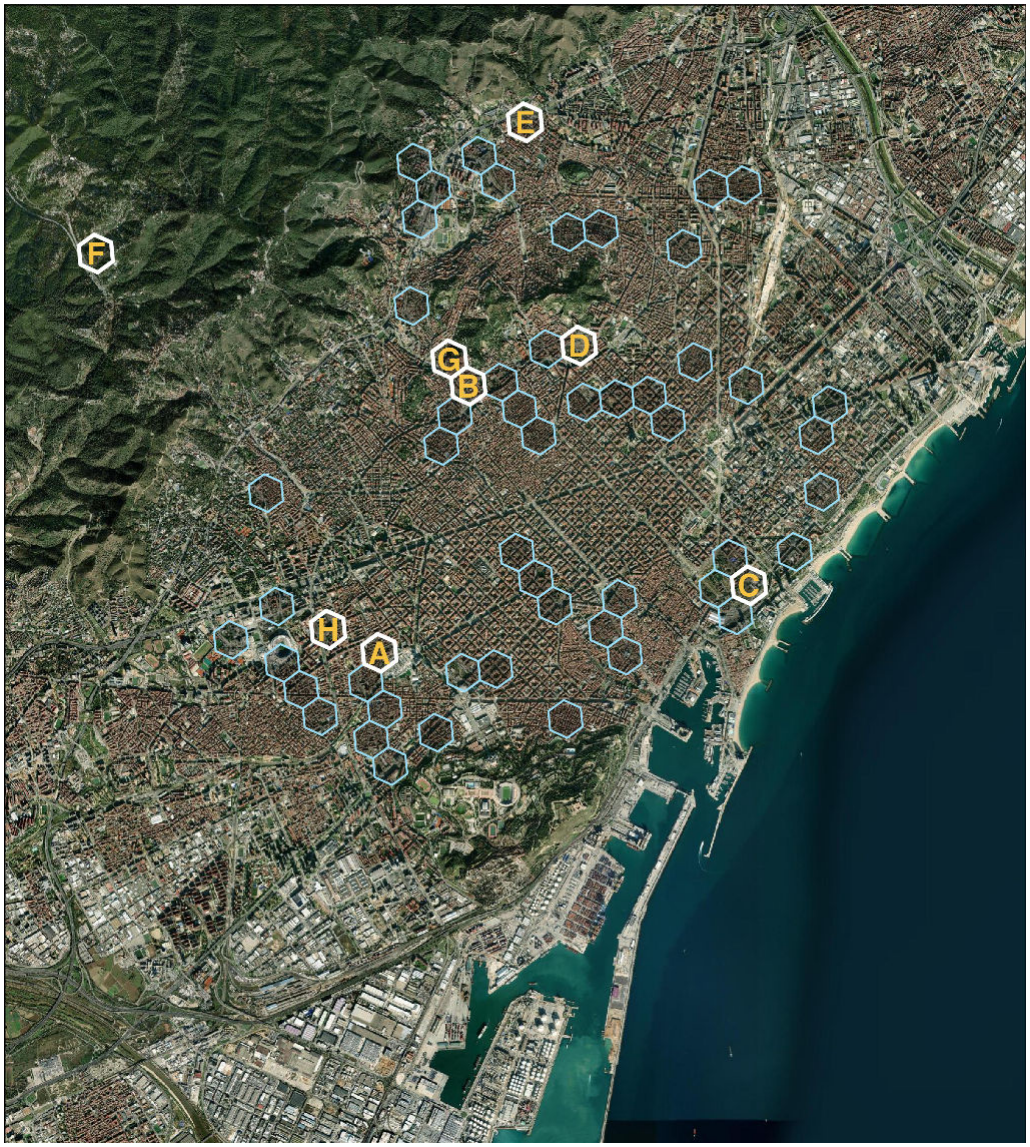
Grid cells with credibly elevated spatial effects in the Mosquito Alert model. Locations of the 58 hexagonal grid cells (400 m) for which the spatial effect is credibly above zero (90% credible interval) and that pass the reliability standard described in Materials and Methods (robustness to re-drawn pseudoabsences and to the sampling-effort floor, corroboration by more than one participant in more than one year, and location mainly inside the municipality), shown against a satellite image of Barcelona. The grid-cell spatial effect is a time-constant term that captures local risk beyond what land cover and distance to private green space predict. Lettered cells provide examples of the range of settings in or around which these elevated cells are situated, including a major railway station (A), recreation sites and parks (C, D), major sporting and tourist destinations (B, G, H), well-connected settlements intermingled in forest (F), and a cemetery (E).

These zones can also be identified early: the map of top-risk zones settles early in each season (fig. S11). When the Mosquito Alert model is re-estimated with the data available at three points in 2025—before the season (prior years only), on 1 June, and on 1 September, near the peak—it identifies nearly the same set of top-risk zones each time. Averaged over 2020–2025, 68% of the cells that are high-risk at the seasonal peak are already flagged before the season, rising to 77% by early June (85% and 89%, respectively, in 2025). Public health agencies can set a priority map at the start of the season and update it as new observations accumulate. Re-estimating the models as the season’s observations accumulate refreshes this information continually to support decision-making and mosquito-management interventions.

The model’s risk surfaces can also be compared to the risk zones that the public health agency already draws. Like many local public health agencies confronting vector mosquitoes, the ASPB starts each year by delineating high-risk zones on which to focus its surveillance and control efforts for the season. These zones are not intended to mark maximum mosquito abundance alone: they reflect an integrated public-health risk assessment, based on the preceding year’s information, that combines entomological information from the agency’s own field surveillance and inspections, complaints received directly from residents, observations transmitted through Mosquito Alert, epidemiological and arbovirus surveillance, the presence of vulnerable populations and sensitive sites such as hospitals and low-income areas, patterns of human activity, and the agency’s entomological expertise (see Materials and Methods). Fig. S12 shows the zones drawn by the ASPB for 2025, based on information from 2024, superimposed on the BG trap model’s count estimates for 2024, shaded by within-year quartile. We made the same comparison for the zones of each year from 2019 through 2026. The agency’s zones and the model’s surfaces agree to some extent. The agency’s zones are small, together covering about 2% of the city in any year, and they consist mainly of public space: urban green space and public facilities make up more than half of their area, and residential blocks about a quarter. At the 20 m scale of the count surface, 84% of the 617 ASPB zones drawn from 2019 through 2026 contain estimates in the top two quartiles of the preceding year and 57% contain those in the top quartile. For comparison, 77% of zones of the same shape and size placed at random across Barcelona contain estimates in the top two quartiles of the preceding year, and 49% of them contain those in the top quartile. The congruence is stronger at the 400 m scale of the model’s spatial field: 34% of the zones touch one of the locally elevated cells, compared to 21% of randomly placed zones and 26% of zones placed at random on the same kind of land cover. Conversely, 39 of the 58 reliable cells (67%) have contained an agency zone in at least one year, compared to 34% of all cells.

More important than the congruence between the ASPB risk zones and our model predictions are the patterns we see in the places where they do not overlap. We find that our model’s predicted counts are highest in the blocks immediately around the ASPB zones and decline with distance from them (fig. S12, right). This pattern may reflect the impact of the ASPB’s mosquito surveillance and control actions inside its risk zones, which are drawn to guide those actions and which tend to encompass public spaces where the agency has greater capacity to act than it does on private property. The pattern likely also reflects several environmental factors, including land use and breeding site availability, but our analysis does not distinguish among these. By identifying areas with elevated mosquito activity outside the ASPB’s risk zones, our model can help guide decisions on how to allocate limited resources most efficiently for mosquito control. To the extent that the areas our model identifies are residential blocks or other types of private property, this may mean carrying out door-to-door information campaigns and other initiatives that support individual and community actions to eliminate breeding sites. Not all of the areas identified by our models will merit action, since they reflect mosquito abundance alone rather than the agency’s integrated assessment of epidemiological risk. Crucially, however, the model makes it possible to evaluate this question in areas of high mosquito activity that would otherwise remain undetected.

## Discussion

The outcomes from the current study should be interpreted in the context of the growing need for improved management of vector mosquitoes worldwide, particularly invasive *Aedes* species (*41,42*). *Ae. albopictus* and *Ae. aegypti* have spread widely in recent decades, accounting for a large and growing share of the global burden of mosquito-borne disease (*43*). *Ae. albopictus* is expanding rapidly across Europe, driving repeated arbovirus outbreaks (*44*). *Ae. aegypti* does not yet play the same role in Europe, but it is already established in Cyprus, Madeira, and several French Caribbean islands (*45–48*), demonstrating the risk that this highly anthropophilic and competent vector now presents (*49*). The integrated approach assessed here can strengthen preparedness, supporting the early detection and monitoring of vector mosquitoes and guiding control actions.

The core challenge of city-level mosquito management, especially for *Aedes* invasive species, lies in inferring fine-scale, timely patterns in mosquito population dynamics that can never be fully observed. Citizen science, smart traps, and conventional surveillance each offer a distinct perspective on these patterns, with their own strengths and limitations across different spatial and temporal scales. Although each source measures a different aspect of mosquito activity, our results show that together they yield far more insight than any one alone.

In this study, we demonstrate an integrated approach for combining these three information sources. Temporally rich smart-trap data are used to inform a model of spatially extensive citizen-science observations, and the results in turn support a model of conventional adult mosquito trap counts that produces interpretable predictions. This framework enables the generation of city-wide estimates of vector risk expressed through a standard and widely comparable metric (trap counts), with sufficient spatial resolution for neighborhood-level decision-making and sufficient temporal resolution (hourly to daily) for public health agencies to respond to both short-term fluctuations and seasonal shifts in risk.

We show how this set of integrated models can help local public health authorities identify and prioritize high-risk zones within neighborhoods. These zones can be identified early in each mosquito season by combining previous data and model estimates with the patterns of data that emerge as the season unfolds. In Barcelona, for example, most of the zones that stand out as high-risk at the seasonal peak are already identifiable before the season begins, from prior years’ data alone, and more than three-quarters by early June (fig. S11), enabling health authorities to commit control resources early and refine their targeting as the season unfolds. Areas of high predicted mosquito abundance are not necessarily areas of high arbovirus transmission risk, which also depends on human exposure, the presence of viremic individuals, and other local epidemiological conditions; entomological nowcasting should be considered a complementary component of integrated public health risk assessment rather than a stand-alone indicator of disease transmission risk. A natural next step is to integrate near-real-time vector activity with the notification and movements of imported viremic cases of dengue, chikungunya, or Zika, to identify the places and periods in which an imported case poses the greatest risk of onward transmission and to guide targeted vector control, active case finding, and clinical awareness (*50*). A further application would incorporate records of the control interventions themselves—larvicide and adulticide treatments, inspections, door-to-door campaigns, and other management actions—which would make it possible to distinguish environmentally driven patterns from the effects of control and to move toward evaluating intervention effectiveness directly.

The ability to update the nowcast as data stream into the models throughout the season is particularly important for mosquito management decisions. It provides a window onto the emerging landscape of mosquito risks that is grounded in observed weather and observed mosquito population dynamics, yet still sufficiently timely to plan and implement effective interventions. The system also produces hindcasts that make it possible to compare completed seasons and forecasts that project up to six months ahead. The forecasts are not yet skillful enough for operational use, but we expect them to improve as training data accumulates and the approach is refined.

Each of the data sources we rely on has known limitations. Smart traps and conventional traps can be placed only in certain locations, and generally not in public spaces. Moreover, running conventional traps can be labor-intensive and slow. Citizen science data has gaps and is prone to sampling bias. Although we adjust for sampling effort and verify that the identified high-risk zones are robust to individual reporters, residual variation in reporting intensity—particularly from highly engaged participants—could still influence some localized zones; this is why we report the number of distinct participants behind each highlighted cell and treat thinly corroborated cells with caution. The conventional traps, for their part, validate the timing of the citizen-science signal far better than its spatial pattern: a denser or differently sited trap network would be needed to test the latter. What we show here is how these limitations can be ameliorated by leveraging the complementarity of these data sources. A large number of trapping locations is not necessary when this data is combined with the more ubiquitous citizen science data. Labor-intensive conventional trapping can be done infrequently and yet still provide the validation and comparability needed for the more unwieldy citizen science data.

The system presented here has the potential to serve as an important tool for vector management, covering both surveillance and control and adding an early-warning component at a time when the risk of vector-borne diseases is increasing globally, in particular in Mediterranean cities. Our findings demonstrate the value of combining adult-trap surveillance (both standardized BG-traps and novel smart-traps) with validated citizen-science observations to characterize spatial and temporal patterns of vector mosquito risk. Future studies should evaluate the performance of our system across additional settings, incorporate environmental and epidemiological indicators, and assess its applicability to the early detection and monitoring of additional species, most urgently *Ae. aegypti*. Operationally, nowcasting systems should complement, not replace, field inspections, conventional surveillance, epidemiological information, and expert assessment within existing vector control programs, where their greatest potential lies in prioritizing interventions and allocating limited resources within integrated vector management.

## Materials and Methods

This section provides details on each of the data sources used in the nowcasting system, and on the statistical models used to draw inferences from them. We first discuss the smart trap data and model. We then discuss the citizen science data and the Mosquito Alert model, and then the conventional surveillance data and BG trap model. Finally, we provide descriptive statistics and correlations between variables, we explain model estimation, comparison, and cross-validation; and we describe how the prediction surfaces and maps are constructed, and how the season is defined and the forecasts are built and scored. Alternative specifications and further robustness checks are described in the supplementary text.

We use a Bayesian multilevel framework for all three models, but specify each model according to the particular structure of its source data. The smart-trap model is an hourly negative-binomial multilevel regression in which hourly smart trap counts of *Aedes* females are predicted by temperature, wind speed, relative humidity, and time, with random intercepts for each trap and for each trap in each year. The model uses a smoothing function of hourly temperature with second order random walk priors (RW2) (*51, 52*) in order to capture the non-linear relationship between same-hour temperature and *Ae. albopictus* activity. The model also includes same-hour wind speed, again focused on the immediate effects on activity, although in this case introduced as a linear term. Relative humidity is modeled at two timescales: the daily mean and the mean over the preceding 30 days, each entering the model linearly. The model also includes, as covariates, a cyclic circadian smoothing term using zeitgeber hour—a function of clock hour that captures the distance from sunrise and distance to sunset, along with a cyclic smooth over week of year for the seasonal shape. Finally, trap random intercepts and trap-year random intercepts are included to absorb the large differences in catch rate between traps and between a trap’s years.

The Mosquito Alert model is a point-based Bernoulli spatio-temporal model of *Ae. albopictus* observations transmitted through the system by citizen scientists and validated by experts. The model includes a spatial random effect for each cell of a 400 m hexagonal grid, using Riebler *et al.*’s (*38*) reparameterization of the Besag-York-Mollié model (*39*) (BYM2), combining a spatially autocorrelated component with cell-specific variation; a citywide year effect that is estimated but left out of every prediction (see the Mosquito Alert Model subsection); and a neighborhood-by-year interaction that lets each neighborhood deviate from the citywide level of its year, along with land-cover random intercepts, distance to private green space, and the smart-trap temporal signal. The two spatial scales capture different aspects of the data: the 400 m cells capture a high-resolution spatial effect that appears constant over time, whereas the neighborhood terms capture potential changes across seasons that cannot be detected at smaller spatial scales. Sampling effort is accounted for through pseudoabsence generation (described below).

Finally, the BG-trap model is a zero-inflated negative-binomial multilevel regression in which the local Mosquito Alert probability (the Mosquito Alert model’s point-day prediction at the trap location) enters as a covariate measured with error, such that the Mosquito Alert model’s own uncertainty is carried into the trap-count model, together with a quadratic trapping-effort term and trap-year random intercepts. Overdispersion is captured by a constant negative-binomial shape parameter, and the probability of an empty trap is allowed to rise as the citywide smart-trap activity signal falls, which is what makes the model reproduce the empty traps of the off-season.

Each of the three models has a term for the level of each year (the trap-year intercepts of the smart-trap and BG trap models, and the year effect of the Mosquito Alert model), which is estimated but left out of the nowcasted and forecasted predictions because these levels are not well estimated until each year is completed. The BG trap catches are subsequently used to compare the levels of completed seasons as hindcasts (see supplementary text).

The full modelling pipeline was coded with the help of large language models (Anthropic’s Claude Fable 5, 5.1, and 5.2, and Opus 4.8, 5, and 5.5), under the authors’ direction and supervision, and published under an open source license (see Data and materials availability).

### Smart Traps

The system relies on data from a network of Vectrack smart traps (Irideon, Barcelona, Spain) that has operated in Barcelona since July 2020 and has grown over the study period: four traps came online in July 2020, five operated from 2021 through 2024, nine in 2025 (staggered, so that no more than four ran at once), and 15 in 2026, with 22 distinct trap identifiers appearing across the full series (20 devices, two of which appear under a second name in 2026). Each device consists of an Internet-connected optical sensor mounted on a BG-Mosquitaire mosquito trap (Biogents AG, Regensburg, Germany). As insects enter the trap and pass in front of the sensor, they modulate a collimated 940 nm light beam emitted by an array of light-emitting diodes, casting a rapidly changing shadow on a facing photodiode array; this wingbeat signal is recorded and then classified by genus and sex using machine learning methods (*16–18*). In this study, we use only those records that the smart traps label as female mosquitoes of the *Aedes* genus, and, drawing on our decades of surveillance experience indicating that other *Aedes* species are extremely rare in the municipality of Barcelona, we assume these are exclusively *Ae. albopictus*. Captured insects are also collected from the traps and identified by expert taxonomists to validate and refine the automated classification system. (These human-derived classifications are not incorporated into the analyses presented here.) The classification model is the same as that used in González-Pérez *et al.* (*53*), trained on a laboratory dataset of 14,067 recorded mosquito flights collected between 2018 and 2024. The dataset includes precise timestamps for each insect detection, and these data are uploaded to a server every 15 minutes. In addition, each device sends a test signal (a pulse) to the server at a fixed interval to confirm that it is operating: every 30 minutes for the five devices installed in 2020–2021 and every 60 minutes for the devices installed from 2025. Both the classified insect signals and the test pulses are available from the server in near real time via an API.

#### Smart Trap Data

The smart trap counts of female *Ae. albopictus* are used to fit the smart-trap model; it is that model’s daily prediction, not the raw counts, that enters the Mosquito Alert model as the smart-trap activity signal, on every day whether or not traps were running. The smart-trap modeling workflow relies on test pulses and signals classified as female *Ae. albopictus* from Barcelona traps from 16 July 2020, when the first traps came online, and the model’s estimates of the seasonal shape were based on a full year of data by mid-July 2021. For the descriptive comparisons in Results, signals and test pulses are summed for each trap and day; the model itself works at the hourly scale, as described below.

#### Weather Data

The smart-trap model uses hourly weather from the ERA5-Land reanalysis (*54*), taken at the single native 0.1^◦^ land cell that covers central Barcelona (41.4^◦^N, 2.1^◦^E): 2-meter air temperature, 2-meter dewpoint temperature, and wind speed, with relative humidity derived from air temperature and dewpoint temperature using the Magnus approximation. A smart trap can be switched off or lose its connection for part of a day, so we use the test pulses to decide which hours count. A trap-hour enters the model as an observation only if the device sent its full complement of pulses during that hour (two for the earlier devices, one for the later ones), that is, if it was operating for the whole hour; other hours are excluded (about 2% of trap-hours). For each such hour, the model uses the same-hour temperature and wind speed and summarizes humidity at two timescales: the daily-mean relative humidity and the mean relative humidity over the preceding 30 days. Same-hour temperature and wind are treated as affecting the mosquitoes’ immediate flight and host-seeking activity; the daily-mean humidity captures short-term (behavioral) effects, while the preceding-month humidity captures slower, population-scale effects on the size of the emerging adult population. Slower seasonal population dynamics are captured separately by the cyclic week-of-year term of the model (below); because the model’s trap-year terms are left out of its predictions, the predicted signal differs between years only through the weather.

#### Smart Trap Model

The smart-trap model is an hourly negative-binomial regression on the per-trap smart-trap series (estimation is described in the Model estimation subsection below). A trap-level random intercept absorbs the large between-trap differences in catch rate that a citywide-aggregate model cannot; this allows the smart traps deployed from 2025 onward to be included and yields a composition-neutral citywide index, since predictions are made at the population-average trap (i.e. with the trap and trap-year random effects set to zero). We treat the count *y_h_* of female *Ae. albopictus* recorded in hour *h* at trap *t* (*h*) as the realization of a negative-binomial random variable with mean *µ_h_* and shape parameter *ϕ*_ST_, and we model the mean as:

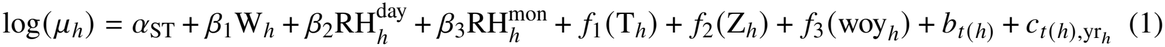

where W*_h_* is same-hour wind speed, 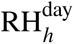 and 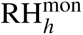 are the daily-mean and preceding-30-day mean relative humidity (each entering linearly), *ƒ*_1_(·) is a second-order random-walk (RW2) smooth of same-hour temperature T*_h_*, *ƒ*_2_(·) is a cyclic RW2 smooth over within-day time Z*_h_*(zeitgeber hour, relative to sunrise and sunset), *ƒ*_3_(·) is a cyclic RW2 smooth over week of year (the seasonal shape, which repeats each year), *b_t_*_(*h*)_ is an IID trap random intercept, and 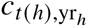 is an IID trap-year random intercept (trap *t* (*h*) in calendar year yr*_h_*), which absorbs differences in a trap’s catch rate from one year to another; neither intercept enters a prediction, so the citywide signal carries no year-specific level. Every trap-hour in the model represents one full hour of operation (since hours without all expected test pulses are excluded), so we do not further adjust for trapping effort. We use random-walk smooths for temperature, hour, and week rather than polynomial terms so that the shape of each response is learned from the data rather than imposed. The standard deviations of the smooths and of the random intercepts have penalized-complexity priors (*55*), which shrink each term toward a simpler base model (a straight line for temperature, no effect for the others); the priors of all three models are given in the supplementary text. The fitted responses are shown in Fig. 3.

### Citizen Science

Our nowcasting system also uses observations of adult mosquitoes collected through the Mosquito Alert citizen science system (*11, 12*). These observations include precise geolocations, taxonomic observations and photographs of the observed mosquitoes made by citizen scientists at the time of reporting. They also include validation labels made in near real time by an AI image classification system (*56*) and then subsequently by a team of expert entomologists based on the photographs, indicating the experts’ assessments of the species shown in the photographs. This adult mosquito reporting data is augmented by optional and anonymized background tracking, which is used to estimate and adjust for uneven sampling effort. For Mosquito Alert participants who provide informed consent, the background tracking consists of geolocations recorded on their mobile phones at five randomly selected times each day and masked (prior to transmission to the server) using cells of 0.025 degrees latitude by 0.025 degrees longitude.

#### Mosquito Alert Observations

The Barcelona citizen science data we use here involves 1,184 adult tiger mosquito observations sent by citizen scientists from within Barcelona municipality between 1 January 2018 and 28 November 2026 and classified by Mosquito Alert as *Ae. albopictus* because either (a) the photograph included with the observation was assessed as showing *Ae. albopictus* by the expert entomological team that validates Mosquito Alert observations—we include observations at both of the system’s expert-confidence levels, “confirmed” and “probable”— or (b) for recent observations not yet reviewed by the expert team, the photograph was classified as *Ae. albopictus* with high confidence by the Mosquito Alert AI image classification system. The analysis relies on 1,131 observations in category (a) and 53 observations in category (b).

The issue of sampling bias comes from the fact that Mosquito Alert uses an opportunistic reporting approach (*57, 58*), letting citizen scientists participate freely at any time and place rather than asking them to observe and report in a more systematic way. To control for sampling biases at the city and neighborhood scale, the Mosquito Alert workflow incorporates estimates of participants’ sampling effort based on the methods described in Padilla-Pozo *et al.* (*14*). These estimates combine census-tract-level variation in the probability of citizen scientists reporting mosquito activity with participants’ individual reporting propensities, estimated from anonymous background tracking discussed above. The full procedure, including the propensity estimates shown in fig. S14, is described in the Mosquito Alert Sampling Effort Data subsection below.

#### Socioeconomic Data

We rely on socioeconomic data about the residential population of Barcelona’s census tracts (*secciones censales*) to adjust our citizen science models for sampling effort (see the Mosquito Alert Sampling Effort Data subsection below). This adjustment, which follows Padilla-Pozo *et al.* (*14*), involves constructing four socio-economic variables: (a) yearly net mean income per consumption unit (INC), (b) percentage of census tract households composed of a single member (PSH), (c) mean age of the census tract residential population (AGE), and (d) population density (POP). We take INC, PSH, and AGE from the Spanish National Statistics Institute’s (INE’s) atlas of income distribution, with the units of consumption in INC defined as 1 for each adult member, 0.5 units for member 14-18 years old, and 0.3 for each younger member (*59, 60*). We calculate POP from Barcelona’s continuous administrative register of domicile (*padron*), dividing each census tract’s residential population by the area of its polygon in the Ajuntament de Barcelona’s administrative cartography, expressed in persons per hectare.

#### Mosquito Alert Sampling Effort Data

We rely on the Mosquito Alert sampling effort data, an open data set published daily, with values given on a grid of 0.025 degrees longitude and latitude (see fig. S14). The grid cells are used to protect participant anonymity and we refer to them as sampling cells. Our analysis in this article uses dataset version v2026.12.03, downloaded on 4 December 2026 (*61*). Our pseudoabsence generation and sampling-bias adjustment (described below) use the data set’s SE_expected variable, which represents the expected number of participants sending at least one report from each sampling cell during each day from 2018 onward, calculated as follows: First, we estimate the discrete hazard function (*62*) for participants’ reporting, calculated as the empirical probability of participants sending a report (any type of report) through Mosquito Alert on each day since they register, treating reporting as a repeated event: every day on which a participant has the app installed is a separate trial on which they may or may not report, and sending a report does not remove a participant from the risk set on subsequent days (*63*). Second, we assign these empirical hazard estimates— smoothed at long tenures, where the number of participants at risk grows small (fig. S14)—to each track in the background tracking data based on time since registration (using the first background geolocation of each participant as a proxy for registration time, since the registration event itself is associated with the reporting data, not the background tracking data). We calculate the expected number of participants sending at least one report from each cell each day by summing these probabilities by sampling cell and by day. In other words, if we let Daily-Cell-SE_*jk*_ represent the value of SE_expected for sampling cell *j* on day *k*, then:

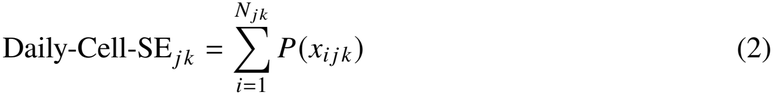

where the participants in sampling cell *j* on day *k* are indexed from *i* = 1 to *N_jk_*. We also calculate the expected number of participants sending at least one report from each cell each year *l* by summing the individual probabilities by sampling cell and by year:

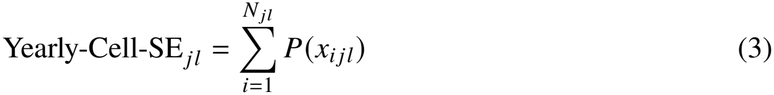

We downscale the Daily-Cell-SE from sampling cells to census tracts using the sampling bias adjustment explained in Padilla-Pozo *et al.* (*14*). This involves estimating an adjusted sampling effort by year for each census tract based on a model of the probability of citizen scientists reporting adult mosquitoes or mosquito bites in the vicinity of sites in which the ASPB has confirmed mosquito activity. As described in that article, the model uses the ASPB’s routine mosquito surveillance data, which includes the location of each Barcelona catch basin drain in which mosquito activity was detected each year. Catch basin drains are key elements of urban water drainage systems, but they frequently retain enough stagnant water to become ideal mosquito breeding habitats (and may well represent the most significant source of mosquito production in public spaces in many cities). The bias adjustment model takes the active drain-year as its unit of analysis and models the log odds of Mosquito Alert having received any report of an adult mosquito or a mosquito bite within 200 m of each drain during the year in which it was detected as being active. Treating each observation during year *l* of active drain *m* located in tract *n* in cell *j* as the realization of a Bernoulli random variable with mean *π_jlmn_*, the log odds, *λ_jlmn_*, of citizen science reporting is modeled as:

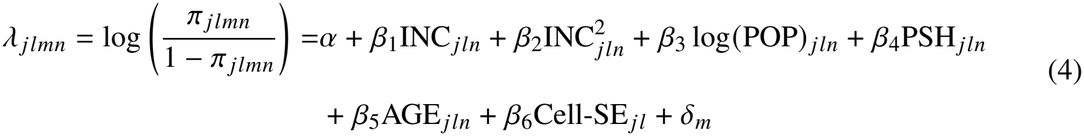

where *δ_m_* represents a random intercept for each drain *m* to account for autocorrelation between observations from the same drain in different years, Cell-SE represents the yearly sampling effort during year *l* for the sampling cell in which drain *m* lies, INC, POP, PSH, and AGE are as defined above, and the *β* terms represent the estimated coefficients on each variable.

We define Yearly-Tract-SE *_jln_*, the yearly sampling effort for year *l* and tract *n* located in cell *j*, as the probability *p_jln_* predicted from Eq. 4 for year *l* of tract *n* located in cell *j* setting *δ_m_* (the drain random effect) to zero. Thus, we predict the log odds, *λ_jln_*, of citizen science reporting for year *l* and tract *n* located in cell *j*, ignoring the drain random effect, as

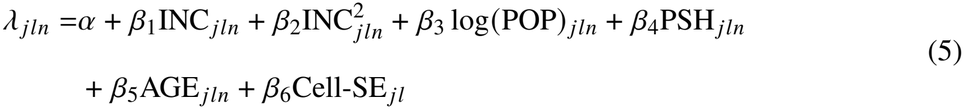

then, converting the logit prediction to a probability, we can express Yearly-Tract-SE*_jln_* as:

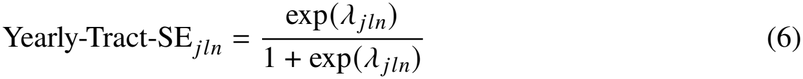

These are the values shown, averaged over 2018–2026, in the map of fig. S14.

#### Pseudoabsences

Our Mosquito Alert model relies on pseudoabsences, which we generate on a lattice of points drawn across Barcelona at 20 m intervals for each year in this study (2018–2026). We assign Yearly-Tract-SE (Eq. 6) to each of these points based on the census tract into which it falls. We then draw ten pseudoabsences per presence in total, allocating them to years in proportion to each year’s summed expected sampling effort, and taking a random sample within each year from the lattice with sampling weights proportional to Yearly-Tract-SE. Finally, we assign each sampled pseudoabsence a specific date by drawing from the days of its year with weights proportional to that day’s citywide expected sampling effort (the sum of Daily-Cell-SE over cells). Pseudoabsences that fall on a neighborhood-day with no recorded sampling effort and no report are removed (40% of the draw). The rationale is that cells with high sampling effort but no detections of the target species are more reliable indicators of true absence. In this way, our pseudoabsences are distributed spatially based on our small-spatial-scale sampling effort estimates, and they are distributed temporally based on our small-temporal-scale sampling effort estimates. This procedure yields 7,049 pseudoabsences alongside the 1,184 presences that fall within the municipal perimeter with complete covariates; because the pseudoabsences follow sampling effort, they are unevenly spread over the years (2,742 of them fall in 2023, when participation surged).

#### Land Cover Data

The Mosquito Alert model also relies on two measures of land cover. First, we use data from the Copernicus Urban Atlas (*64*), in both its 2018 and 2021 editions (https://land.copernicus.eu/en/products/urban-atlas): observations and prediction points dated before 1 July 2019 are assigned land-cover classes from the 2018 edition and later ones from the 2021 edition, so that each point’s land cover reflects the best information for the time of observation. The 2021 edition subdivides the green-urban-areas class (coded 14100) into public-access (coded 14110) and unknown-access (coded 14130) subclasses; we recode both back to the parent class so that urban green areas form a single land-cover level across editions. Within the municipality the Urban Atlas distinguishes 22 land-cover classes. The percentage of the city’s area covered by each of them is shown in table S4, and their positions are shown in fig. S15.

Second, we use data on green areas provided by the ASPB based on Normalized Difference Vegetation Index (NDVI) values. These are calculated from orthophotos taken by the Cartographic and Geographic Institute of Catalonia (*65*), and they are cropped to private spaces in Barcelona. As explained in Padilla-Pozo *et al.* (*14*), the ASPB’s routine surveillance suggests that these private green spaces serve as important mosquito breeding sites. As in that article, we characterize each location’s proximity to these spaces using the distance to the closest private green space. For each observation *o*, we compute the distance *d_o_* (in meters) to the nearest private green space and, after standardizing it to zero mean and unit variance, enter it directly as a covariate in the Mosquito Alert model. The distances involved are short relative to the flight-based dispersal distance of *Ae. albopictus*, on the order of 200 m (*14, 66*): 95% of the presence locations lie within 111 m of a private green space, so the covariate measures proximity at a scale that mosquitoes from these spaces can readily cover.

#### Hexagonal Grid Cells

The Mosquito Alert model incorporates a grid of hexagons with a 400-meter diameter drawn across the city of Barcelona to account for spatial variability as a random effect. This hexagonal grid helps capture underlying patterns in the spatial distribution of the *Ae. albopictus* population that are not fully explained by the model’s other covariates. The grid-cell random effect is constant over time by construction; year-to-year variation enters through the neighborhood-by-year interaction described below. We chose a 400 m cell diameter because it is comparable to the typical lifetime dispersal range of adult *Ae. albopictus*—on the order of a few hundred meters (*66, 67*)—and to the scale at which the ASPB plans control operations, so that the grid resolves variation that the mosquito itself can generate and that managers can act on. Three spatial units therefore appear in the model: census tracts and sampling cells carry the sampling-effort estimates used to place pseudoabsences; the 400 m hexagonal cells carry the cell-level spatial effect; and neighborhoods (discussed below) carry the year-varying interaction.

#### Grid-Cell Intercepts: Credibility, Corroboration, and Robustness

Positive grid-cell random intercepts identify locations in which the probability of *Ae. albopictus* reporting exceeds what the model’s land-cover and green-space covariates predict. The model is point-based: the grid-cell term is a random intercept shared by all points in a cell, estimated alongside the land-cover random intercepts, which are pooled across the whole city; a cell’s intercept is therefore positive when its observations exceed what its land cover alone would predict, as when a stretch of forest that is generally poor habitat harbors a local *Ae. albopictus* population. We treat a cell as locally elevated when the 90% credible interval of its grid-cell spatial term lies entirely above zero; zero here is the mean of the spatial field over the whole lattice of 1,837 cells. Because this term is constant over time by construction, this is a time-free statement about the cell, read directly from the posterior marginals. We also record, descriptively, whether the cell’s combined effect (the grid-cell term plus the neighborhood×year interaction covering it) is credibly elevated in each complete year (2018–2025), calling a cell consistently elevated when this holds in all eight years; because the constant term dominates, consistency across years reflects one strongly elevated spatial effect that the neighborhood-level temporal term never offsets; it is not eight independent confirmations, and it is therefore a corollary of the spatial stability reported in Results rather than an evidence criterion.

The credible intervals above express our system’s modeled uncertainty, but this does not capture two other sources of uncertainty. The first is sampling-effort uncertainty, which is not quantified. Pseudoabsences are generated in proportion to estimated sampling effort, so error in that estimate shifts the center of a cell’s spatial effect rather than widening its credible interval: elevated risk in a lightly sampled place cannot be distinguished from underestimated effort from these data alone. We therefore refit the model twice with pseudoabsences re-drawn under different random seeds and once with the spatial sampling-effort weight of every candidate pseudoabsence location floored at the citywide median before pseudoabsence generation, which lets pseudoabsences land in low-effort cells at the typical citywide rate. The grid random intercepts of each refit are compared with those of the final model in fig. S16.

The second source is reporter behavior: the effort adjustment accounts for how many people were present to report, not for how any one of them behaved, and a single participant repeatedly reporting from the same place can elevate a cell on their own. Citywide, the most active 5% of participants contribute roughly 40% of the validated *Ae. albopictus* observations. We therefore count the distinct participants behind each cell’s observations, using per-report participant identifiers from the internal Mosquito Alert database (as counts only; table S3). As a diagnostic on reporting volume we also refit the model after collapsing each participant’s reporting to at most one report per cell-day, cell-week, or cell-year (fig. S17); the grid random intercepts remain highly correlated with the final fit (Pearson *r* between 0.85 and 0.95), and most top-ranked cells are retained under each collapse (11, 10 and 10 of 15 under the day-, week- and year-level collapses). These collapse refits probe volume but cannot substitute for corroboration: a cell whose observations all come from one participant reporting across several years survives even the year-level collapse, while the collapse thins the data enough to cost some corroborated cells their all-years credibility. Corroboration therefore enters the reliability standard directly, as a requirement of more than one participant, rather than through the collapse refits.

Combining these elements, we apply one reliability standard throughout: a grid cell’s elevated estimate is treated as reliable only if (i) its grid-cell spatial term is credibly above zero in the final model; (ii) it remains credibly above zero under both pseudoabsence re-seeds and under the effort floor; (iii) its validated observations come from at least two distinct participants and from at least two distinct years; and (iv) at least half of the cell’s area lies within the municipal boundary— the model draws on citizen scientist observations, sampling effort, and land cover only within the perimeter, so an estimate for a cell lying mostly outside rests on a small sliver of data. Cells failing any criterion are left without outline in fig. S13 and are mapped but not interpreted individually; cells containing neither observations nor pseudoabsences, whose estimates rest entirely on land cover and spatial smoothing, are marked separately. Two highly ranked cells that fail these criteria illustrate their purpose (table S3): one, in Sant Genís dels Agudells, rests on 102 observations from a single participant, and one on the Besòs boundary has most of its area outside the city.

#### Mosquito Alert Model

Using these datasets, we model reliable Mosquito Alert *Ae. albopictus* observations and pseudoabsences with a multilevel Bernoulli spatio-temporal regression. The outcomes are point-referenced (each report or pseudoabsence has an exact location and date), while the spatial and spatio-temporal random effects are defined over areal units—the 400 m hexagonal grid cells and the neighborhoods— to which each point is assigned. Pseudoabsences are generated in time and space in proportion to sampling effort, so the fitted model does not include a sampling-effort offset. We treat each observation *o* in grid cell *p*, neighborhood *b*, year *l*, and land cover type *q* as the realization of a Bernoulli random variable with mean *π_opblq_*, and model it as:

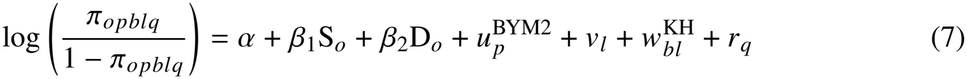

where S*_o_* is the (standardized) smart-trap temporal covariate, D*_o_* is the standardized distance from observation *o* to the nearest private green space, 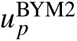 is a BYM2 spatial effect for the areal grid, *v_l_* is a citywide year effect (an exchangeable random intercept for each year), 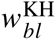 is a neighborhood-by-year interaction—a neighborhood-specific deviation from the citywide level of its year, smoothed across adjacent years and neighboring neighborhoods and shrunk toward zero (a Knorr-Held type IV interaction (*68*)), and *r_q_* is a land-cover random intercept, constrained to sum to zero across classes.

The year effect is estimated with the rest of the model but left out of nowcasted and forecasted predictions as well as the hindcasted predictions to which these are compared, as the trap-year intercepts of the BG trap model are (below). A year’s effect can be learned only from that year’s own reports, so for a season in progress it is poorly determined and is revised as the season goes on. Because it measures reports relative to the estimated sampling effort, it also moves with participation and with changes to the app (see supplementary text), so we do not use it to compare seasons.

### Conventional Entomological Surveillance

The conventional adult trap data was obtained from BG Sentinel (Biogents AG, Regensburg, Germany) traps baited with BG Lure placed across Barcelona municipality in 2018 (19 traps), 2020 (12 traps), 2021 (24 traps), 2022 (21 traps), 2023 (16 traps), 2024 (5 traps), and 2025 (8 traps), and checked during the mosquito season at intervals that ranged from one day to several weeks, typically about a week (in 2023 most deployments lasted a single day).

#### BG Trap Data

The data obtained from the BG traps correspond to the number of adult female *Ae. albopictus* captured in the traps over successive trapping periods (*69*). The traps are designed to attract host-seeking adult female mosquitoes by mimicking human cues through controlled air currents, visual stimuli, and, when used, chemical attractants, and they capture insects using a small suction fan (*2*). The counts are based on morphological identification in the lab under a microscope. In addition to the mosquito counts, we also recorded the number of days each trap was running between collections, which we refer to as trapping effort (analogous to the citizen science sampling effort). Although traps are typically installed for a one-week period, actual collection dates may vary due to holidays, limited access, or logistical constraints, making it essential to account for differences in trapping duration. Deployments much longer than a week are rare: 89% of the 2,079 collections lasted a week or less and only 13 exceeded three weeks. Empty traps are common: 32% of the collections caught no females, including 51 of the 54 collected between December and March. Collections whose field notes invalidate the sample (a fallen, unplugged or dismantled trap, a torn collection bag, a sample destroyed by ants or rain) are excluded: 83 of the 2,166 collections in the 2018–2025 workbooks (11 of them in 2018), together with two collections with corrupted effort records and two without dates.

#### Mosquito Alert Prediction Covariate

The BG trap model includes Mosquito Alert model predictions as a covariate, passing the spatial distribution inferred from citizen-science data into the trap-count model. This covariate is the Mosquito Alert model’s linear predictor (*η*), averaged across each trap deployment (the interval between setting a trap and collecting its catch) and entered as a covariate measured with error, so that uncertainty from the Mosquito Alert model is propagated into BG predictions.

#### BG Trap Model

The BG trap model is a multilevel zero-inflated negative-binomial regression with trap-year random intercepts and a constant shape (overdispersion) parameter. We treat the count from collection *r* of trap *s* in year *l* as zero with probability *π_r_* and otherwise as a draw from a negative-binomial distribution with mean *µ_rsl_* and shape *ϕ*:

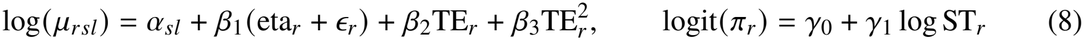

where *α_sl_* are trap-year random intercepts, eta*_r_* is the mean Mosquito Alert linear predictor at the trap location over the deployment, entered with measurement error 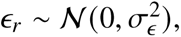 TE*_r_* is trapping effort in days, and ST*_r_* is the citywide smart-trap activity signal averaged over the deployment. The negative-binomial shape parameter *ϕ* is constant across observations. The zero-inflation term lets the model predict that traps catch nothing when citywide activity is very low, whatever the location: nearly all winter collections are empty (51 of 54), including those at sites with high predicted risk, and a negative binomial without this term predicted winter catches about twenty times too high. Because *π_r_* depends on the date and not on the location, the expected count factorizes as (1−*π_r_*) *µ_rsl_*, and the propagation of the Mosquito Alert model’s uncertainty described below is unaffected; the expected counts quoted throughout the article are (1 − *π*) *µ*, with the conditional effects of Fig. 5 evaluated at the average of the log signal.

#### ASPB Risk Zone Data

We also use the mosquito risk zones that the ASPB delineates ahead of each season, provided to us as a set of yearly shapefiles covering 2019–2026 (617 zones in total). Like many local public health agencies confronting vector mosquitoes, the ASPB starts each year by drawing a map of high-risk zones on which to focus its surveillance and control efforts. It defines these zones on the basis of information from the preceding year, including entomological information from its own field surveillance and inspections, complaints received directly from residents, observations transmitted through Mosquito Alert, epidemiological and arbovirus surveillance, and the presence of vulnerable populations and sensitive sites (for example, hospitals and low-income areas). Its approach is largely qualitative, and its delineation of the zones reflects its experts’ assessments of potential disease-transmission risk arising from the confluence of human and mosquito activity, rather than mosquito abundance alone. These zones enter none of our models; we use them only as an external point of comparison for the models’ risk surfaces (fig. S12).

### Descriptive Statistics and Correlations

Direct comparison of the raw data from each source is made difficult by the varying time scale and period involved. The BG trap deployments ranged from 1 to 41 days and do not completely overlap (due to the logistical constraints of checking traps spread across the city). In contrast, each Mosquito Alert report and smart-trap detection is associated with a precise date and time. To make meaningful comparisons at daily scales for example, each BG collection’s count is first spread evenly over the days of its deployment (this affects only the raw-data comparisons in Results; the models use the collection-level counts and deployment lengths directly), and the resulting daily counts are then averaged over the traps operating in Barcelona on each day (females per trap-day). Smart-trap catches are likewise expressed per operating trap-day, a device counting as operating on any day on which it reported.

#### Coverage Added by Mosquito Alert and Smart Traps Relative to BG Traps

The three surveillance streams differ markedly in how much of Barcelona they reach. Table S5 summarizes, for each source, the share of the city’s 10 districts, 73 neighborhoods, 1,068 census sections, and 22 Urban Atlas land-cover classes touched by at least one of its unique observation locations. Mosquito Alert is by far the most extensive: even restricting to confirmed *Ae. albopictus* presence observations, it reaches all districts, 90% of neighborhoods, and more census sections and land-cover types than the BG or smart-trap networks; adding the sampling-effort–weighted pseudoabsences that enter the fitted model extends this to essentially the whole city (94% of census sections and all 22 land-cover classes). The BG-trap network, though spatially targeted, covers 47% of neighborhoods and 4% of census sections, and the smart-trap network covers less still.

Beyond simple presence in each administrative unit, the surveillance streams also differ in the range of habitat and weather conditions they sample. Fig. S3 and table S6 compare the land-cover composition of Mosquito Alert presence locations and BG trap locations, harmonized to the shared 3-digit Urban Atlas groups (both sources’ 5-digit classes are collapsed to their first three digits, and counts are of unique locations rather than repeated observations). Fig. S18 and table S7 compare their empirical support over distance to private green space and the smart-trap weather covariates. Mosquito Alert presences extend conventional trapping most clearly in habitat space—lying closer to private green space than the BG trap sites (median distance 15 m against 46 m)—while all three sources sample broadly overlapping weather conditions.

### Model estimation and comparison

The smart-trap and Mosquito Alert models are estimated with *INLA 24.12.11* (*70*), and the BG trap model is estimated with Hamiltonian Monte Carlo (No-U-Turn Sampler) using *brms 2.22.0* (*71, 72*) and *cmdstanr 0.8.1* with *CmdStan 2.36.0* (*73*) in *R 4.5.2* (*74*). We estimate the BG trap model with Hamiltonian Monte Carlo rather than INLA because its measurement-error term treats each observation’s Mosquito Alert covariate as an uncertain quantity whose true value is itself estimated— a structure that *brms* (and the Stan sampler behind it) expresses directly but that does not fit naturally into INLA’s framework. The BG trap model is sampled with four chains of 4,000 iterations each; every quoted parameter has *R̂* ≤ 1.009 and a bulk effective sample size of at least 421 (above the 400 we had set in advance), and there are no divergent transitions. We use weakly informative priors for population effects and penalized-complexity priors for INLA random-effect components (see supplementary text).

Model specifications were chosen on theoretical grounds and checked against alternatives with leave-one-out and leave-future-out evaluations (*75, 76*). Leave-one-out comparisons use Pareto-smoothed importance sampling, with exact refits for observations whose Pareto diagnostic indicates unreliable importance weights; the resulting comparison of BG-model specifications is shown in table S1. Two results of that comparison deserve mention. First, the zero-inflation term is essential: adding it to a specification that otherwise plugs in the Mosquito Alert probability as a fixed covariate raises the expected log predictive density by 100 (standard error 16), and the local Mosquito Alert probability then outperforms both the citywide smart-trap signal and an off-season flag as the count model’s predictor. Second, the plug-in form scores 44 ELPD higher out of sample than the final model (3.6 standard errors): the measurement-error term, which carries the Mosquito Alert model’s uncertainty into the count model, costs predictive accuracy on the training traps. We keep the measurement-error form because propagating that uncertainty is what the trap-count predictions and their intervals are for, and we report the difference rather than select on it. Because surveillance data accumulate over time, we also evaluate how the models generalize to a year they were not fit on, with leave-future-out cross-validation: for each test year, the models are refit using only earlier years and scored on the held-out year’s observations. The Mosquito Alert model separates the held-out presences from pseudoabsences with an AUC of 0.72 to 0.91 (held-out years 2021 through 2025) and predicts better than the training prevalence in each of them. For the BG trap model, the 90% prediction intervals cover 0.79, 0.94, and 0.73 of the collections of the held-out years 2021, 2023, and 2025, and the rank correlation between predicted and observed catches is 0.19, 0.34, and 0.37; the 2021 fold rests on two earlier years of collections and half a season of smart-trap record.

The Mosquito Alert model gives each grid cell a single spatial effect that is constant over the study period and lets the spatial pattern vary from year to year only at the neighborhood scale, because annual patterns at the cell scale cannot be resolved from roughly 1,200 presences (see supplementary text). Refitting the model separately to the early (2018–2021) and late (2022–2025) years gives no sign that the cell-scale pattern changed by more than estimation noise would produce (fig. S19), and the neighborhood-by-year interaction changes credibly in no more neighborhoods than chance would flag (see supplementary text).

### Prediction Surfaces and Maps

All maps and time series of predicted values are built from a uniform lattice of 254,423 prediction points drawn across the municipality at 20 m intervals, with each point carrying its Urban Atlas land-cover class, distance to the nearest private green space, and the identifiers of the hexagonal grid cell and neighborhood containing it. Citywide daily series average the predictions over a random sample of 20,000 of these points per day; at this sample size the subsampling error is negligible relative to the posterior uncertainty. Predictions are made by reconstructing the Mosquito Alert model’s linear predictor for each point and day from joint posterior samples—including the spatial, temporal, and land-cover random effects—so that posterior uncertainty and the correlations among model components are propagated. Where predictions are aggregated—across the points of a neighborhood or of the whole city, or across the days of a year—we compute the aggregate separately within each posterior draw and then summarize across draws, rather than averaging already-summarized point predictions; this keeps the uncertainty that the random effects share across points. Predicted BG-trap counts are obtained by passing these point-day predictions through the fitted BG trap model at a fixed reference trapping effort, yielding the expected number of females captured over 24 hours by a trap placed at that location. Because the count model is log-linear in the Mosquito Alert predictor and the lattice extends far beyond the values seen at trap sites, the predictor is held within the 1st to 99th percentile of its values at the trap sites when predicting (not when fitting). This caps expected counts at about 23 females per trap-day (posterior mean; 90% interval 15 to 33), a rate that 3 of 2,079 collections exceeded (maximum 29); where the cap binds, predicted counts are lower bounds. It binds on 0.9 to 2.0% of point-days in each year and on 4 to 14% of points in each year’s peak week; in the top 1% of cells, 59 to 72% of the June–October posterior draws exceed it, depending on the year. Posterior predictive checks against the traps show why the cap is needed and what it does not fix: at the training rows the fit is right in every quintile of the predictor once the trap-year intercepts are included (predicted over observed 0.96 to 1.24), but at the population level, which is what the maps show, it under-predicts the three lowest quintiles of the predictor by a factor of three to six and over-predicts the top quintile by 1.9. The single slope is steeper than the differences between places warrant, so the count maps exaggerate spatial contrast in both directions (see supplementary text); calibration against the observed catches by year ranges from 0.24 (2024) to 1.86 (2018), with 0.80 overall, the year-to-year level of the catches being held by the trap-year intercepts, which no prediction uses.

Using the standard deviations of these predicted counts (combining the posterior predictive distributions across days within each draw), we also map the signal-to-noise ratio of the predictions— the posterior mean divided by its standard deviation—in fig. S20. For selected areas we increase the lattice resolution to 5 m (fig. S4), using per-neighborhood 5 m lattices with the same covariates and prediction machinery; at this resolution the surface combines the model’s 400 m spatial field with covariate-driven detail resolved at 5 m. The nominal lattice spacing should not be read as the model’s effective resolution: the information content of these surfaces is bounded by the resolution of the underlying covariates—principally the Urban Atlas land-cover polygons (minimum mapping unit 0.25 ha for urban classes) and the NDVI-derived private green spaces—and by the 400 m grid of the spatial field. Refining the lattice beyond the covariate resolution sharpens the geometry of class boundaries but adds no new information.

The early-season stability of the model-identified high-risk zones (fig. S11) is assessed by refitting the Mosquito Alert model at successive within-season dates—before the season begins (using only prior years’ data), in early June, and near the September peak—for each year from 2020 through 2025, identifying the top decile of grid cells by predicted presence at each refit, and measuring the overlap of the early-season sets with the set identified at the seasonal peak.

Because no year-specific term enters a prediction, the predicted seasons differ in size only through the weather. The two retrospective series (Fig. 7 and fig. S5) also carry each year’s level as the BG catches support it, and no other output does (see supplementary text).

### Season Timing

For statements about season timing, a year’s season is defined on the citywide expected-catch curve of the full model chain (all three models fit on all data and driven by observed weather, averaged over the 20 m lattice: the series of fig. S5), smoothed with a 28-day moving average, as the longest run of days above a threshold set 10% of the way from the year’s off-season floor to its peak, merging gaps shorter than two weeks; this ignores brief warm spells in late winter and short mid-season dips. For the season in progress the floor and peak are those observed to date. The dates depend on the threshold: at 10, 15, 20, 25 and 33% of the floor-to-peak range the starts of the complete years move by five to seven weeks. The smart traps’ own catches (the observed daily catch per operating trap-hour), smoothed and thresholded by the same rule, cross their threshold on 12 April 2026, earlier than in any other year of their record (between 12 May and 11 June in 2021 through 2025). Because the rule is scale-free, it applies to the catch rate and to the expected catch alike, and a year’s level (see supplementary text), which multiplies its whole curve, leaves its dates unchanged.

### Forecasts and Their Evaluation

The forecasts of Figs. 8, 9, and fig. S7 are driven by the seasonal weather forecasts of the European Centre for Medium-Range Weather Forecasts (ECMWF SEAS5) (*77*), issued at the start of each month as an ensemble of 51 members. We use the first 180 days of each forecast, averaged over a box of four one-degree cells around the city, without bias correction. Temperature is interpolated to hourly values from each member’s six-hourly temperatures and daily minimum and maximum with a shape-preserving spline, placing the extremes at the hours at which they typically occur in that month of the observed record; dewpoint temperature and wind speed are held at the member’s daily means. For each season from 2021 onward (the smart-trap record begins on 16 July 2020) and each issue date, the smart-trap, Mosquito Alert and BG trap models are refit on the records dated before the issue date, so that each rests only on what was known at the time; as in the final models, their year-specific terms are left out of every prediction. Each ensemble member’s weather is passed through the refit smart-trap model, the resulting daily citywide signals are averaged over the 51 members, and the refit Mosquito Alert and BG trap models convert that signal into expected catches at 150 representative lattice points. The best estimate is computed at the same points from the models fit on all data and the weather that occurred, without a year level, and the refit models are also driven by the weather that occurred, which isolates the contribution of the weather forecast. We also drive the all-data models by the seasonal forecast, and pair the refit smart-trap and Mosquito Alert models with the all-data BG trap model.

Forecast magnitude is the mean expected catch over the 180 days forecast (or to 30 November, or, for the season in progress, to the last day of the best estimate), as a ratio to the best estimate, and the start of the season in a forecast is found with the season rule above; the scoring of season timing and the benchmark shown in fig. S8 and table S2 are described in the supplementary text. Presence forecasts built in the same way from the smart-trap and Mosquito Alert models, at the start of each month from January to September and with all 51 ensemble members, are scored against each year’s observations as described with fig. S9. The outlooks for the season in progress (Fig. 9) are built in the same way from the forecasts issued at the start of May, July and September 2026 and drawn as the legend describes.

## Acknowledgments

We are grateful to the more than 107,000 citizen scientists who have contributed reports worldwide through the Mosquito Alert system to date, and to all of the members of the Mosquito Alert team who have created the system, continuously improved it, and kept it running. We are also grateful to the Barcelona Public Health Agency (ASPB), the Barcelona City Council, the Association *Germanetes Jardins d’Emma*, and the *Teresa Pàmies* Secondary School for their collaboration in making this research possible, including by hosting mosquito traps on their premises, and to Dr. Shannon L. LaDeau at the Cary Institute of Ecosystem Studies for her valuable feedback on the models presented here.

## Author contributions

J.R.B.P.: Conceptualization, Data curation, Formal analysis, Funding acquisition, Investigation, Methodology, Project administration, Resources, Software, Supervision, Validation, Visualization, Writing – original draft, Writing – review & editing; R.E.: Data curation, Formal analysis, Investigation, Methodology, Validation, Writing – review & editing; I.S.C.: Data curation, Formal analysis, Investigation, Methodology, Validation, Writing – review & editing; T.M.: Investigation, Methodology, Validation, Writing – review & editing; J.E.: Data curation, Investigation, Methodology, Resources, Software, Validation, Writing – review & editing; A.M.: Formal analysis, Investigation, Validation, Writing – review & editing; I.M.: Investigation, Writing – review & editing; F.B.: Conceptualization, Data curation, Formal analysis, Funding acquisition, Investigation, Methodology, Project administration, Resources, Software, Supervision, Validation, Visualization, Writing – original draft, Writing – review & editing.

## Use of artificial intelligence

Several large language models (Anthropic’s Claude Fable 5, 5.1, and 5.2, and Opus 4.8, 5, and 5.5) were used, under the direction and supervision of the authors, to assist in writing and reviewing code for the data preparation and modeling pipeline, in performing verification checks on data processing steps, and in drafting and editing portions of the manuscript text. All analyses, results, and conclusions were specified, reviewed, and verified by the authors, who take full responsibility for the content of this article.

## Data and materials availability

All of the Mosquito Alert data used in this article is available in open access repositories hosted on Zenodo. The Mosquito Alert *Ae. albopictus* observations used in the models are available at https://doi.org/10.5281/zenodo.24568484. The Mosquito Alert sampling effort data (version v2026.12.03) is available at https://doi.org/10.5281/zenodo.24769323. We have also made the BG trap data available at https://doi.org/10.5281/zenodo.24568626. (We have not, however, released the exact locations of the BG traps because some of them were hosted in private spaces.) We have made a snapshot of the smart trap data used in this study available at https://doi.org/10.5281/zenodo.24568716. The risk zones delineated by the ASPB for 2019–2026 are available at https://doi.org/10.5281/zenodo.24568691.

The weather data relied on here are the ERA5-Land hourly reanalysis (*54*) and the ECMWF SEAS5 seasonal forecasts (*77*), both retrieved from the Copernicus Climate Data Store (https: //cds.climate.copernicus.eu/). Income and population data are available from the INE’s *Atlas de distribución de renta de los hogares* (*59*). Census section geographic data is available from the INE’s Digital Cartography Files (*78*). The open code described below includes functions to merge all of these datasets.

The ASPB data on private green spaces is derived from orthophoto-based NDVI data available through the Barcelona Open Data Portal (*65*). That dataset has been cropped by the city using a shapefile of private spaces that we do not have permission to make public.

The maps in this article were produced by the authors in R using *ggplot2* and *tmap*, with administrative boundary polygons from the Ajuntament de Barcelona’s open cartography and the INE’s Digital Cartography Files (*78*), land-cover polygons from the Copernicus Urban Atlas, and, in Fig. 10, satellite basemap imagery from Esri World Imagery.

All code necessary for replicating this analysis is available on GitHub at https://github.com/ Mosquito-Alert/nowcasting-urban-mosquitoes-replication and archived on Zenodo at https://doi.org/10.5281/zenodo.24609858.

## Supplementary Materials

## Supplementary Text

### Alternative Specifications and Robustness Checks

The model specifications presented in the main text were selected against a range of alternatives. For the Mosquito Alert model, an alternative specification estimates a separate, unstructured random intercept for each grid cell in each year rather than a time-constant spatial field: under that specification, credibly positive intercepts occur in every modeled year but mostly not in the same locations from one year to the next: of the 93 cells with a credibly positive intercept in some year, 81 have one in a single year. With roughly 1,200 presences spread over nine years and 845 cells, most cell-years contain zero or one observations, so a cell-by-year effect comes out positive essentially wherever an observation happened to fall that year. Sparse data would produce this pattern whether or not risk actually varies between cells, and at this scale we cannot tell the two apart. The final model instead holds each grid cell’s spatial effect constant over time and allows only neighborhood-level departures from year to year. When the model is fitted separately to the early and the late years, the two halves agree as well as two interleaved sets of years do (see *Stability of the Spatial Pattern Over Time*, below), so there is no change over time for a cell-by-year term to capture. (A cell-by-year interaction does improve in-sample fit statistics, but it adds more than two parameters for every observation.) An earlier specification of the Mosquito Alert model included an interaction between the smart-trap signal and distance to green space, but this was dropped after proving unnecessary.

Because a release of the Mosquito Alert app that changes how background positions are recorded can shift reports per unit of estimated effort within a season, which the year effect absorbs only as that season’s average, we also refit the Mosquito Alert model with an intercept for each period between app releases, which we left out of every prediction like the year effect. The fit improved (WAIC lower by 36, standard error 11), and the improvement lies within 2025, the first of the two seasons in which such a release fell during the mosquito season (the fit to the second, 2026, did not improve), but the maps did not change: in every year the hexagon predictions rank as before (Spearman correlation 0.99 or more), and 94 to 100% of each year’s top decile of hexagons is retained.

For the BG trap model, table S1 compares the final specification with six alternatives, all with quadratic trapping effort and trap-year random intercepts. Two remove a component: a negative binomial without the zero-inflation term, and a specification with trapping effort only. Three keep the zero-inflation term but change what enters the count part: the Mosquito Alert probability plugged in as a fixed covariate rather than measured with error; the citywide smart-trap signal in place of the local Mosquito Alert probability; and a simple off-season indicator in place of the Mosquito Alert probability (a flag for days on which no Mosquito Alert observation had been received citywide in the preceding seven days, which fall mostly in winter). The sixth lets the negative-binomial dispersion depend on the Mosquito Alert probability. The zero-inflation term is essential (100 ELPD on the plug-in form); the off-season flag fits far worse than the Mosquito Alert probability (−81 ELPD), and a dispersion that varies with the predictor does not improve the plug-in form (−2.6 ELPD, 1.8 standard errors) and is not adopted. We also fitted hurdle forms, in which one part decides whether a trap catches anything and a truncated count part how many: with the same predictors in both parts, a hurdle scored within two standard errors of the zero-inflated form (28 ELPD higher, standard error 16) while using many more effective parameters (185 against 106). We kept the zero-inflated form because its zero part better describes the empty winter traps (deployments during which there was nothing to catch, whatever the local risk).

A further check separates the Mosquito Alert predictor into its temporal part (the citywide smart-trap signal) and its spatial part (land cover, distance to private green space, and the grid-cell and neighborhood effects) and enters the two as separate covariates. Catches follow the temporal part one for one (slope on the log citywide signal 1.00, standard deviation 0.03) and show no detectable relationship with the spatial part (−0.06 per logit, standard deviation 0.12); without any zero-inflation term, this split model scores as well out of sample as the zero-inflated plug-in form (3 ELPD higher, standard error 15). Between the most and least favorable of the 61 trap sites, the traps support a catch ratio of 0.8 (90% interval 0.3 to 2.0), where the single-slope model implies 38 (27 to 53). The final model keeps one predictor so that the Mosquito Alert model’s uncertainty is propagated through a single measurement-error term (see Results). The robustness of the grid-cell intercepts to individual reporters’ behavior is described in Materials and Methods (*Grid-Cell Intercepts: Credibility, Corroboration, and Robustness*).

The fitted effect of trapping effort (Fig. 5B) rises with the length of the deployment and peaks at about 28 days before declining. Because only 13 collections exceeded three weeks, the declining segment rests on a handful of observations and should be interpreted cautiously. If real, the decline more likely reflects degradation of the captured sample over long deployments (for example, predation or decay inside the trap) than any loss of trap function. Excluding these 13 collections moves the fitted peak to about 18 days (90% interval 16 to 22, the upper end lying just past the remaining deployments, which stop at 21 days, against 26 to 32 with them) and steepens the slope on the Mosquito Alert predictor (1.57 against 1.16), which raises the expected count at a presence probability of 50% from 30 to about 50: the curve remains unimodal, but the position of its peak and the upper end of the response rest on a handful of long deployments.

### Prior Distributions

In the smart-trap and Mosquito Alert models, which are fit with INLA, the standard deviation of every smooth and random effect has a penalized-complexity (PC) prior (*55*). A PC prior is defined relative to a base model, the simpler model to which a component reduces when its standard deviation *σ* is zero, and penalizes departures from that model at a constant rate; for the standard deviation of a Gaussian component this gives an exponential prior on *σ*. We set its rate through the tail probability *P*(*σ >* 1) = 0.01, which puts the prior median of *σ* at 0.15 and its 95th percentile at 0.65 (on the log scale in the smart-trap model and on the logit scale in the Mosquito Alert model). The base models are a linear effect for the temperature smooth (a second-order random walk leaves a straight line unpenalized); no effect for the cyclic smooths over zeitgeber hour and week of year; no differences among traps, among a trap’s years, among land-cover classes or among years for the exchangeable intercepts; no spatial effect for the BYM2 term; and no interaction for the neighborhood-by-year term. The structure matrices of the random walks, of the BYM2 term and of the two factors of the interaction are scaled so that the geometric mean of their marginal variances is one (*79*); *σ* is then the typical marginal standard deviation of a component’s departure from its base model, and the same prior means the same thing for every component. The mixing parameter *ϕ* of the BYM2 term (the share of its variance that is spatially structured) has the PC prior of Riebler *et al.* (*38*) with *P*(*ϕ <* 0.5) = 0.5; its base model is *ϕ* = 0, a spatially unstructured effect. The size parameter of the smart-trap model’s negative-binomial likelihood has INLA’s default prior, a PC prior whose base model is the Poisson distribution. Linear coefficients, all of them on standardized covariates, have independent Gaussian priors with mean zero and precision 0.001, and the intercepts have flat priors (INLA’s defaults).

The BG trap model, fit with *brms*, has a Student-*t* prior with 3 degrees of freedom and scale 2.5 on its intercept; Gaussian priors with mean zero and standard deviation 0.7 on the coefficients of the count part (the Mosquito Alert predictor and the two trapping-effort terms) and on the mean of the latent Mosquito Alert predictor, with a half-Gaussian prior of the same scale on that predictor’s standard deviation; an exponential prior with rate 2 on the standard deviation of the trap-year intercepts; a Gaussian prior with mean log 2 and standard deviation 0.5 on the logarithm of the negative-binomial shape; and, in the zero-inflation part, a Gaussian prior with mean zero and standard deviation 1.5 on the coefficient of the smart-trap signal and the software’s default logistic prior on the intercept.

### Stability of the Spatial Pattern Over Time

The Mosquito Alert model gives each grid cell a single spatial effect that is constant over the study period. The model therefore cannot itself show whether the spatial pattern changed over time: it assumes that it did not. (We ruled out letting every cell vary from year to year, as explained above in *Alternative Specifications and Robustness Checks*.) To test the assumption, we refit the model separately to the first (2018–2021) and second (2022–2025) halves of the eight complete years and compared the two independently estimated sets of grid-cell effects, using the Spearman correlation across cells and, among the cells credibly elevated in one half, the share that have a positive effect in the other. Because fits to four years of data are noisy, two fits would not agree perfectly even if the underlying pattern were identical. To learn how much agreement to expect, we also divided the years into odd and even years: these two halves likewise share no observations, but both span the whole period, so any disagreement between them is estimation noise. The early and late halves agree with each other about as well as the odd and even halves do (Spearman correlation 0.26 versus 0.17; of the cells credibly elevated in one half, 74–76% versus 75–77% have positive effects in the other; fig. S19). The correlations are low in absolute terms because they are computed between two noisy four-year estimates over all 845 cells, most of which have effects near zero; the comparison with the odd and even halves is what carries the argument. We therefore find no sign that the spatial pattern changed between the early and the late years by more than estimation noise would produce. This check concerns drift between early and late years, not fluctuations from one year to the next; the year-to-year question is addressed more directly by the risk-zone progression analysis in Results, in which models fit to prior years alone identify most of each year’s peak-season high-risk zones. At the neighborhood scale, where the model does allow change over time, we summarize the neighborhood×year interaction in two ways from 1,000 joint posterior draws. For each neighborhood we take the difference between its mean interaction effect over 2022–2025 and over 2018–2021, relative to the citywide mean of those differences; 7 of the 73 neighborhoods have a 90% interval excluding zero, no more than the roughly 7 (10% of 73) that 90% intervals would flag by chance, and the median absolute change is 0.31 on the logit scale. For the pair of neighborhoods discussed in Results, the contrast [Sarrià − la Prosperitat] in 2025 minus the same contrast in 2018 is −2.5 on the logit scale (90% interval −4.6 to −0.64), with posterior probability 0.98 of a change in that direction; the intervals of the other two pairs among the three neighborhoods shown include zero. The ranks of the three neighborhoods’ June–October mean expected counts in 2024 and 2025 are the same whether or not the prediction cap described in Materials and Methods (*Prediction Surfaces and Maps*) is applied.

### Year Levels of the Retrospective Series

Because no year-specific term enters a prediction, the predicted seasons differ in size only through the weather. In the two retrospective series (Fig. 7 and fig. S5) we add each year’s level as the BG catches support it. In the BG trap model that level lies within the trap-year intercepts, mixed with the levels of the particular traps that ran in each year: 36 of the 61 traps ran in a single year, among them all 19 of 2018, and only 5 and 8 traps ran in 2024 and 2025. To separate the two we refit the BG trap model with a random effect for the year and one for the trap beside its trap-year intercepts (standard deviations 0.52 between years, 1.34 between traps, and 0.41 for what remains of the trap-years). The added terms leave the model’s other parameters where they were (slope on the Mosquito Alert predictor 1.14 against 1.16, and every other parameter within about 0.2 posterior standard deviations), apart from the intercept, which now refers to a typical trap in a typical year rather than to a typical trap-year and is 0.136 higher (1.483, with a posterior standard deviation of 0.286, against 1.347), the two years with the most collections being the lowest. Every prediction therefore remains that of the model without these terms, and each retrospective series is that prediction multiplied by the exponential of its year’s effect, the half-width of its 90% band being combined on the log scale with that of the year effect (assuming independence); the year effects thus place the years relative to one another, on the level of the other predictions. On the log scale they are −0.62 (posterior standard deviation 0.37) for 2018, +0.13 (0.27) for 2020, −0.29 (0.25) for 2021, +0.28 (0.25) for 2022, −0.27 (0.27) for 2023, +0.34 (0.39) for 2024, and +0.56 (0.32) for 2025. For 2019 and 2026, which have no BG collections, the series stays at the level of a typical year, with the uncertainty of a new year’s effect. The prediction limit applies before the year’s level. Nowcasts, forecasts, maps and risk zones carry no year level: it cannot be known while a season is in progress, and because it multiplies every location alike it changes neither the ranking of places nor the season dates.

### Scoring of Forecast Timing and the Benchmark

The start, peak and end of the season in each forecast are scored against the best estimate (fig. S8 and table S2). The season rule of Materials and Methods (*Season Timing*) is applied to the best estimate at the forecasts’ 150 points and to each forecast’s own year: the best estimate before the issue date, rescaled to the refit models’ level over the fortnight after it (where both run under the same weather), followed by the forecast and its continuation to 30 November on the average seasonal course of the refit smart-trap model’s signal, with the threshold set from that curve’s own floor and peak, so that an error in level cannot register as an error in timing. The peak is the day of the maximum of the smoothed curve. A forecast is scored only for events that it precedes and that fall within its 180 days. As a benchmark, each quantity, the magnitude included, is also predicted by its median over the seasons before the forecast year (from 2018, taken from their best estimates, that is, from the same final models that give the best estimate of the forecast year).

## Supplementary Figures

**Figure S1:**
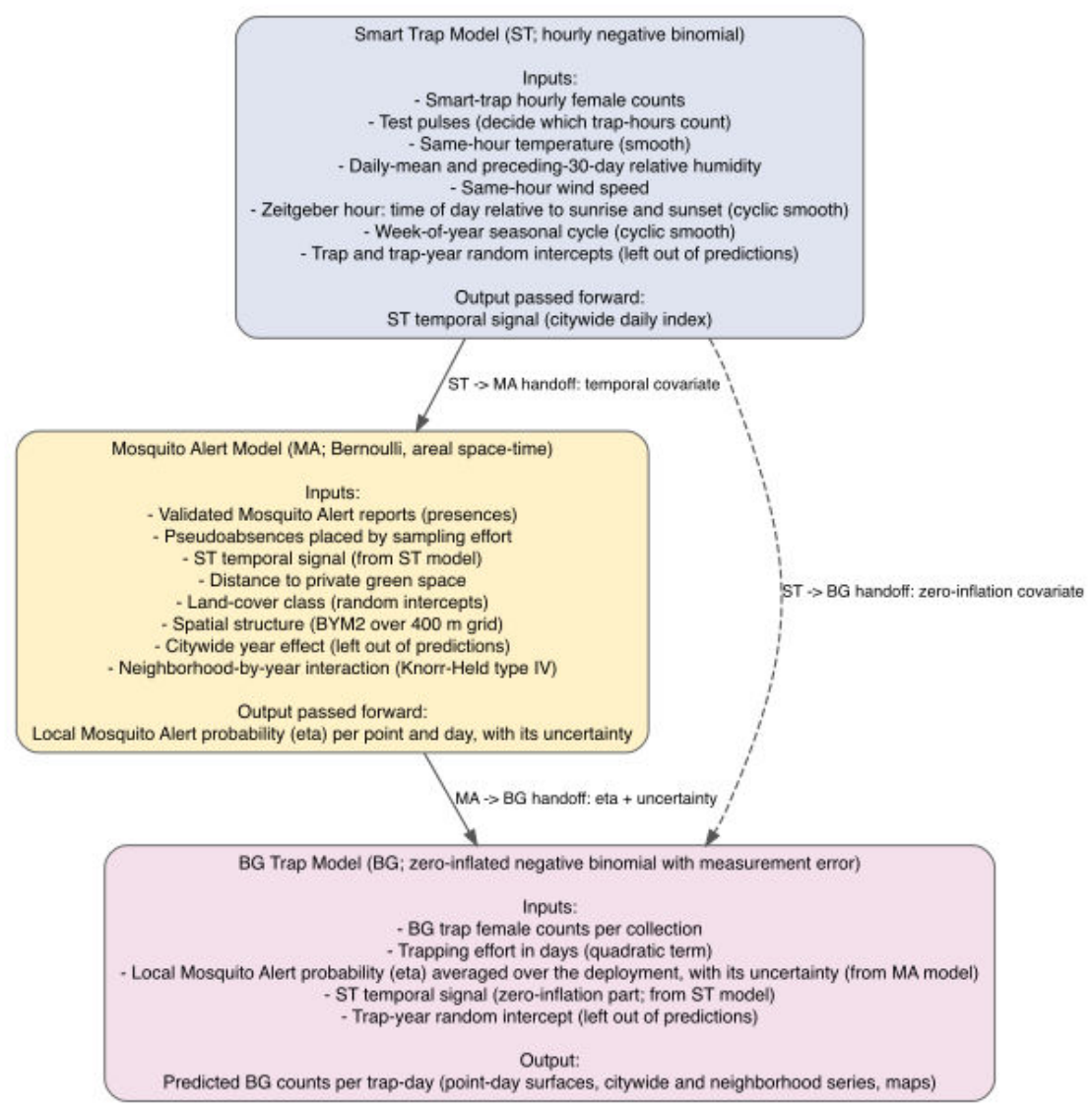
Schematic diagram of the ST→MA→BG modeling pipeline. The diagram shows the variables entering each model and the three cross-model handoffs: the smart-trap temporal signal passed to the Mosquito Alert model and, as the zero-inflation covariate, to the BG trap model; and the local Mosquito Alert probability (*η*) with its associated uncertainty passed to the BG trap model.

**Figure S2:**
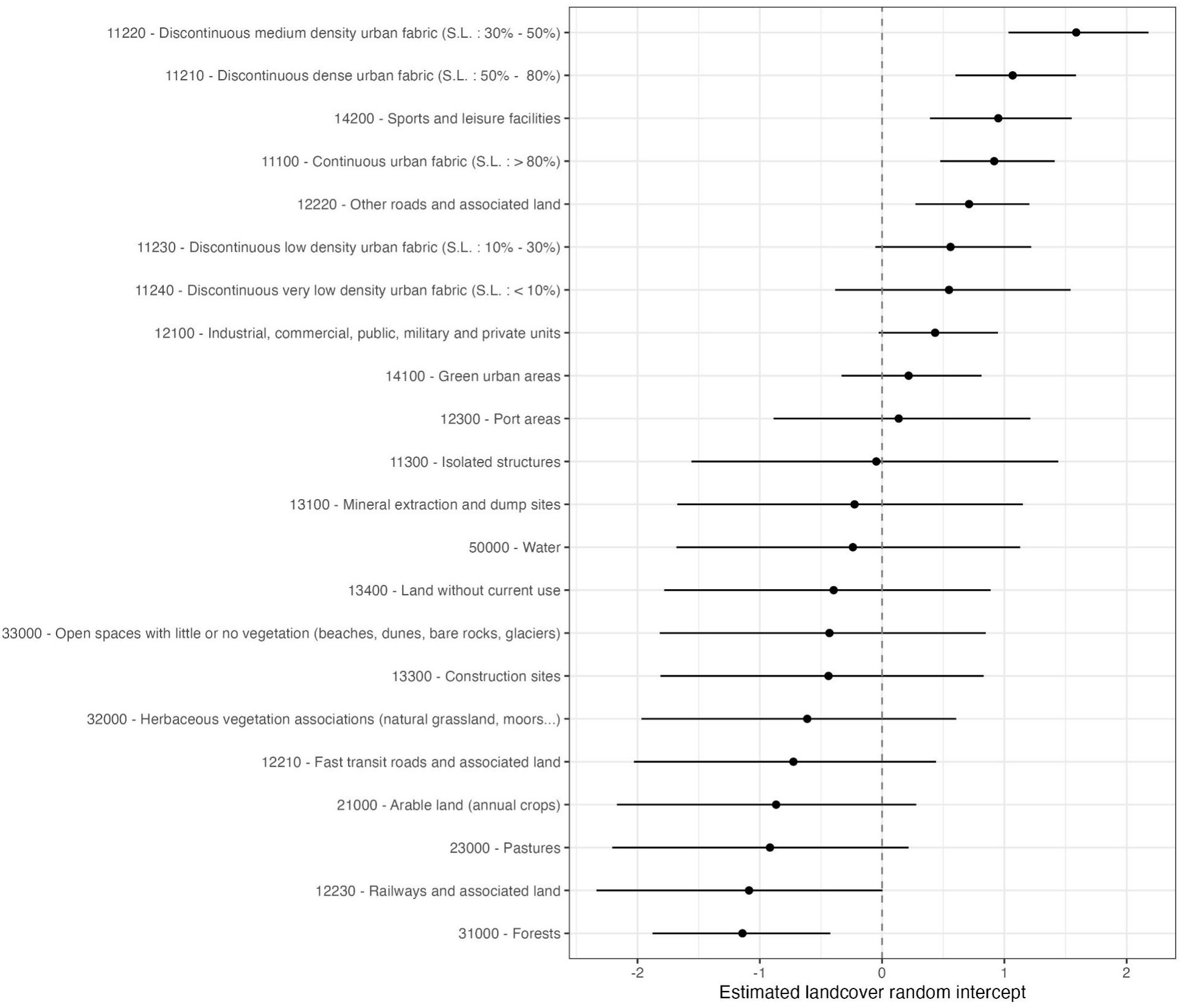
Random intercepts for land cover types estimated in the Mosquito Alert model. Dots indicate mean of posterior distribution; bars indicate 90% credible interval.

**Figure S3:**
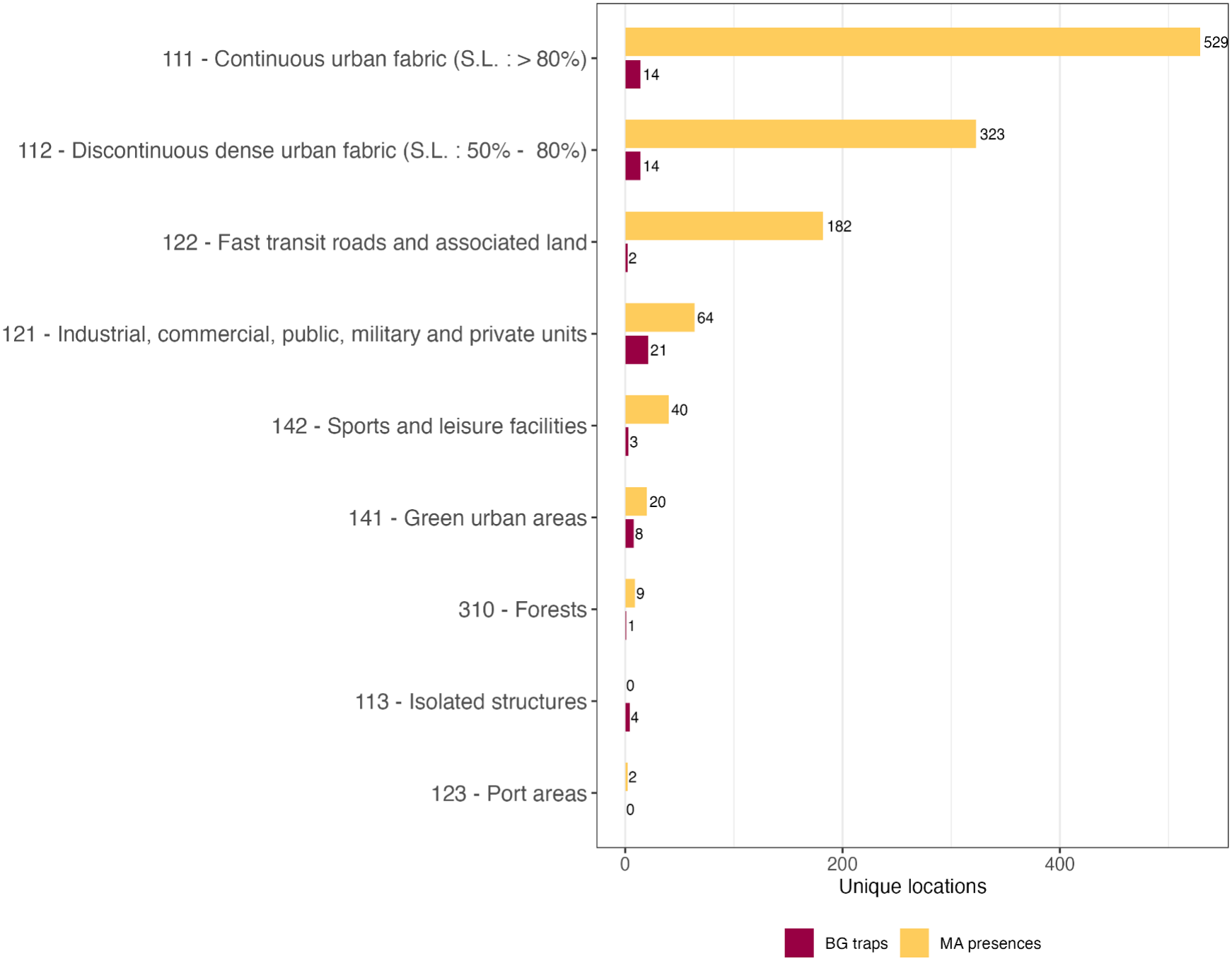
Land-cover coverage in the production training data, harmonized to 3-digit Urban Atlas groups. Bars show unique locations by source: unique Mosquito Alert presence-report locations (MA presences) in yellow; unique BG-Sentinel adult mosquito trap locations (BG traps) in red.

**Figure S4:**
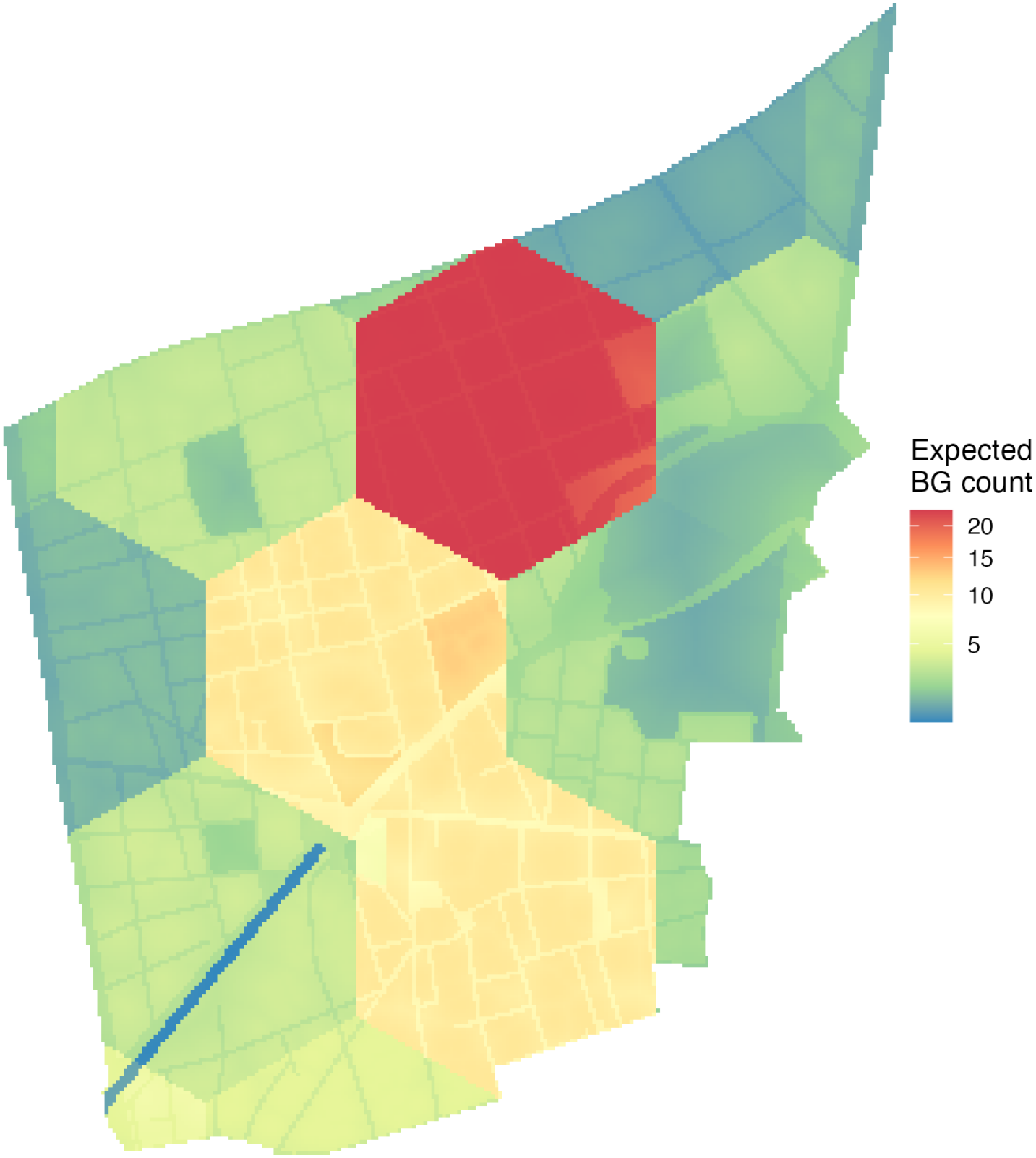
Expected BG-Sentinel adult mosquito trap (BG-trap) counts of female *Ae. albopictus* at 5 m resolution across the Sants neighborhood on 26 September 2025. The counts are from the BG-trap model based on the signals passed to it from the integrated smart-trap and Mosquito Alert models. Color shows the posterior median expected count on a square-root scale to improve visualization. The visible ∼400 m blocks are the model’s structured spatial field (the BYM2 hexagonal grid); the finer texture within them reflects covariate-driven variation—land cover and distance to private green space—resolved at 5 m. Expected counts range from about 0.6 to 23 across the neighborhood, and nearly half of the 5 m surface is credibly different from the neighborhood mean. As for all count surfaces, the spatial contrasts are those of the Mosquito Alert model expressed in trap-count units.

**Figure S5:**
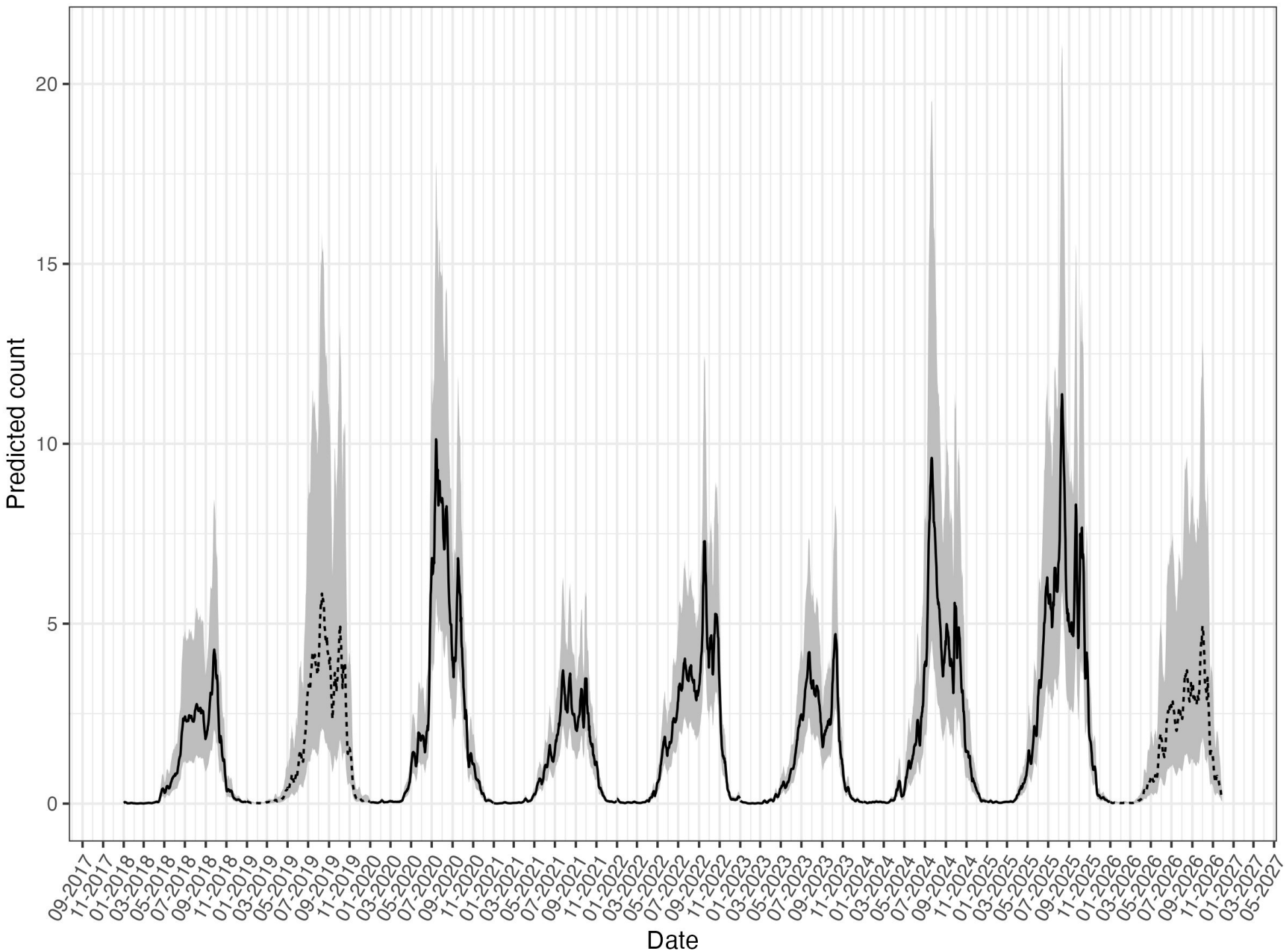
Expected 24-hour BG-Sentinel adult mosquito trap counts of female *Ae. albopictus* in Barcelona during 2018–2026. Counts are estimated on a 20 m lattice and averaged across the city in a 7-day rolling window. The posterior median is shown in black with its 90% credible interval in the grey ribbon. Each year’s series is the prediction multiplied by that year’s level as the BG catches support it (see supplementary text); the line is dashed in 2019 and 2026, which have no BG collections and are drawn at the level of a typical year, with a correspondingly wider ribbon. Note the peaks of about 3.7 (2021) to 11.4 (2025) females per trap-day (lower bounds, because predicted counts level off where the Mosquito Alert predictor reaches the edge of its range at the trap sites), the bimodal shape of several seasons, and the off-season floor close to zero (expected catches of 0.03 to 0.07 females per trap-day between December and March), which the zero-inflation term of the count model produces. The 2026 series runs through 28 November.

**Figure S6:**
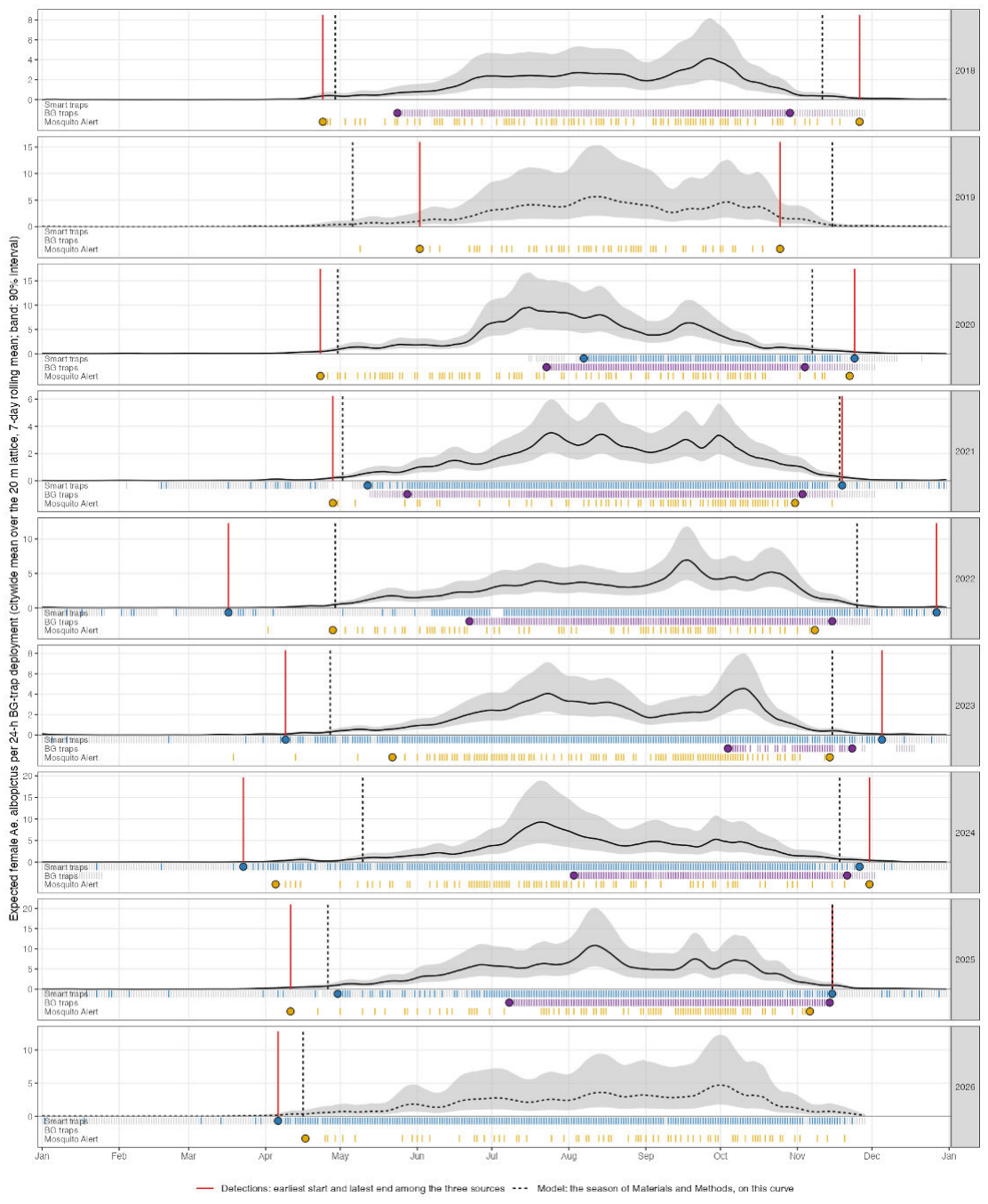
Empirical detections of *Ae. albopictus* by each surveillance source against the modeled citywide expected catch, by year. The line is the citywide mean expected catch of a BG-Sentinel adult mosquito trap (BG trap) over 24 hours on the 20 m lattice (the series of fig. S5, dashed in the two years without BG collections), as a 7-day rolling mean with its 90% credible interval shaded; vertical scales differ between years to improve visualization. Below the zero line, one row per source marks the days on which it detected the species: a female recorded by any smart trap (blue), a BG-trap deployment covering the day that caught a female (violet, darker where a larger share of that day’s deployments were positive), and a validated Mosquito Alert report (yellow); grey ticks mark days on which smart traps or BG traps were operating. Dots mark each source’s own season, from the first to the last detection day with at least 7 detection days in the 14 that follow or precede it (smart traps; BG traps on days on which at least half of the running deployments were positive) or 2 presence days in 14 (Mosquito Alert). Red lines mark the earliest start and latest end among the three sources, and black dashed lines show the season defined on the curve shown (see Materials and Methods); no end is marked for the season in progress.

**Figure S7:**
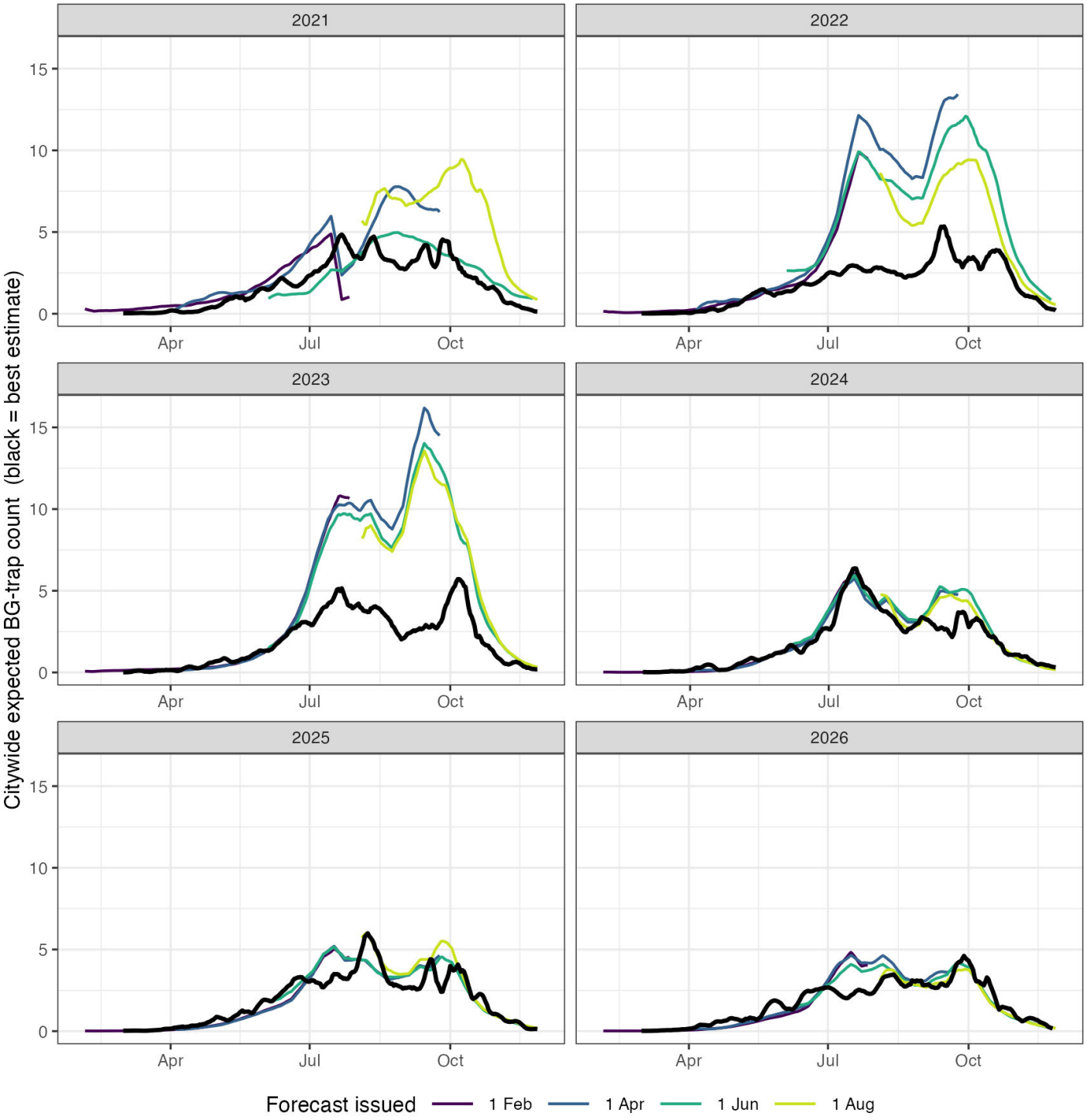
Forecasts of expected BG trap counts for each season at different issue dates compared to the best hindcasted estimate. This figure is the counterpart of Fig. 8. Each panel shows one season (with 2026 still in progress). The black line is the best estimate: the three models fit on all the data and driven by the weather that occurred (ERA5-Land reanalysis), expressed as the expected catch of a BG-Sentinel adult mosquito trap (BG trap) over 24 hours, averaged over 150 representative locations, without the year’s level of the retrospective series. Colored lines are forecasts: for each issue date the smart-trap, Mosquito Alert, and BG trap models are refit using only the data available before that date and predicted forward for 180 days using the ECMWF SEAS5 seasonal weather forecast. All lines are 7-day rolling means, and panels share a *y* axis. The 2021 forecasts are based on an average seasonal effect up to 18 July because the smart-trap model is able to estimate a seasonal shape only after that date based on when the smart traps were first deployed. (The straight-line drop shown in the February and April forecasts after mid-July that year is an artifact of the switch from the average seasonal effect to the modeled seasonal shape.)

**Figure S8:**
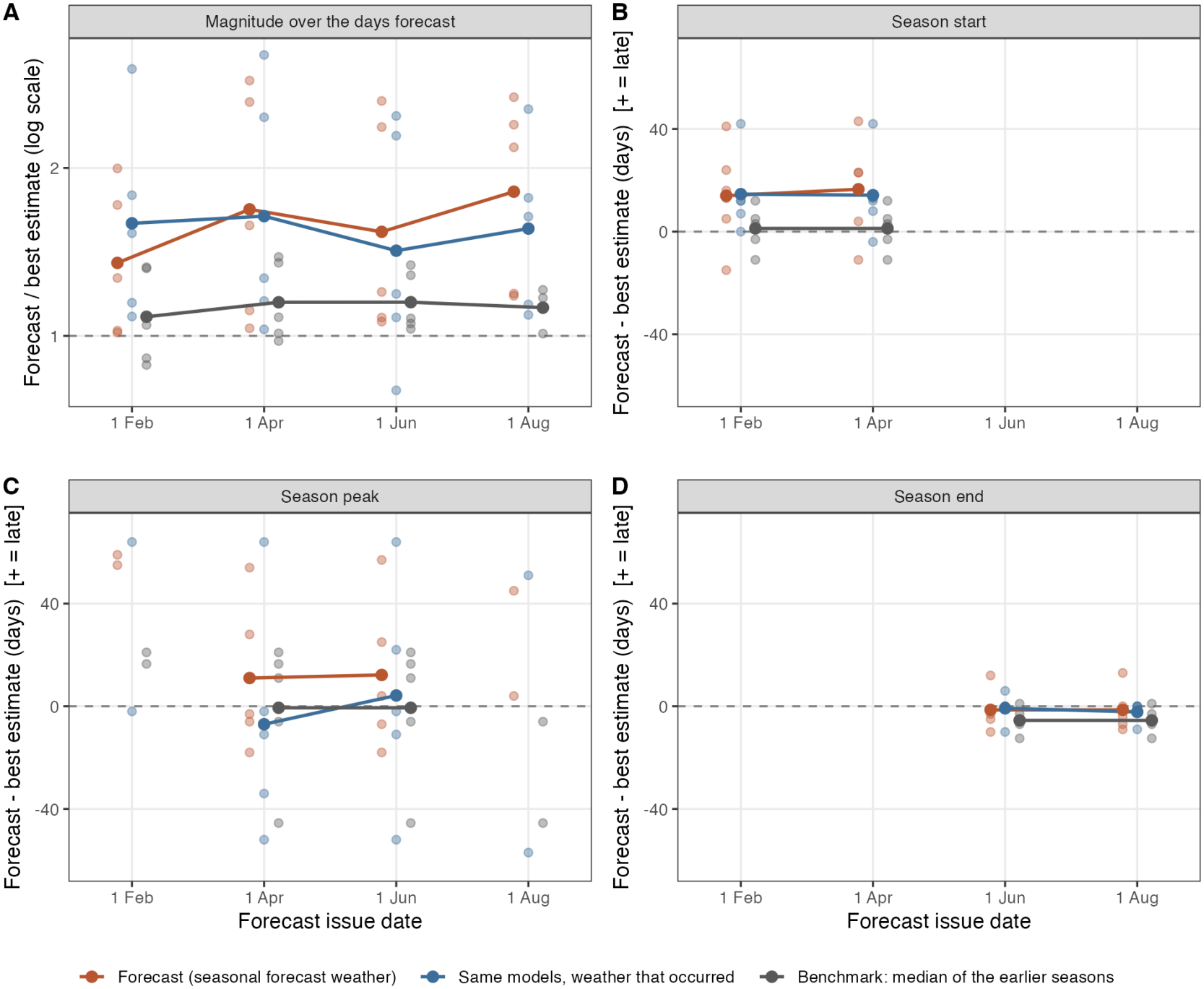
Forecast errors by issue date. Errors of the forecasts of fig. S7, beside the same models driven by the weather that occurred and the benchmark of earlier seasons. Points are seasons (the full seasons 2021–2025 and, for the start only, the partial 2026 season); lines join the geometric-mean ratio (**A**) or the mean signed error (**B**–**D**) wherever at least three seasons are scored. Orange: models with weather forecasts. Blue: models refit with observed weather (such that error comes from only the models themselves). Gray: the benchmark, defined as the median of the same quantity over the seasons before the forecast year, taken from their best estimates. **A** shows error in the magnitude of the mean expected catch over the days forecast, as a ratio to the best estimate. **B**–**D** show error in start, peak and end of the season in days (positive = later than in the best estimate), scored as described in the supplementary text. The values are given in table S2.

**Figure S9:**
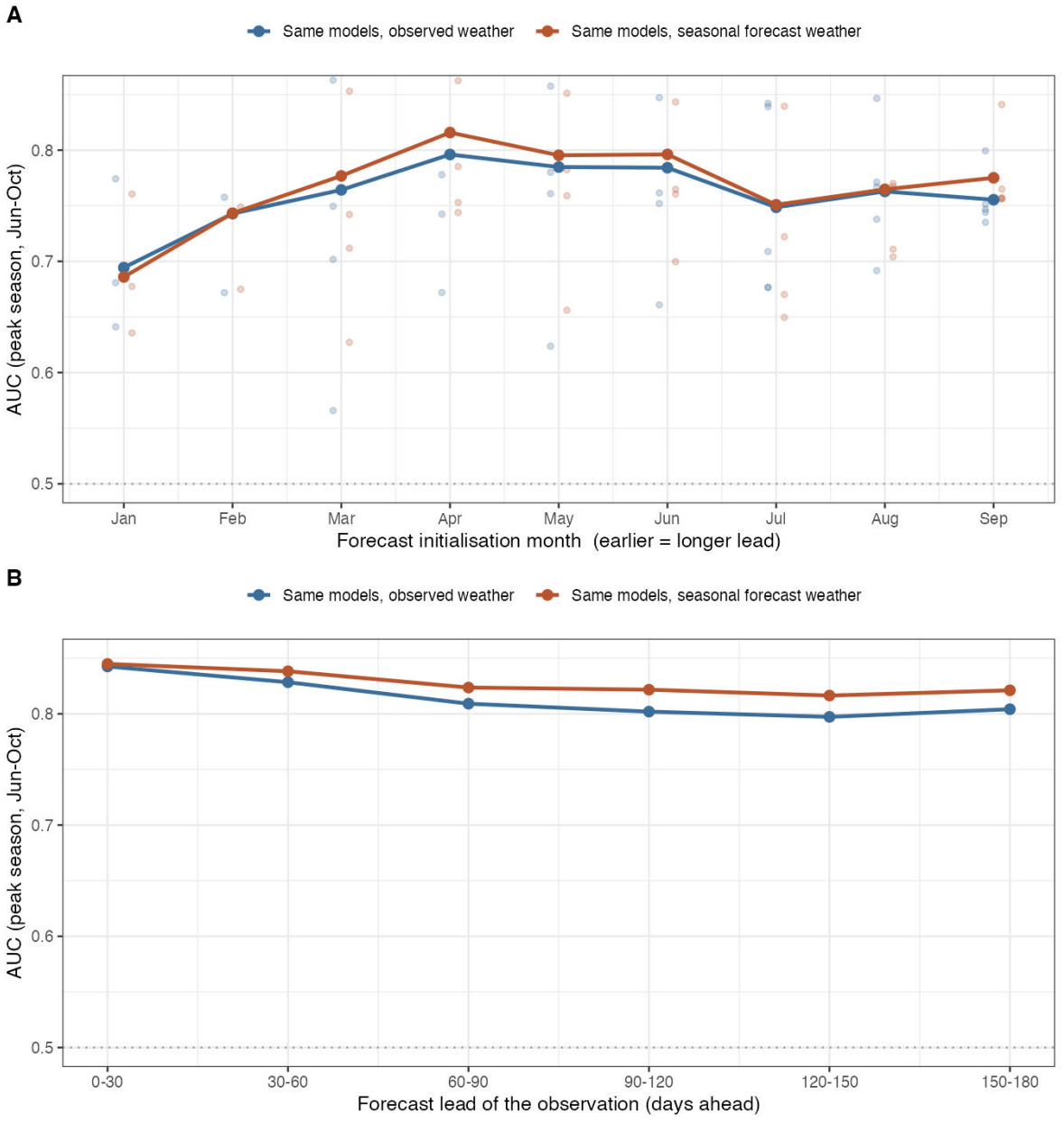
Skill of presence forecasts against observations, for the five evaluation years 2021– 2025. At the start of each month from January to September, the smart-trap and Mosquito Alert models are refit on the records dated before that date and used to predict the probability of presence at that year’s peak-season (June–October) Mosquito Alert observations and effort-weighted pseudoabsences dated within the following 180 days; skill is the area under the ROC curve (AUC). Both curves score the same refit models: the blue curve drives them with the smart-trap signal under the weather that occurred (ERA5-Land reanalysis) and the orange curve with the signal under the seasonal weather forecast (the mean over the 51 ensemble members), so the gap between them is the weather forecast’s contribution. **A** shows skill by issue month (earlier months necessarily have longer leads to the peak-season evaluation period); points are individual years and lines the across-year mean. **B** shows skill by the lead of each observation (its date minus the issue date), pooling all issue months and years in 30-day bins; within each bin the two AUCs are computed on the identical set of records. The AUC falls from 0.84 within 30 days to 0.80 at 150–180 days under the weather that occurred and to 0.82 under the forecast weather, and the two curves differ by at most 0.020 in any lead bin or issue month: at these leads the weather forecast contributes almost nothing to how well the forecasts discriminate.

**Figure S10:**
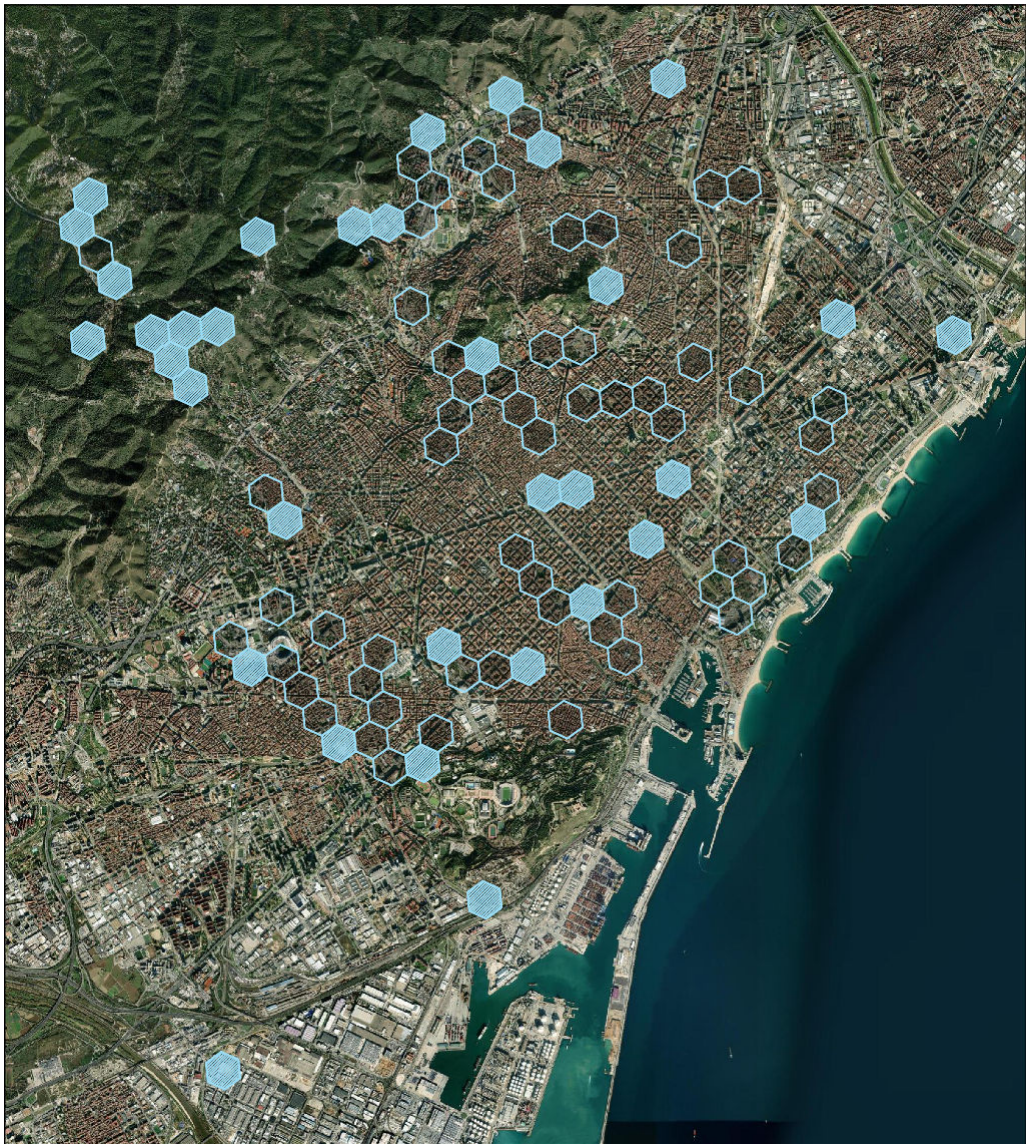
All 92 hexagonal grid cells (400 m) whose grid-cell spatial effect in the Mosquito Alert model is credibly above zero (90% credible interval). The cells are shown against a satellite image of Barcelona. Hatched cells (34) fail the reliability standard described in Materials and Methods; the unhatched cells are the 58 shown in Fig. 10.

**Figure S11:**
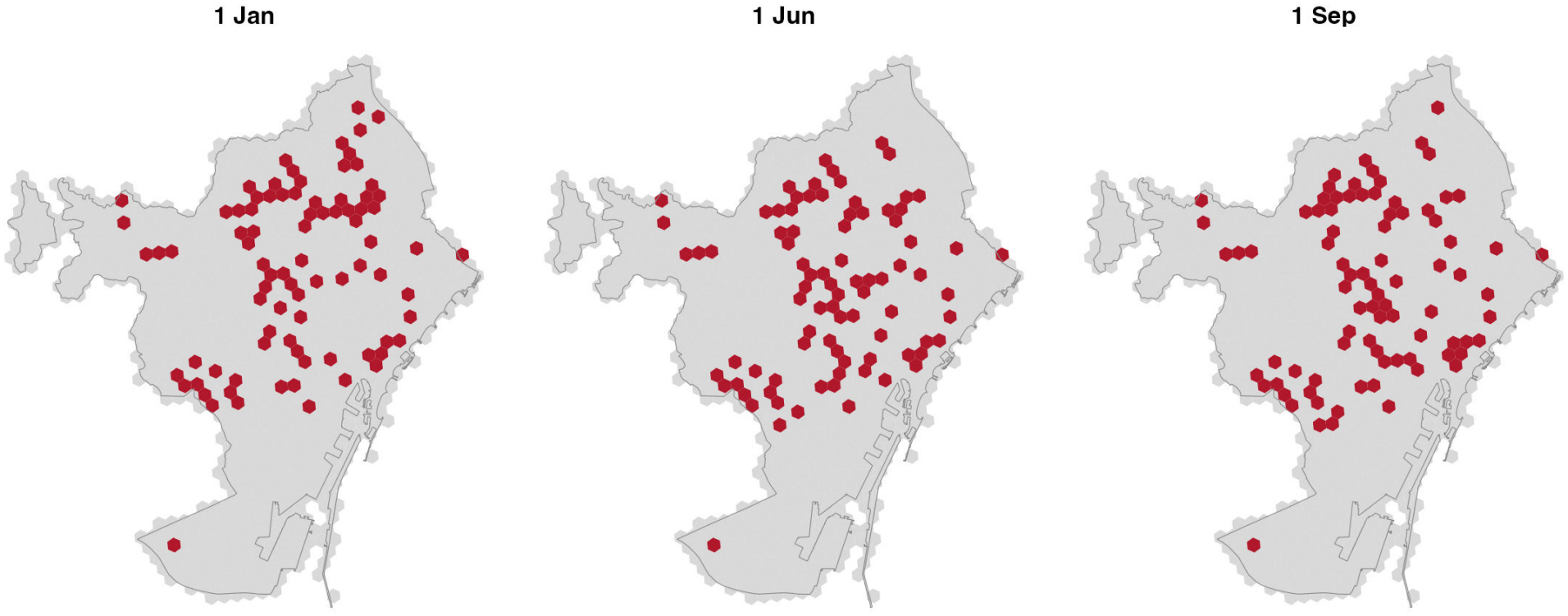
The model’s risk zones are identified early in the season. Each panel maps the top 10% of grid cells by predicted *Ae. albopictus* presence for 2025, from the Mosquito Alert model refit at 1 January (a pre-season fit using only prior years’ data), 1 June (early season), and 1 September (near peak). The maps are nearly identical: averaged over 2020–2025, 68% of the cells that are high-risk at peak are already flagged by the pre-season fit and 77% by early June (85% and 89% in 2025).

**Figure S12:**
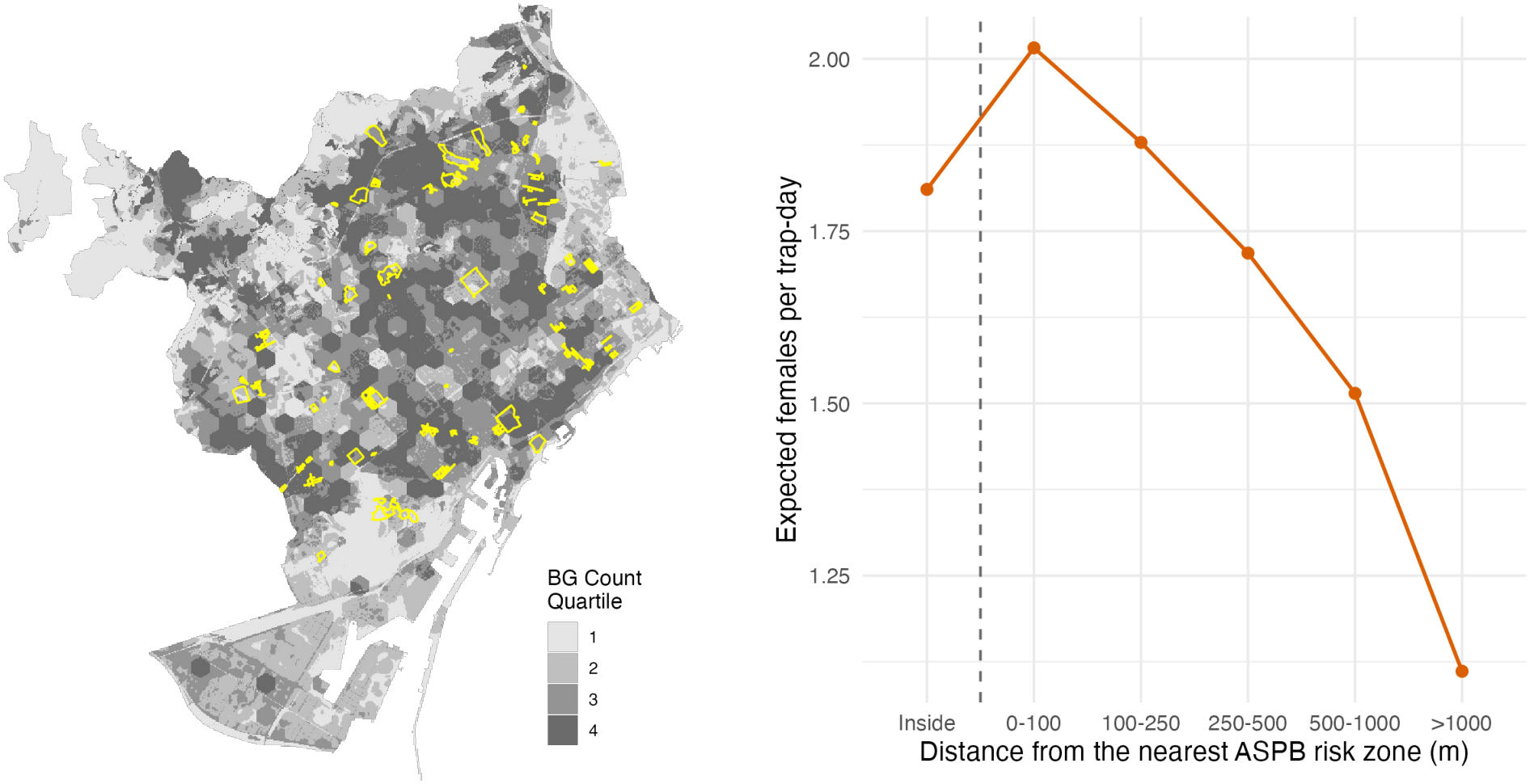
Risk zones drawn by the ASPB compared to expected trap counts. Left: the zones drawn at the beginning of 2025 (yellow) over the mean BG-Sentinel adult mosquito trap count estimates for the preceding year, on a 20 m lattice over Barcelona and shaded by quartiles of that year’s distribution. Pooled across 2019–2026, 84% of the 617 ASPB zones contain BG estimates in the top two quartiles of the preceding year and 57% in the top quartile, against 77% and 49% for zones of the same shapes placed at random (5th to 95th percentiles over 100 random placements: 74–79% and 46–53%). Right: the mean expected count per trap-day inside the zones and by distance band from the nearest zone, for the zones of 2019–2025 on the model’s estimates of the same years. It peaks in the 0–100 m ring just outside the zones and declines with distance, to about half of the peak beyond 1 km. The zones are where the agency concentrates its control; they are mainly public green space and facilities, and the surrounding ring mainly residential blocks. The dashed vertical line marks the risk-zone boundary.

**Figure S13:**
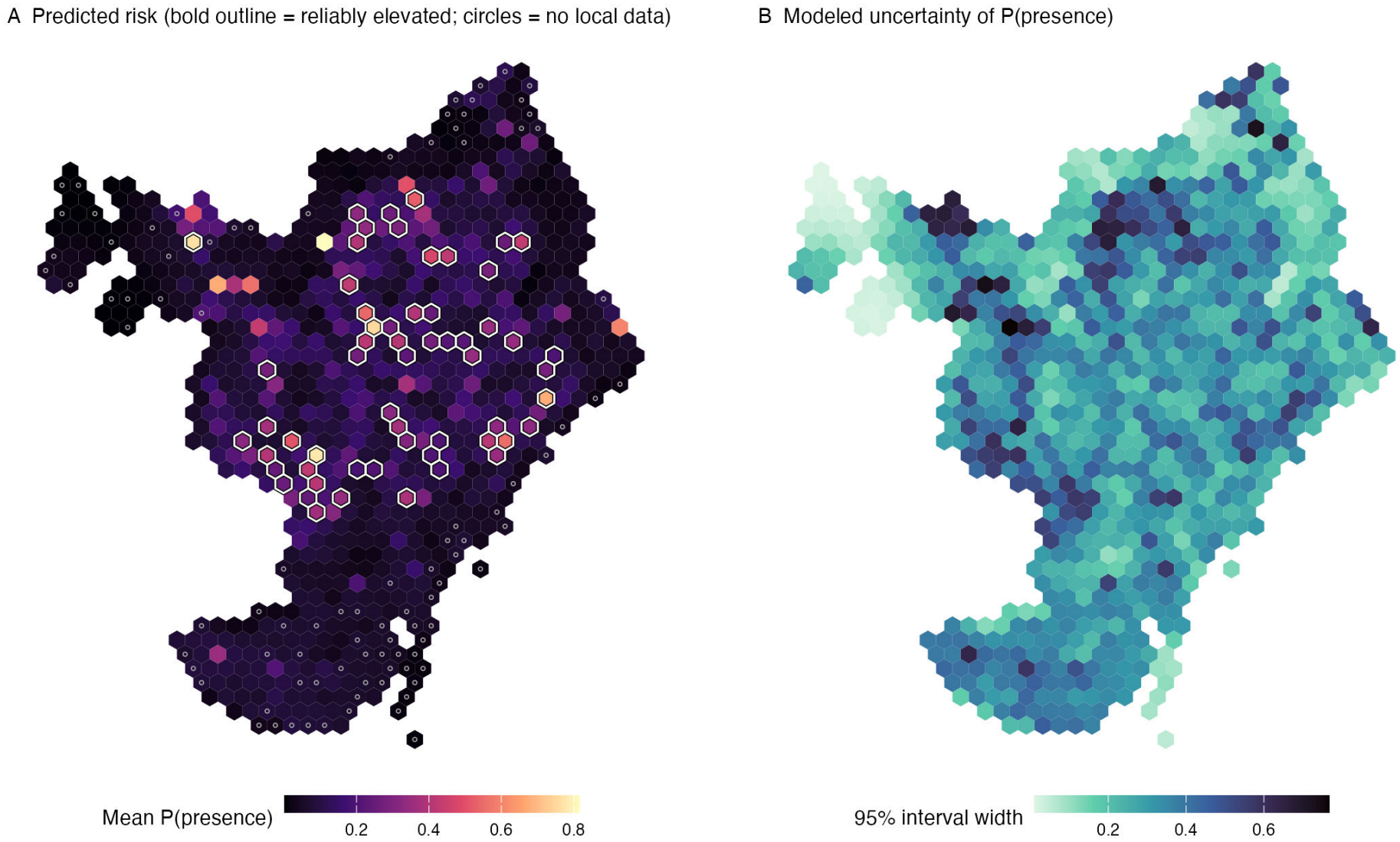
Citywide predicted risk, with modeled and unmodeled uncertainty, under the Mosquito Alert model. Left panel shows mean predicted probability of *Ae. albopictus* presence across the eight complete years (2018–2025) on the 400 m hexagonal grid. Cells outlined in bold are the 58 that pass the reliability standard described in Materials and Methods (grid-cell spatial effect credibly above zero, robust to re-drawn pseudoabsences and to flooring sampling effort at the citywide median, corroborated by more than one participant in more than one season, and lying mainly within the municipal boundary); they are the cells mapped in Fig. 10, and the only ones on which elevated-risk designations rest. Open circles mark cells containing neither observations nor pseudoabsences, whose estimates rest entirely on land cover and spatial smoothing. Right panel shows modeled uncertainty: width of the 95% posterior interval of the predicted probability.

**Figure S14:**
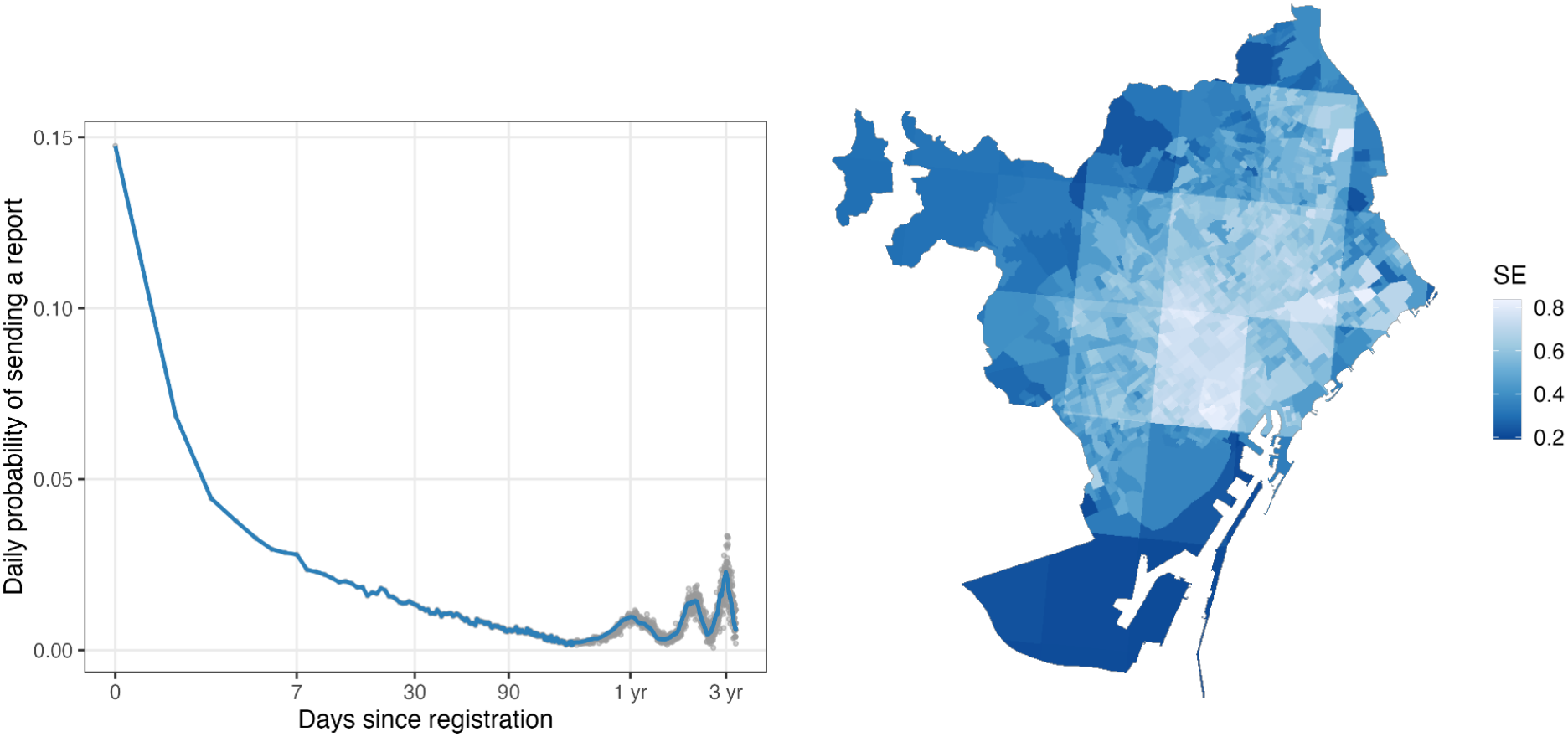
Reporting propensity of Mosquito Alert participants and mean sampling effort across Barcelona. Daily reporting propensity of Mosquito Alert participants as a function of time since registration (left). Gray points show the discrete-time empirical hazard—the probability of a participant sending at least one report (of any type) on a given day; the blue line is the estimate used in the sampling-effort calculation, smoothed at tenures beyond about six months, where risk sets shrink. The tenure axis is logarithmic, and tenures with fewer than 500 participants at risk (beyond roughly 3.4 years) are not shown. Engagement is highest on the day of registration and declines steeply over the first weeks, with re-engagement peaks in subsequent mosquito seasons. Map of Barcelona (right), showing mean Mosquito Alert sampling effort during 2018–2026 by census section estimated based on the methods described in Padilla-Pozo *et al.* (*14*). Colors represent the mean estimated probability of at least one Mosquito Alert report being sent from the given census section during a year (Yearly-Tract-SE in Materials and Methods). The large rectangles visible in the map are the 0.025-degree sampling cells in which sampling effort is first estimated: each cell’s value is one of the inputs to the estimates for the census sections within it, so the cell boundaries remain visible after downscaling.

**Figure S15:**
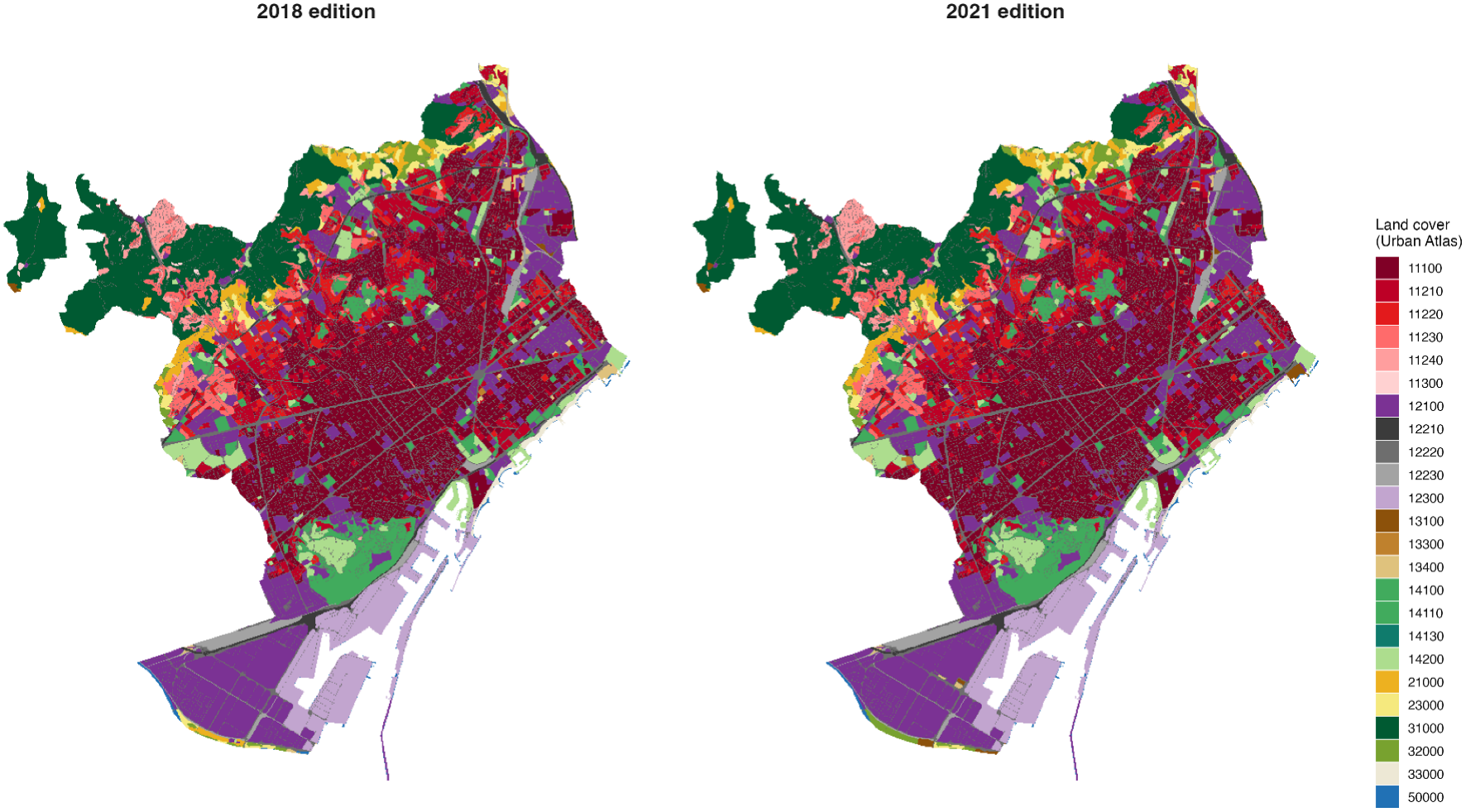
Barcelona land cover: Copernicus Urban Atlas classes on the 20 m prediction lattice. The 2018 edition is on the left and the 2021 edition on the right. Observations and prediction points dated before 1 July 2019 use the 2018 edition and later ones the 2021 edition (see Materials and Methods). The legend gives the Urban Atlas class codes; see table S4 for the corresponding class names. Colors are assigned by class family, with similar classes in similar hues: urban fabric in reds (darker = denser), industry in purple and transport in grays, the port in lilac, extraction and construction in browns, urban green spaces in bright greens, agriculture in golden yellows, forest and herbaceous vegetation in dark green and olive, bare ground in sand, and water in blue. The class sets differ only in that the 2021 edition replaces class 14100 (green urban areas) with subclasses 14110 (public access) and 14130 (unknown access conditions); in the models these subclasses are recoded to the parent class (see Materials and Methods).

**Figure S16:**
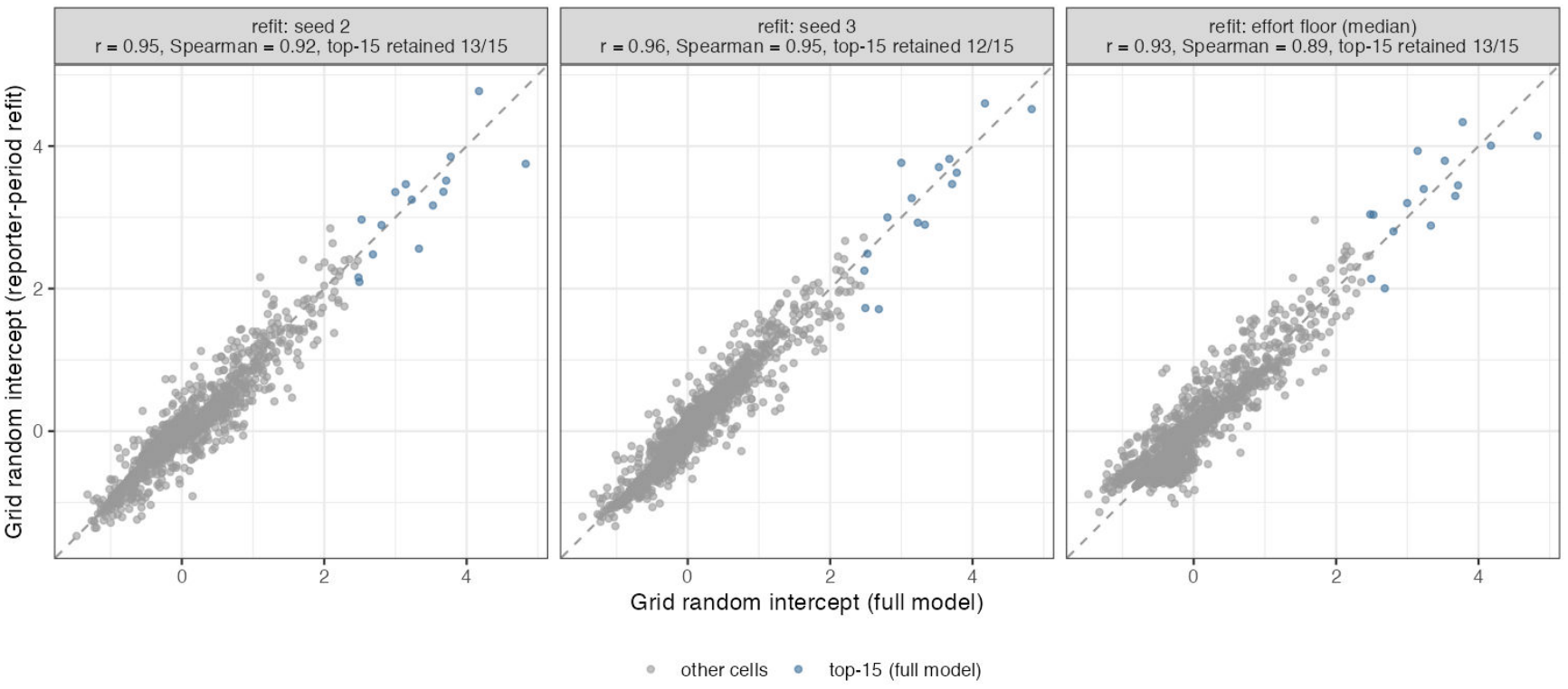
Grid random intercepts under the sampling-effort refits. Each panel compares the production Mosquito Alert model’s grid-cell random intercepts (horizontal axis) with one refit (vertical axis): pseudoabsences re-drawn under two alternative random seeds (left and center panels), and sampling effort floored at the citywide median (right panel). Points on the dashed diagonal are unaffected by the perturbation; colored points are the fifteen top-ranked cells in the final model.

**Figure S17:**
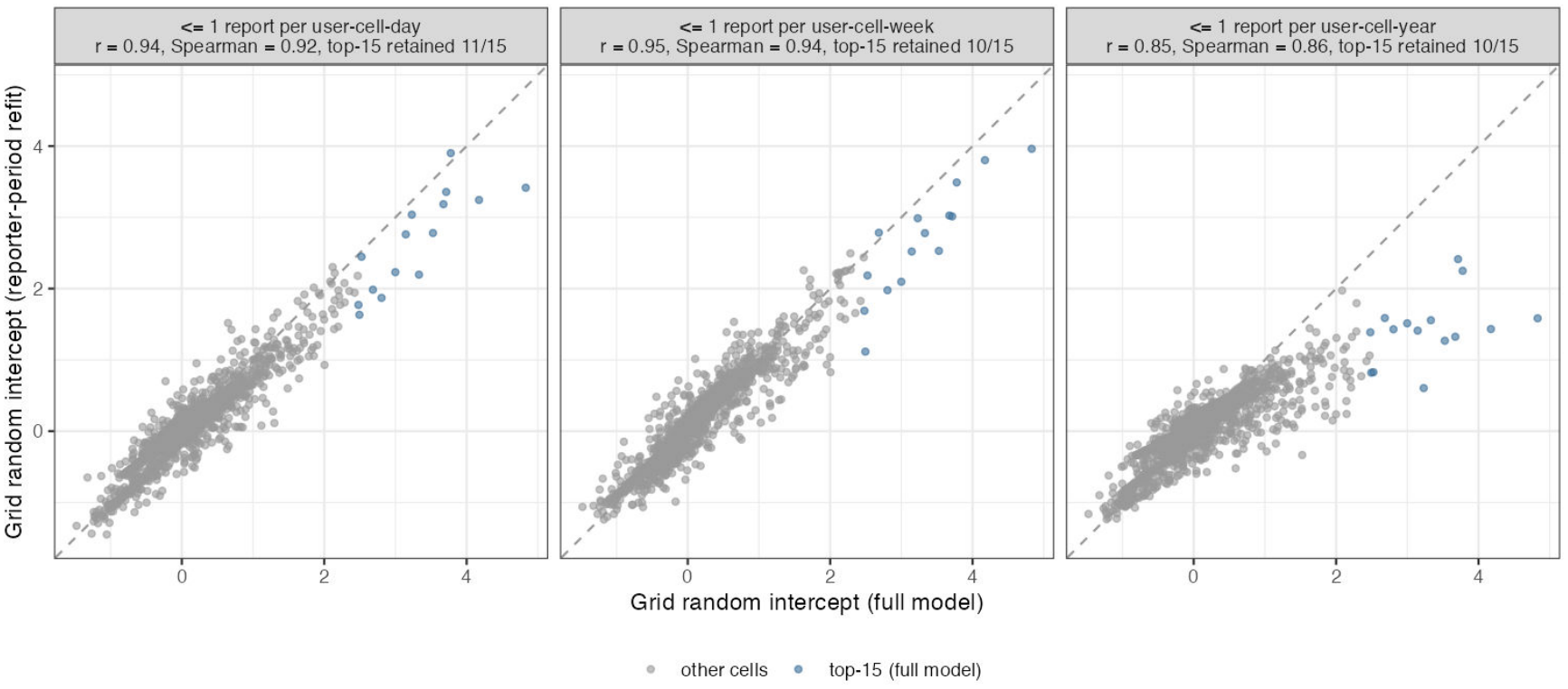
Robustness of the Mosquito Alert grid random intercepts to prolific individual reporters. Each point is one 400 m hexagonal cell; the horizontal axis is its random intercept in the production Mosquito Alert model and the vertical axis its intercept when the model is refit after keeping at most one report per participant per cell and day (left), week (middle), or year (right). The dashed line is the 1:1 identity and the highlighted points are the 15 highest-risk cells in the full model. The intercepts remain highly correlated even under the severe year-level collapse (Pearson *r* = 0.94, 0.95, 0.85; Spearman = 0.92, 0.94, 0.86), and 11, 10, and 10 of the 15 top-risk cells remain in the top 15. The day- and week-level results indicate that the high-risk zones are not artifacts of repeated same-day or same-week reporting, while the year-level collapse mainly removes statistical power (see Materials and Methods).

**Figure S18:**
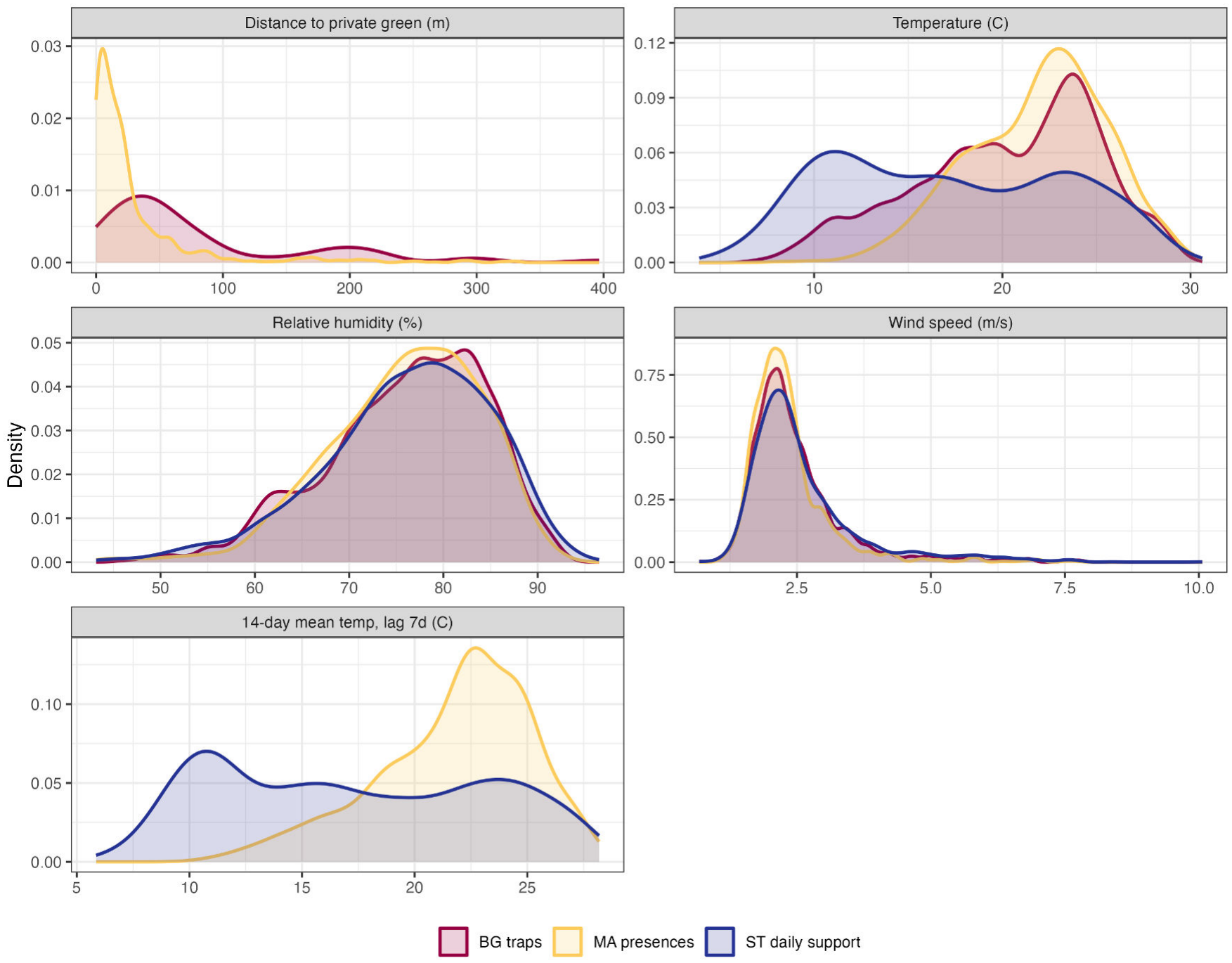
Empirical covariate coverage across surveillance sources. BG-Sentinel adult mosquito traps (BG) are represented by active trap-days, Mosquito Alert (MA) by *Ae. albopictus* presence observations, and the smart traps (ST) by the daily support of the hourly smart-trap series.

**Figure S19:**
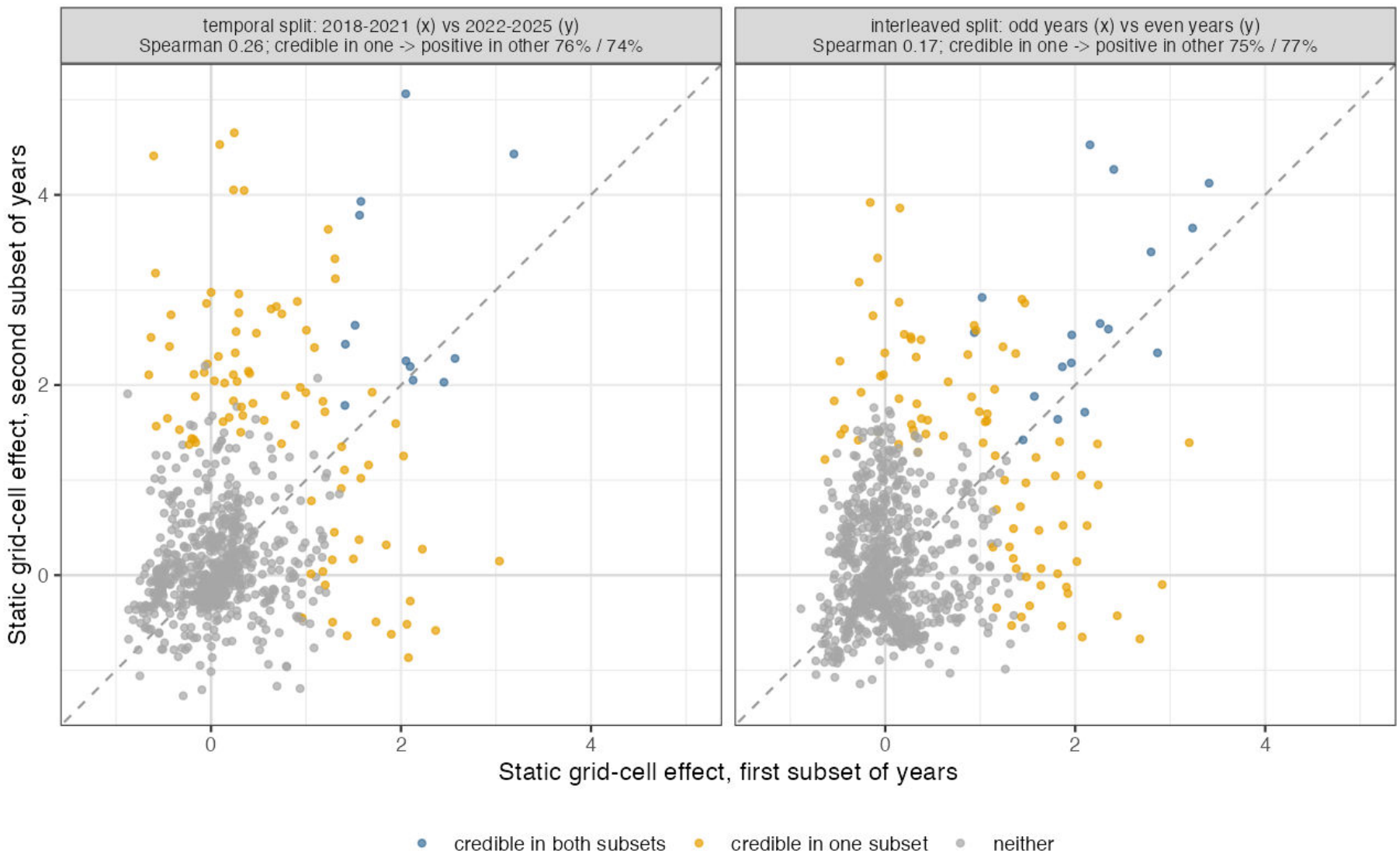
Split-sample check of spatial stability. Each point is one 400 m grid cell within the municipality; axes are the static grid-cell (BYM2) spatial effects estimated by fitting the Mosquito Alert model separately to two disjoint subsets of years. Left: temporal split, first (2018–2021) versus second (2022–2025) half of the study period. Right: interleaved split, odd versus even years—a noise-floor control that shares no observations either but spans the same period, so any agreement it lacks is estimation noise rather than change. Colors mark cells credibly above zero in both subsets, in one, or in neither; panel headers report the Spearman correlation of the two fields and the fraction of cells credible in one subset whose effect is positive in the other. Temporal agreement matching interleaved agreement indicates a stable spatial pattern.

**Figure S20:**
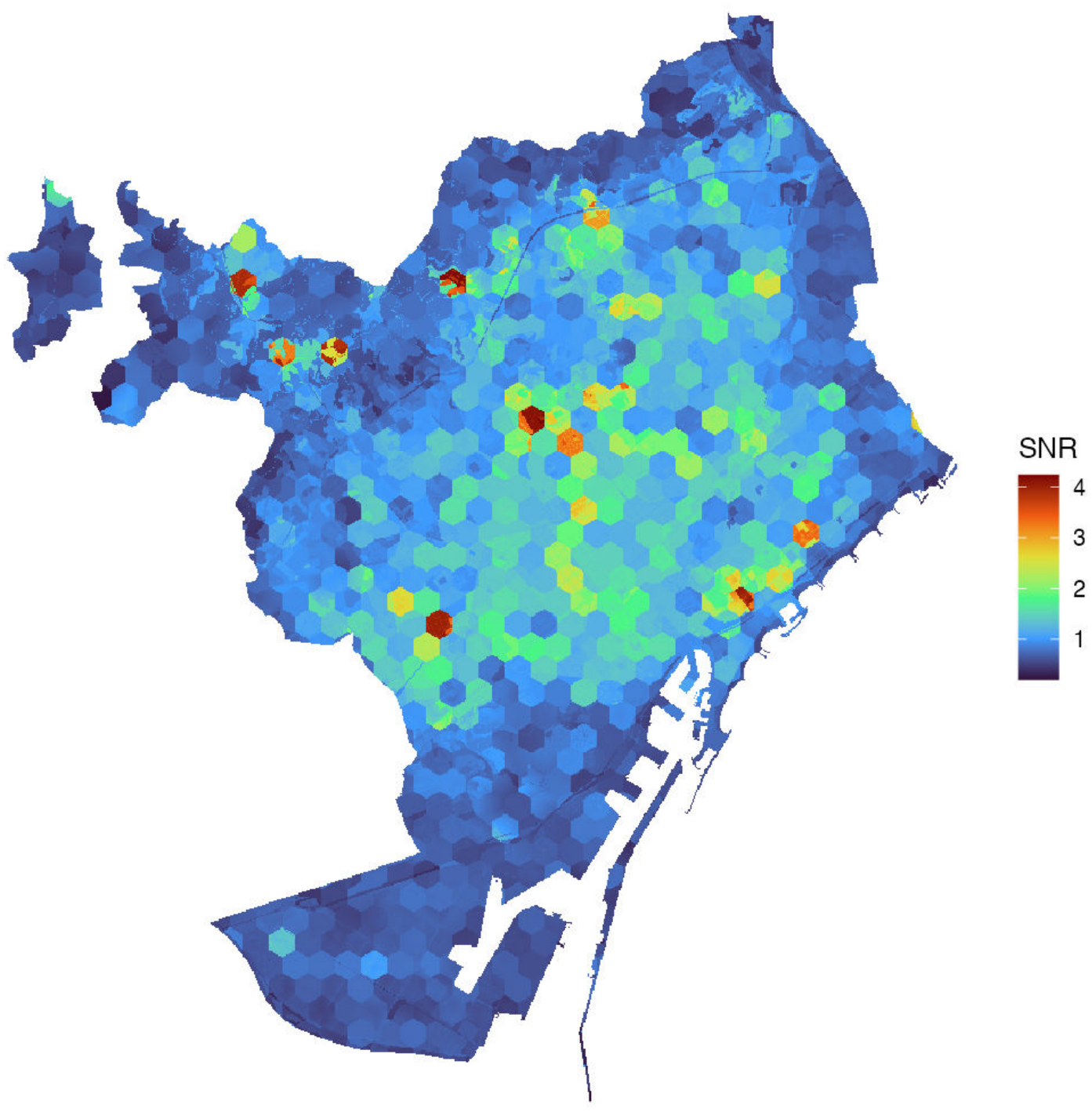
Signal-to-noise ratio (SNR) for expected 24-hour BG-Sentinel adult mosquito trap (BG-trap) counts of female *Ae. albopictus* across Barcelona in 2025. Daily counts at each prediction point are averaged over the year. SNR is calculated as the mean predicted value divided by its standard deviation. Predictions are made for hypothetical BG-trapping points arranged on a 20 m lattice for every day of the year, with each point averaged over the year. Prediction uncertainty is larger at the periphery of the municipality, including coastal neighborhoods and the port area, forested and industrial polygons in the northern and northeastern neighborhoods, and scattered cells in central and south-western areas.

## Supplementary Tables

**Table S1:** Leave-one-out cross-validation comparison of BG-Sentinel adult mosquito trap (BG-trap) count model specifications. All include quadratic trapping effort and trap-year random intercepts, and all but one include the zero-inflation term whose zero probability follows the citywide smart-trap signal; they differ in how the Mosquito Alert signal enters the count part. ELPD is the expected log pointwise predictive density (higher is better); ΔELPD is the difference from the best-scoring specification, with its standard error. Including the local Mosquito Alert probability (*η*) improves out-of-sample accuracy by about 119 ELPD (SE 17) compared to the effort-only specification (third vs. last rows). The zero-inflation term adds 100 ELPD (SE 16) to the “plugged-in” form (by which we mean the model with *η* included as a regular covariate, without measurement error; first vs. fifth rows). Letting the shape depend on *η* subtracts 2.6 ELPD (SE 1.5) from the plugged-in form. We selected the model in row three, in which *η* is included with measurement error, because even though it scores 44 ELPD (SE 12) less than the best model, the measurement error term makes it possible to propagate the Mosquito Alert model’s uncertainty into the count predictions (see Materials and Methods).

| Specification | ELPD | ΔELPD (SE) | Bayes *R*<sup>2</sup> |
|---|---|---|---|
| *η* plugged in, constant shape | −5299 | — | 0.68 |
| *η* plugged in, dispersion depends on *η* (shape ∼ *η*) | −5301 | −2.6 (1.5) | 0.68 |
| *η* **with measurement error, constant shape (selected)** | −5343 | −44.0 (12.3) | 0.76 |
| Citywide smart-trap signal instead of *η* | −5351 | −52.3 (8.0) | 0.68 |
| *η* plugged in, constant shape, no zero inflation | −5399 | −100.1 (15.7) | 0.70 |
| Off-season flag instead of *η* | −5424 | −124.8 (17.9) | 0.59 |
| Trapping effort only (no Mosquito Alert) | −5462 | −163.1 (16.8) | 0.58 |

**Table S2:** Forecast errors by issue date. The table shows errors for the forecasts, for the same models refit with observed weather, and for the benchmark (the median of the same quantity over the seasons before the forecast year). Magnitude is the mean expected catch over the days forecast as a ratio to the best estimate; cells give the geometric mean of the fold errors and, in parentheses, the geometric-mean ratio (below 1 = under-prediction). Individual seasons range from 1.01 to 2.9 times the best estimate for the forecasts. For the start, peak and end of the season, cells give the mean absolute error in days and, in parentheses, the mean signed error (positive = later than in the best estimate). *n* is the number of seasons scored: a forecast is scored for an event only if it was issued before the event and its 180 days reach it. In this table the 2026 season in progress is scored for its start only (its magnitude to date is given in Results), and not under the weather that occurred, so that column rests on five seasons for the start. The peak from 1 February and from 1 August is scored in two seasons each and is not shown. Several seasons have two maxima of similar height, which makes the day of the peak an unstable quantity. These values are plotted in fig. S8.

| Quantity | Issue date | *n* | Forecast | Same models, observed weather | Median of earlier seasons |
|---|---|---|---|---|---|
| Magnitude (fold error) | 1 February | 5 | 1.35 (1.35) | 1.59 (1.59) | 1.18 (1.08) |
|  | 1 April | 5 | 1.69 (1.69) | 1.64 (1.64) | 1.16 (1.15) |
|  | 1 June | 5 | 1.54 (1.54) | 1.56 (1.42) | 1.15 (1.15) |
|  | 1 August | 5 | 1.81 (1.81) | 1.56 (1.56) | 1.12 (1.12) |
| Start (days) | 1 February | 6 | 19.0 (+14.0) | 14.6 (+14.6) | 5.9 (+1.3) |
|  | 1 April | 6 | 20.2 (+16.5) | 15.8 (+14.2) | 5.9 (+1.3) |
| Peak (days) | 1 April | 5 | 21.8 (+11.0) | 32.6 (−7.0) | 20.0 (−0.6) |
|  | 1 June | 5 | 22.2 (+12.2) | 30.2 (+4.2) | 20.0 (−0.6) |
| End (days) | 1 June | 5 | 6.2 (−1.4) | 3.2 (−0.8) | 5.9 (−5.5) |
|  | 1 August | 5 | 6.6 (−1.4) | 2.2 (−2.2) | 5.9 (−5.5) |

**Table S3:** Evidence base for the grid cells labeled A–H in Fig. 10. Rank is the cell’s rank among all grid cells by the posterior median of its grid-cell spatial effect. Citizen scientist observations are the expert-validated *Ae. albopictus* records falling in the cell (2018–2026); participants is the number of distinct reporters contributing them, obtained from per-report participant identifiers in the internal Mosquito Alert database and reported as counts only; top share is the fraction of the cell’s observations contributed by its most active participant. The four rows below the rule are similarly ranked cells excluded from labeling (see Materials and Methods): three rest entirely on a single participant, and the cell in el Besòs i el Maresme sits mostly outside the municipal boundary.

| Cell | Neighborhood | Rank | Observations | Years | Participants | Top share |
|---|---|---|---|---|---|---|
| A | Sants | 3 | 88 | 8 | 6 | 0.77 |
| B | la Salut | 4 | 55 | 8 | 13 | 0.60 |
| C | Sant Pere, Santa Caterina i la Ribera | 9 | 20 | 4 | 5 | 0.75 |
| D | el Baix Guinardó | 30 | 11 | 4 | 4 | 0.45 |
| E | Horta | 15 | 9 | 5 | 6 | 0.44 |
| F | Vallvidrera, el Tibidabo i les Planes | 2 | 31 | 3 | 2 | 0.87 |
| G | Vallcarca i els Penitents | 17 | 17 | 4 | 4 | 0.82 |
| H | les Corts | 16 | 19 | 5 | 3 | 0.79 |
| — | Vallvidrera, el Tibidabo i les Planes | 1 | 10 | 4 | 1 | 1.00 |
| — | Vallvidrera, el Tibidabo i les Planes | 5 | 10 | 3 | 1 | 1.00 |
| — | Sant Genís dels Agudells | 6 | 102 | 4 | 1 | 1.00 |
| — | el Besòs i el Maresme | 8 | 19 | 4 | 3 | 0.79 |

**Table S4:**
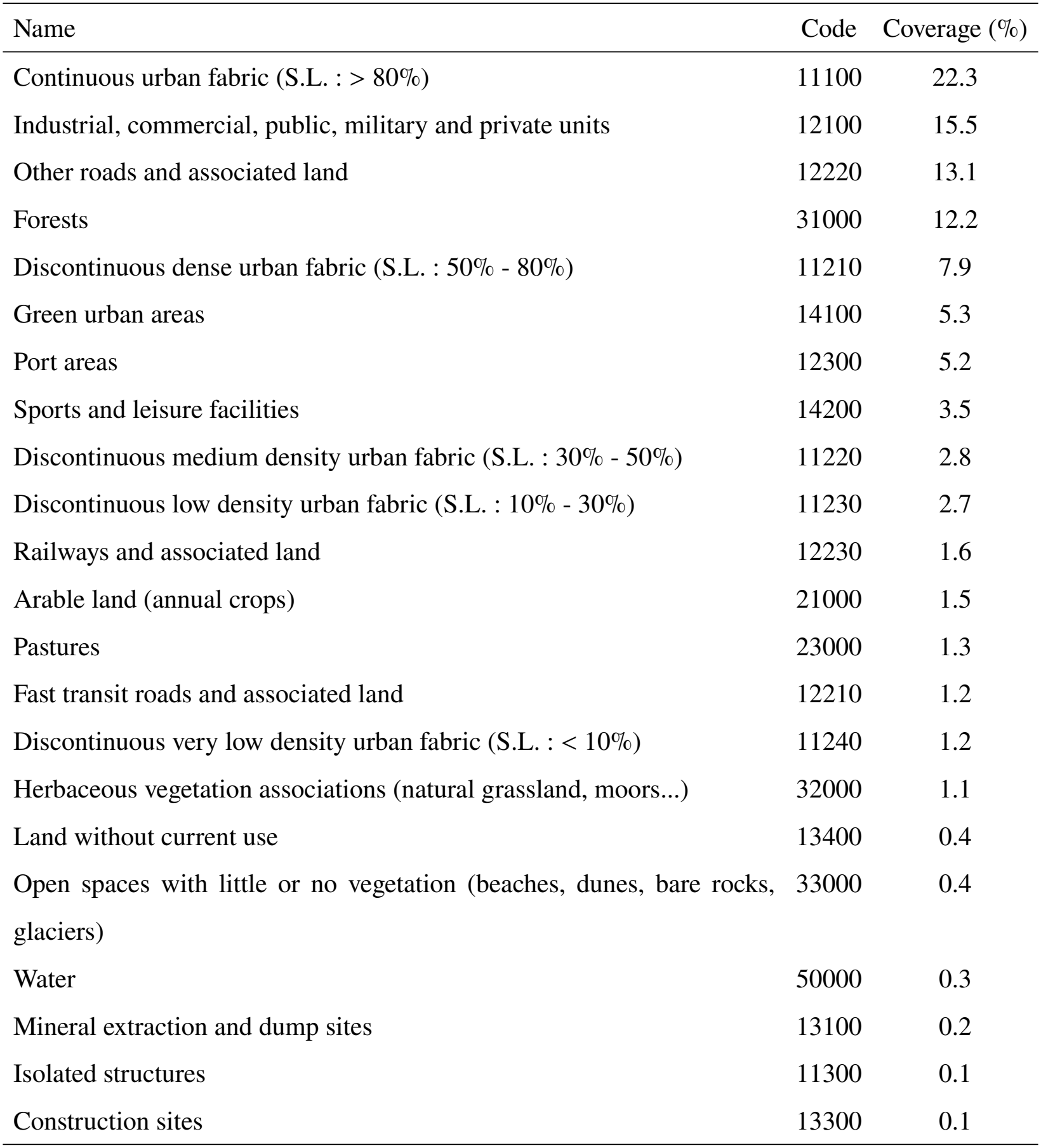
Land cover classes of the Copernicus Urban Atlas (2018 edition) present within Barcelona municipality. For each class the table gives its name, its code, and the percentage of the municipality’s area (101.8 km^2^) that it covers. The 2021 edition splits green urban areas (14100) into public-access (14110) and unknown-access (14130) subclasses, which the models recode to the parent class. In the class names, ‘S.L.’ refers to soil sealing level, the criterion by which many of the classes are defined (*80*).

**Table S5:**
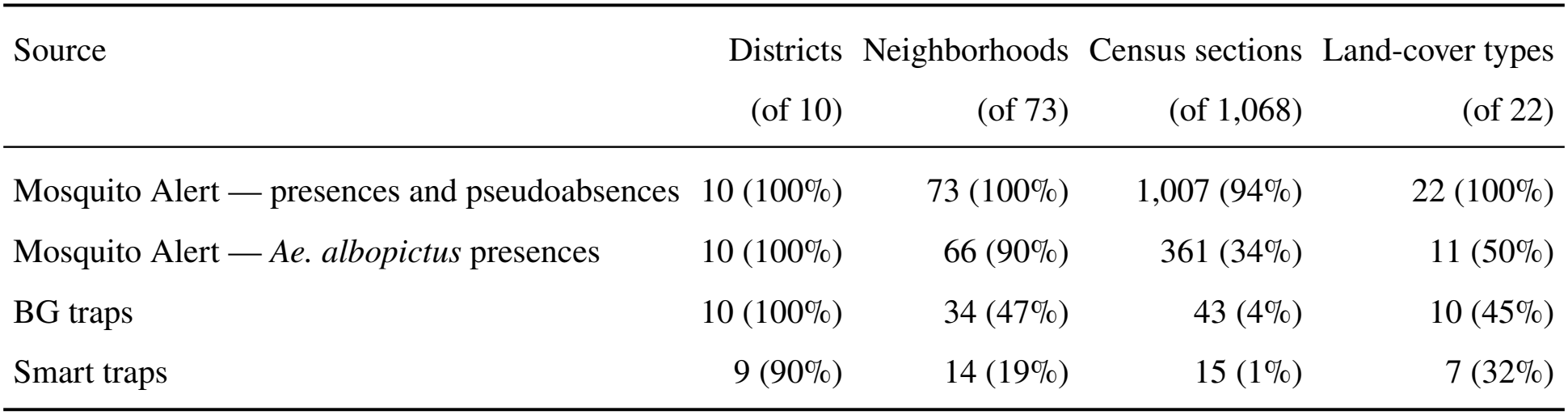
Geographic coverage of each surveillance source across Barcelona. Each cell gives the number (and percentage) of the city’s districts, neighborhoods, census sections, and Urban Atlas land-cover classes (22 after the recoding described in Materials and Methods) that contain at least one unique location of the source. Mosquito Alert is shown both for the data entering the fitted model (*Ae. albopictus* presences together with the sampling-effort–weighted pseudoabsences) and for the presences alone; BG-Sentinel adult mosquito trap (BG) coverage is over unique trap locations (2018–2025) and smart-trap coverage over distinct deployment locations (2020–2026).

| Source | Districts<br>(of 10) | Neighborhoods<br>(of 73) | Census sections<br>(of 1,068) | Land-cover types<br>(of 22) |
|---|---|---|---|---|
| Mosquito Alert — presences and pseudoabsences | 10 (100%) | 73 (100%) | 1,007 (94%) | 22 (100%) |
| Mosquito Alert — *Ae. albopictus* presences | 10 (100%) | 66 (90%) | 361 (34%) | 11 (50%) |
| BG traps | 10 (100%) | 34 (47%) | 43 (4%) | 10 (45%) |
| Smart traps | 9 (90%) | 14 (19%) | 15 (1%) | 7 (32%) |

**Table S6:** Land-cover coverage at the shared 3-digit Urban Atlas groups in the production Mosquito Alert (MA) and BG-Sentinel adult mosquito trap (BG) training data. City % is the share of the municipality’s area in each group (Urban Atlas 2018 edition; table S4), against which the sources’ shares can be compared for over- or under-representation. Mosquito Alert counts unique *Ae. albopictus* presence-report locations; BG counts unique trap locations; percentages are within source. The final column marks groups reached by only one of the two sources.

| Code | Land-cover group | City % | MA *n* | MA % | BG *n* | BG % | Unique to |
|---|---|---|---|---|---|---|---|
| 111 | Continuous urban fabric (S.L. : > 80%) | 22.3 | 529 | 45.3 | 14 | 20.9 |  |
| 112 | Discontinuous urban fabric (all densities) | 14.7 | 323 | 27.6 | 14 | 20.9 |  |
| 122 | Road and rail network and associ-ated land | 15.9 | 182 | 15.6 | 2 | 3.0 |  |
| 121 | Industrial, commercial, public, military and private units | 15.5 | 64 | 5.5 | 21 | 31.3 |  |
| 142 | Sports and leisure facilities | 3.5 | 40 | 3.4 | 3 | 4.5 |  |
| 141 | Green urban areas | 5.3 | 20 | 1.7 | 8 | 11.9 |  |
| 310 | Forests | 12.2 | 9 | 0.8 | 1 | 1.5 |  |
| 123 | Port areas | 5.2 | 2 | 0.2 | 0 | 0.0 | MA |
| 113 | Isolated structures | 0.1 | 0 | 0.0 | 4 | 6.0 | BG |

**Table S7:** Continuous-covariate coverage (weather variables and distance-to-private green) by surveillance source. For distance to private green, *n* is the number of unique locations; for the weather covariates, *n* is the number of source-time observations (active trap-days for the BG-Sentinel adult mosquito traps (BG), *Ae. albopictus* presence-report dates for Mosquito Alert (MA), and the citywide daily support of the hourly smart-trap series for the smart traps (ST)). Values are empirical coverage quantiles within each source.

| Variable | Source | *n* | min | q05 | q25 | median | q75 | q95 | max |
|---|---|---|---|---|---|---|---|---|---|
| Dist. to private green (m) | BG | 67 | 0.0 | 2.9 | 28.7 | 46.0 | 91.2 | 220.6 | 396.4 |
| Dist. to private green (m) | MA | 1169 | 0.0 | 0.0 | 4.9 | 15.0 | 30.6 | 111.2 | 330.6 |
| Temperature (C) | BG | 14025 | 7.1 | 11.2 | 17.0 | 20.9 | 24.0 | 27.2 | 29.6 |
| Temperature (C) | MA | 1184 | 8.2 | 15.6 | 19.4 | 22.4 | 24.6 | 27.1 | 30.4 |
| Temperature (C) | ST | 2232 | 3.9 | 8.2 | 11.7 | 16.7 | 22.6 | 26.9 | 30.6 |
| Relative humidity (%) | BG | 14025 | 46.2 | 60.8 | 70.9 | 77.2 | 82.5 | 87.9 | 92.4 |
| Relative humidity (%) | MA | 1184 | 43.3 | 62.3 | 71.0 | 77.0 | 81.6 | 86.9 | 92.1 |
| Relative humidity (%) | ST | 2232 | 43.2 | 60.1 | 71.1 | 77.3 | 82.8 | 88.5 | 96.5 |
| Wind speed (m/s) | BG | 14025 | 0.7 | 1.5 | 1.9 | 2.2 | 2.7 | 4.2 | 7.8 |
| Wind speed (m/s) | MA | 1184 | 1.1 | 1.6 | 1.9 | 2.2 | 2.5 | 3.6 | 7.7 |
| Wind speed (m/s) | ST | 2232 | 0.7 | 1.6 | 2.0 | 2.3 | 2.9 | 5.0 | 10.1 |

## References and Notes

1. F. Schaffner, R. Bellini, D. Petrić, E.-J. Scholte, H. Zeller, L. Marrama Rakotoarivony, Development of guidelines for the surveillance of invasive mosquitoes in Europe. Parasit. Vectors 6, 209 (2013), doi:10.1186/1756-3305-6-209.

2. European Centre for Disease Prevention and Control, “Guidelines for the surveillance of native mosquitoes in Europe” (ECDC, Stockholm, 2014).

3. F. Fournet, F. Jourdain, E. Bonnet, S. Degroote, V. Ridde, Effective surveillance systems for vector-borne diseases in urban settings and translation of the data into action: A scoping review. Infect. Dis. Poverty 7, 99 (2018), doi:10.1186/s40249-018-0473-9.

4. Y. Li, X. Su, G. Zhou, H. Zhang, S. Puthiyakunnon, S. Shuai, S. Cai, J. Gu, X. Zhou, G. Yan, X.-G. Chen, Comparative evaluation of the efficiency of the BG-Sentinel trap, CDC light trap and Mosquito-oviposition trap for the surveillance of vector mosquitoes. Parasit. Vectors 9, 446 (2016), doi:10.1186/s13071-016-1724-x.

5. U. Kröckel, A. Rose, Á. E. Eiras, M. Geier, New tools for surveillance of adult yellow fever mosquitoes: Comparison of trap catches with human landing rates in an urban environment. J. Am. Mosq. Control Assoc. 22, 229–238 (2006), doi:10.2987/8756-971X(2006)22[229:NTFSOA]2.0.CO;2.

6. M. Bazin, C. R. Williams, Mosquito traps for urban surveillance: Collection efficacy and potential for use by citizen scientists. J. Vector Ecol. 43, 98–103 (2018), doi:10.1111/jvec.12288.

7. R. Bellini, A. Michaelakis, D. Petrić, F. Schaffner, B. Alten, P. Angelini, C. Aranda, N. Becker, M. Carrieri, M. Di Luca, E. Fălcuţă, E. Flacio, A. Klobučar, C. Lagneau, E. Merdić, O. Mikov, I. Pajovic, D. Papachristos, C. A. Sousa, A. Stroo, L. Toma, M. I. Vasquez, E. Velo, C. Venturelli, M. Zgomba, Practical management plan for invasive mosquito species in Europe: I. Asian tiger mosquito (*Aedes albopictus*). Travel Med. Infect. Dis. 35, 101691 (2020), doi:10.1016/j.tmaid.2020.101691.

8. M. Bisia, G. Balatsos, M. Sakellariou Sofianou, S. Beleri, N. Tegos, E. Zavitsanou, V. Karras, D. Kollia, A. Michaelakis, E. Patsoula, Two-year entomological survey of mosquito fauna in the Attica region, Greece: Species composition. Insects 16, 406 (2025), doi: 10.3390/insects16040406.

9. UN Global Pulse, “Big data for development: Challenges & opportunities” (United Nations, New York, 2012).

10. Independent Expert Advisory Group on a Data Revolution for Sustainable Development, “A world that counts: Mobilising the data revolution for sustainable development” (United Nations, 2014; https://www.undatarevolution.org/report/).

11. J. R. B. Palmer, A. Oltra, F. Collantes, J. A. Delgado, J. Lucientes, S. Delacour, M. Bengoa, R. Eritja, F. Bartumeus, Citizen science provides a reliable and scalable tool to track diseasecarrying mosquitoes. Nat. Commun. 8, 916 (2017), doi:10.1038/s41467-017-00914-9.

12. F. Bartumeus, A. Oltra, J. R. B. Palmer, Citizen science: A gateway for innovation in diseasecarrying mosquito management? Trends Parasitol. 34, 727–729 (2018), doi:10.1016/j.pt.2018.04.010.

13. C. Aranda, R. Eritja, D. Roiz, First record and establishment of the mosquito *Aedes albopictus* in Spain. Med. Vet. Entomol. 20, 150–152 (2006), doi:10.1111/j.1365-2915.2006.00605.x.

14. Á. Padilla-Pozo, F. Bartumeus, T. Montalvo, I. Sanpera-Calbet, A. Valsecchi, J. R. B. Palmer, Assessing and correcting neighborhood socioeconomic spatial sampling biases in citizen science mosquito data collection. Sci. Rep. 14, 22462 (2024), doi:10.1038/s41598-024-73416-6.

15. Ž. Južnič-Zonta, I. Sanpera-Calbet, R. Eritja, J. R. B. Palmer, A. Escobar, J. Garriga, A. Oltra, A. Richter-Boix, F. Schaffner, A. della Torre, M. Á Miranda, M. Koopmans, L. Barzon, F. Bartumeus Ferre, Mosquito Alert Digital Entomology Network, Mosquito Alert Community, Mosquito Alert: Leveraging citizen science to create a GBIF mosquito occurrence dataset. GigaByte 2022, gigabyte54 (2022), doi:10.46471/gigabyte.54.

16. F. C. B. F. P. Njaime, R. C. Máspero, A. S. Leandro, R. Maciel-de-Freitas, Automated classification of mixed populations of *Aedes aegypti* and *Culex quinquefasciatus* mosquitoes under field conditions. Parasit. Vectors 17, 399 (2024), doi:10.1186/s13071-024-06417-z.

17. M. I. González-Pérez, B. Faulhaber, M. Williams, J. Brosa, C. Aranda, N. Pujol, M. Verdún, P. Villalonga, J. Encarnação, N. Busquets, S. Talavera, A novel optical sensor system for the automatic classification of mosquitoes by genus and sex with high levels of accuracy. Parasit. Vectors 15, 190 (2022), doi:10.1186/s13071-022-05324-5.

18. M. I. González, J. Encarnação, C. Aranda, H. Osório, T. Montalvo, S. Talavera, “The use of artificial intelligence and automatic remote monitoring for mosquito surveillance” in Ecology of Diseases Transmitted by Mosquitoes to Wildlife, R. Gutiérrez-López, J. G. Logan, J. Martínez-de la Puente, Eds. (Ecology and Control of Vector-borne Diseases, Wageningen Academic Publishers, 2022), pp. 211–223.

19. M. Á. Miranda, C. Barceló, D. Arnoldi, X. Augsten, K. Bakran-Lebl, G. Balatsos, M. Bengoa, P. Bindler, K. Boršová, M. Bourquia, D. Bravo-Barriga, V. Čabanová, B. Caputo, M. Christou, S. Delacour, R. Eritja, O. Fassi-Fihri, M. Ferraguti, E. Flacio, E. Frontera, H.-P. Fuehrer, A. L. García-Pérez, P. Georgiades, S. Gewehr, F. Goiri, M. A. González, M. Gschwind, R. Gutiérrez-López, C. Horváth, A. Ibáñez-Justicia, V. Jani, P. Kadriaj, K. Kalan, M. Kavran, A. Klobucar, K. Kurucz, J. Lucientes, R. Lühken, S. Magallanes, G. Marini, A. F. Martinou, A. Michelutti, A. D. Mihalca, T. Montalvo, F. Montarsi, S. Mourelatos, N. Muja-Bajraktari, P. Müller, G. Notarides, H. C. Osório, J. A. Oteo, K. Oter, I. Pajović, J. R. B. Palmer, S. Petrinic, C. Răileanu, C. Ries, E. Rogozi, I. Ruiz-Arrondo, I. Sanpera-Calbet, N. Sekulić, K. Sevim, K. Sherifi, C. Silaghi, M. Silva, N. Sokolovska, Z. Soltész, T. Sulesco, J. Šušnjar, S. Teekema, A. Valsecchi, M. I. Vasquez, E. Velo, A. Michaelakis, W. Wint, D. Petrić, F. Schaffner, A. della Torre, Consortium AIM-COST/AIM-Surv, AIMSurv: First pan-European harmonized surveillance of *Aedes* invasive mosquito species of relevance for human vector-borne diseases. GigaByte 2022, gigabyte57 (2022), doi:10.46471/gigabyte.57.

20. European Centre for Disease Prevention and Control, “Guidelines for the surveillance of invasive mosquitoes in Europe” (ECDC, Stockholm, 2012).

21. J. J. Brown, M. Pascual, M. C. Wimberly, L. R. Johnson, C. C. Murdock, Humidity – The overlooked variable in the thermal biology of mosquito-borne disease. Ecol. Lett. 26, 1029– 1049 (2023), doi:10.1111/ele.14228.

22. R. Bellone, A.-B. Failloux, The role of temperature in shaping mosquito-borne viruses transmission. Front. Microbiol. 11, 584846 (2020), doi:10.3389/fmicb.2020.584846.

23. E. A. Mordecai, J. M. Caldwell, M. K. Grossman, C. A. Lippi, L. R. Johnson, M. Neira, J. R. Rohr, S. J. Ryan, V. Savage, M. S. Shocket, R. Sippy, A. M. Stewart Ibarra, M. B. Thomas, O. Villena, Thermal biology of mosquito-borne disease. Ecol. Lett. 22, 1690–1708 (2019), doi:10.1111/ele.13335.

24. T. A. Groen, G. L’Ambert, R. Bellini, A. Chaskopoulou, D. Petric, M. Zgomba, L. Marrama, D. J. Bicout, Ecology of West Nile virus across four European countries: Empirical modelling of the *Culex pipiens* abundance dynamics as a function of weather. Parasit. Vectors 10, 524 (2017), doi:10.1186/s13071-017-2484-y.

25. M. Pardo-Araujo, R. Eritja, D. Alonso, F. Bartumeus, Present and future suitability of invasive and urban vectors through an environmentally driven mosquito reproduction number. Proc. R. Soc. B Biol. Sci. 291, 20241960 (2024), doi:10.1098/rspb.2024.1960.

26. L. Blanco-Sierra, J. Bellver-Arnau, S. Escartin, S. Mariani, F. Bartumeus, Human–environment interactions shape mosquito seasonal population dynamics. Insects 15, 527 (2024), doi:10.3390/insects15070527.

27. L. Blanco-Sierra, S. Mariani, S. Escartin, R. Eritja, J. R. B. Palmer, F. Bartumeus, Drivers of longevity of wild-caught *Aedes albopictus* populations. Parasit. Vectors 16, 328 (2023), doi:10.1186/s13071-023-05961-4.

28. K. Drakou, T. Nikolaou, M. Vasquez, D. Petric, A. Michaelakis, A. Kapranas, A. Papatheodoulou, M. Koliou, The effect of weather variables on mosquito activity: A snapshot of the main point of entry of Cyprus. Int. J. Environ. Res. Public Health 17, 1403 (2020), doi:10.3390/ijerph17041403.

29. D. Roiz, R. Rosà, D. Arnoldi, A. Rizzoli, Effects of temperature and rainfall on the activity and dynamics of host-seeking *Aedes albopictus* females in northern Italy. Vector Borne Zoonotic Dis. 10, 811–816 (2010), doi:10.1089/vbz.2009.0098.

30. M. I. González-Pérez, C. Cerecedo-Iglesias, A. Richter-Boix, L. Barahona, T. Montalvo, J. R. B. Palmer, F. Bartumeus, Unravelling the activity rhythms of urban vector mosquitoes with smarttrap technology. Sci. Rep. 16, 9075 (2026), doi:10.1038/s41598-026-38795-y.

31. H. Liu, L. Kong, S. Zhao, Z. Xie, L. Li, C. Han, J. Fu, J. Wu, S. Liu, J. Zhou, X. Xiao, C. Wang, J. Gu, X. Zhou, A. A. James, X.-G. Chen, Revealing the light-regulated circadian rhythm in the vector mosquitoes, Aedes albopictus and Culex quinquefasciatus. Commun. Biol. 9, 67 (2025), doi:10.1038/s42003-025-09335-7.

32. J. Bellver-Arnau, L. Blanco-Sierra, S. Escartin, S. Bernal, F. Bartumeus, Hydrological dynamics of a Mediterranean water drain network: Implications for *Aedes albopictus* surveillance and population growth control. J. Environ. Manage. 408, 129890 (2026), doi:10.1016/j.jenvman.2026.129890.

33. K. Bartlett-Healy, I. Unlu, P. Obenauer, T. Hughes, S. Healy, T. Crepeau, A. Farajollahi, B. Kesavaraju, D. Fonseca, G. Schoeler, R. Gaugler, D. Strickman, Larval mosquito habitat utilization and community dynamics of *Aedes albopictus* and *Aedes japonicus* (Diptera: Culicidae). J. Med. Entomol. 49, 813–824 (2012), doi:10.1603/me11031.

34. M. F. Sallam, C. Fizer, A. N. Pilant, P.-Y. Whung, Systematic review: Land cover, meteorological, and socioeconomic determinants of *Aedes* mosquito habitat for risk mapping. Int. J. Environ. Res. Public Health 14, 1230 (2017), doi:10.3390/ijerph14101230.

35. M. Manica, F. Filipponi, A. D’Alessandro, A. Screti, M. Neteler, R. Rosà, A. Solimini, A. della Torre, B. Caputo, Spatial and temporal hot spots of *Aedes albopictus* abundance inside and outside a south European metropolitan area. PLOS Negl. Trop. Dis. 10, e0004758 (2016), doi:10.1371/journal.pntd.0004758.

36. T. Montalvo, A. Higueros, A. Valsecchi, E. Realp, C. Vila, A. Ortiz, V. Peracho, J. Figuerola, Effectiveness of the modification of sewers to reduce the reproduction of *Culex pipiens* and *Aedes albopictus* in Barcelona, Spain. Pathogens 11, 423 (2022), doi:10.3390/pathogens11040423.

37. M. Ferraguti, J. Martínez-de la Puente, S. Brugueras, J.-P. Millet, C. Rius, A. Valsecchi, J. Figuerola, T. Montalvo, Spatial distribution and temporal dynamics of invasive and native mosquitoes in a large Mediterranean city. Sci. Total Environ. 896, 165322 (2023), doi:10.1016/j.scitotenv.2023.165322.

38. A. Riebler, S. H. Sørbye, D. Simpson, H. Rue, An intuitive Bayesian spatial model for disease mapping that accounts for scaling. Stat. Methods Med. Res. 25, 1145–1165 (2016), doi:10.1177/0962280216660421.

39. J. Besag, J. York, A. Mollié, Bayesian image restoration, with two applications in spatial statistics. Ann. Inst. Stat. Math. 43, 1–20 (1991), doi:10.1007/BF00116466.

40. D. Vezzani, Artificial container-breeding mosquitoes and cemeteries: A perfect match. Trop. Med. Int. Health 12, 299–313 (2007), doi:10.1111/j.1365-3156.2006.01781.x.

41. R. Pabst, C. A. Sousa, F. Essl, A. García-Rodríguez, D. Liu, B. Lenzner, A. Schertler, J. L. Zêzere, C. Capinha, Global invasion patterns and dynamics of disease vector mosquitoes. Nat. Commun. 16, 9127 (2025), doi:10.1038/s41467-025-64446-3.

42. J. M. Medlock, K. M. Hansford, F. Schaffner, V. Versteirt, G. Hendrickx, H. Zeller, W. Van Bortel, A review of the invasive mosquitoes in Europe: Ecology, public health risks, and control options. Vector Borne Zoonotic Dis. 12, 435–447 (2012), doi:10.1089/vbz.2011.0814.

43. D. Roiz, P. A. Pontifes, F. Jourdain, C. Diagne, B. Leroy, A.-C. Vaissière, M. J. Tolsá-García, J.-M. Salles, F. Simard, F. Courchamp, The rising global economic costs of invasive *Aedes* mosquitoes and *Aedes*-borne diseases. Sci. Total Environ. 933, 173054 (2024), doi:10.1016/j.scitotenv.2024.173054.

44. G. E. C. Charnley, T. Alcayna, A. Almuedo-Riera, C. Antoniou, A. Badolo, F. Bartumeus, L.-L. Boodram, R. Bueno-Marí, C. Codeço, F. Codeço Coelho, F. Costa, H. Cox, N. Haddad, N. A. Hamid, P. Kittayapong, G. Korukluoğlu, A. Michaelakis, R. Maciel-de-Freitas, T. Montalvo, J. Muñoz, S. S. Oliveras, J. R. B. Palmer, C. J. Barboza Pizard, G. S. Ribeiro, R. Lowe, Strengthening resilience to emerging vector-borne diseases in Europe: Lessons learnt from countries facing endemic transmission. Lancet Reg. Health Eur. 53, 101271 (2025), doi:10.1016/j.lanepe.2025.101271.

45. M. U. G. Kraemer, M. E. Sinka, K. A. Duda, A. Q. N. Mylne, F. M. Shearer, C. M. Barker, C. G. Moore, R. G. Carvalho, G. E. Coelho, W. Van Bortel, G. Hendrickx, F. Schaffner, I. R. F. Elyazar, H.-J. Teng, O. J. Brady, J. P. Messina, D. M. Pigott, T. W. Scott, D. L. Smith, G. R. W. Wint, N. Golding, S. I. Hay, The global distribution of the arbovirus vectors *Aedes aegypti* and *Ae. albopictus*. eLife 4, e08347 (2015), doi:10.7554/eLife.08347.

46. G. Seixas, P. Salgueiro, A. Bronzato-Badial, Y. Gonçalves, M. Reyes-Lugo, V. Gordicho, P. Ribolla, B. Viveiros, A. C. Silva, J. Pinto, C. A. Sousa, Origin and expansion of the mosquito *Aedes aegypti* in Madeira Island (Portugal). Sci. Rep. 9, 2241 (2019), doi: 10.1038/s41598-018-38373-x.

47. European Centre for Disease Prevention and Control, European Food Safety Authority, “*Aedes aegypti* – current known distribution: April 2026” (ECDC, Stockholm, 2026; https://www.ecdc.europa.eu/en/publications-data/aedes-aegypti-current-known-distribution-april-2026).

48. G. Balatsos, V. Karras, M. Neira, R. Lancelot, C. Antoniou, A. S. Stephanou, Y. Pigkeridis, K. Papazacharia, G. Papazacharia, M. Violaris, M. Sakellariou Sofianou, M. Bisia, J. Bouyer, A. Michaelakis, Evaluating BG-Sentinel trap setting as an effective surveillance tool for mosquito vectors in the Republic of Cyprus. Parasite 33, 31 (2026), doi: 10.1051/parasite/2026033.

49. European Centre for Disease Prevention and Control, “Seasonal surveillance of dengue in the EU/EEA” (ECDC, Stockholm, 2026; https://www.ecdc.europa.eu/en/dengue/surveillance-and-updates/seasonal-surveillance-dengue-eueea-weekly).

50. F. F. Norman, C. Henríquez-Camacho, M. Díaz-Menendez, S. Chamorro, D. Pou, I. Molina, J. Goikoetxea, A. Rodríguez-Guardado, E. Calabuig, C. Crespillo, I. Oliveira, J.-A. Pérez-Molina, R. López-Velez, Redivi Study Group, Imported arbovirus infections in Spain, 2009–2018. Emerg. Infect. Dis. 26, 658–666 (2020), doi:10.3201/eid2604.190443.

51. F. Kristiani, I. G. N. M. Jaya, R. Irawan, I. M. Priscilia, Bayesian modelling of dengue incidence with climatic drivers: Comparing fixed-effects, nonlinear and dynamic approaches. Geospat. Health 21, 1461 (2026), doi:10.4081/gh.2026.1461.

52. V. Gómez-Rubio, Bayesian Inference with INLA (Chapman and Hall/CRC, Boca Raton, FL, 2020).

53. M. I. González-Pérez, B. Faulhaber, M. Williams, J. Encarnação, P. Villalonga, C. Aranda, N. Busquets, Automated age grading of female *Culex pipiens* by an optical sensor system coupled to a mosquito trap. Parasit. Vectors 17, 510 (2024), doi:10.1186/s13071-024-06606-w.

54. J. Muñoz-Sabater, E. Dutra, A. Agustí-Panareda, C. Albergel, G. Arduini, G. Balsamo, S. Boussetta, M. Choulga, S. Harrigan, H. Hersbach, B. Martens, D. G. Miralles, M. Piles, N. J. Rodríguez-Fernández, E. Zsoter, C. Buontempo, J.-N. Thépaut, ERA5-Land: A state-of-the-art global reanalysis dataset for land applications. Earth Syst. Sci. Data 13, 4349–4383 (2021), doi:10.5194/essd-13-4349-2021.

55. D. Simpson, H. Rue, A. Riebler, T. G. Martins, S. H. Sørbye, Penalising model component complexity: A principled, practical approach to constructing priors. Stat. Sci. 32, 1–28 (2017), doi:10.1214/16-STS576.

56. M. Falk, J. Garriga, R. Eritja, I. Sanpera-Calbet, E. Pou, A. Richter-Boix, J. R. B. Palmer, F. Bartumeus, Augmenting community-driven vector surveillance with automated image classification: Lessons from the Artificial Intelligence Mosquito Alert (AIMA) system. Epidemics 53, 100863 (2025), doi:10.1016/j.epidem.2025.100863.

57. L. Henckel, U. Bradter, M. Jönsson, N. J. B. Isaac, T. Snäll, Assessing the usefulness of citizen science data for habitat suitability modelling: Opportunistic reporting versus sampling based on a systematic protocol. Divers. Distrib. 26, 1276–1290 (2020), doi:10.1111/ddi.13128.

58. C. Cerecedo-Iglesias, J. R. B. Palmer, F. Bartumeus, Citizen science deepens the ecological and climatic dimensions of mosquito surveillance. Ecography 2026, e08414 (2026), doi:10.1002/ecog.08414.

59. Instituto Nacional de Estadística, “Atlas de distribución de renta de los hogares (ADRH): Metodología” (INE, Madrid, 2022; https://www.ine.es/metodologia/metodologia_adrh.pdf).

60. J. Zwijnenburg, S. Bournot, D. Grahn, E. Guidetti, “Distribution of household income, consumption and saving in line with national accounts: Methodology and results from the 2020 collection round” (OECD Statistics Working Papers, OECD Publishing, Paris, 2021; 10.1787/615c9eec-en).

61. Mosquito Alert, “Sampling effort data (v2)” (version v2026.12.03, Zenodo, 2026; 10.5281/zenodo.24769323).

62. B. Efron, Logistic regression, survival analysis, and the Kaplan-Meier curve. J. Am. Stat. Assoc. 83, 414–425 (1988), doi:10.1080/01621459.1988.10478612.

63. P. D. Allison, Discrete-time methods for the analysis of event histories. Sociol. Methodol. 13, 61–98 (1982), doi:10.2307/270718.

64. E. Montero, J. Van Wolvelaer, A. Garzón, “The European Urban Atlas” in Land Use and Land Cover Mapping in Europe: Practices & Trends, I. Manakos, M. Braun, Eds. (Remote Sensing and Digital Image Processing, Springer, Dordrecht, 2014), pp. 115–124.

65. Ajuntament de Barcelona, Barcelona Regional, “Vegetable cover of the city of Barcelona, based on the NVDI [sic] index, seen from the sky” (Open Data BCN, 2019; https://opendata-ajuntament.barcelona.cat/data/en/dataset/cobertura-vegetal-ndvi/resource/0003c7ee-9b66-43f6-b9cc-ff9314c208e4).

66. F. Marini, B. Caputo, M. Pombi, M. Travaglio, F. Montarsi, A. Drago, R. Rosà, M. Manica, A. della Torre, Estimating spatio-temporal dynamics of *Aedes albopictus* dispersal to guide control interventions in case of exotic arboviruses in temperate regions. Sci. Rep. 9, 10281 (2019), doi:10.1038/s41598-019-46466-4.

67. R. Eritja, J. R. B. Palmer, D. Roiz, I. Sanpera-Calbet, F. Bartumeus, Direct evidence of adult *Aedes albopictus* dispersal by car. Sci. Rep. 7, 14399 (2017), doi:10.1038/s41598-017-12652-5.

68. L. Knorr-Held, Bayesian modelling of inseparable space-time variation in disease risk. Stat. Med. 19, 2555–2567 (2000), doi:10.1002/1097-0258(20000915/30)19:17/18<2555::AIDSIM587>3.0.CO;2-#.

69. P. C. Stiles, G. Balatsos, P. Liyanage, J. N. Baron, M. Sakellariou Sofianou, M. Bisia, V. Karras, T. Bärnighausen, E. Patsoula, J. Rocklöv, A. Michaelakis, A. Bunker, Three-year assessment of integrated vector management in Attica, Greece: Results from surveillance and control activities. Commun. Biol. 8, 1533 (2025), doi:10.1038/s42003-025-08825-y.

70. H. Rue, S. Martino, N. Chopin, Approximate Bayesian inference for latent Gaussian models by using integrated nested Laplace approximations. J. R. Stat. Soc. Ser. B Stat. Methodol. 71, 319–392 (2009), doi:10.1111/j.1467-9868.2008.00700.x.

71. P.-C. Bürkner, brms: An R package for Bayesian multilevel models using Stan. J. Stat. Softw. 80, 1–28 (2017), doi:10.18637/jss.v080.i01.

72. P.-C. Bürkner, Advanced Bayesian multilevel modeling with the R package brms. R J. 10, 395–411 (2018), doi:10.32614/RJ-2018-017.

73. J. Gabry, R. Češnovar, A. Johnson, S. Bronder, “cmdstanr: R interface to CmdStan” (R package version 0.8.1, 2024; https://mc-stan.org/cmdstanr/).

74. R Core Team, R: A Language and Environment for Statistical Computing (R Foundation for Statistical Computing, Vienna, 2025; https://www.R-project.org/).

75. A. Vehtari, J. Gabry, M. Magnusson, Y. Yao, P.-C. Bürkner, T. Paananen, A. Gelman, “loo: Efficient leave-one-out cross-validation and WAIC for Bayesian models” (R package version 2.8.0, 2024; https://mc-stan.org/loo/).

76. A. Vehtari, A. Gelman, J. Gabry, Practical Bayesian model evaluation using leave-one-out cross-validation and WAIC. Stat. Comput. 27, 1413–1432 (2017), doi:10.1007/s11222-016-9696-4.

77. S. J. Johnson, T. N. Stockdale, L. Ferranti, M. A. Balmaseda, F. Molteni, L. Magnusson, S. Tietsche, D. Decremer, A. Weisheimer, G. Balsamo, S. P. E. Keeley, K. Mogensen, H. Zuo, B. M. Monge-Sanz, SEAS5: The new ECMWF seasonal forecast system. Geosci. Model Dev. 12, 1087–1117 (2019), doi:10.5194/gmd-12-1087-2019.

78. Instituto Nacional de Estadística, “Cartografía digitalizada de secciones censales” (INE, Madrid, 2022; https://www.ine.es/dyngs/INEbase/es/operacion.htm?c=Estadistica_C&cid=1254736177088&menu=resultados&idp=1254735976608).

79. S. H. Sørbye, H. Rue, Scaling intrinsic Gaussian Markov random field priors in spatial modelling. Spat. Stat. 8, 39–51 (2014), doi:10.1016/j.spasta.2013.06.004.

80. European Commission, “Mapping guide v4.7 for a European Urban Atlas” (European Commission, 2016; https://land.copernicus.eu/user-corner/technical-library/urban-atlas-mapping-guide).

